# Albuplatin, a novel albumin-targeted prodrug of carboplatin, with exceptional anticancer activity against drug-resistant cancer

**DOI:** 10.64898/2026.12.23.775287

**Authors:** Hemma Schueffl, Aleyna Ramberger, Iris K. Minichmayr, Alessia Stefanelli, Barbora Adamova, Mathias Gradl, Philipp Fronik, Martijn Dijkstra, Martin Schaier, Josef Mayr, Alexander Kastner, Regina Weinmuellner, Gunda Koellensperger, Bernhard K. Keppler, Nadine Sommerfeld, Walter Berger, Christian R. Kowol, Petra Heffeter

**Affiliations:** Medical University of Vienna, Center of Cancer Research, Borschkegasse 8a, 1090 Vienna, Austria; Medical University of Vienna, Comprehensive Cancer Center, Spitalgasse 23, 1090 Vienna, Austria; Institute of Inorganic Chemistry, Faculty of Chemistry, University of Vienna, Waehringer Str. 42, 1090 Vienna, Austria; Department of Clinical Pharmacology, Medical University of Vienna, Waehringer Gürtel 18– 20, 1090 Vienna, Austria; Institute of Analytical Chemistry, Faculty of Chemistry, University of Vienna, Waehringer Str. 42, 1090 Vienna, Austria; P4 Therapeutics GmbH, Waehringer Str. 42, 1090 Vienna, Austria; Research Cluster “Translational Cancer Therapy Research”, 1090 Vienna, Austria

**Keywords:** platinum(IV), prodrug, albumin, anticancer, drug resistance

## Abstract

Platinum drugs remain indispensable in cancer therapy, but their clinical benefit is limited by systemic toxicity and acquired resistance. Albumin-binding platinum(IV) complexes offer a prodrug strategy that combines albumin-mediated tumor delivery with tumor-specific reductive activation. In this study we designed a library of maleimide-functionalized platinum(IV) complexes varying in platinum core the linker length and linkage chemistry of the axial ligands and systematically evaluated them for albumin binding, reductive stability, and *in vivo* antitumor activity. Structure–activity analyses identified slow-to-intermediate reduction kinetics with an axial carbamate linkage and an axial acetate ligand as key determinants of high antitumor efficacy. The lead candidate, Albuplatin, is a carboplatin-releasing platinum(IV) complex bearing a C2 carbamate-linked maleimide and an acetate as second axial ligand. Albuplatin exhibits high reductive stability and rapid albumin binding and has pronounced anticancer activity, inducing complete remissions, in murine CT26 allografts in comparison to carboplatin. Pharmacokinetic analyses elucidated that treatment with Albuplatin resulted in distinctly higher serum platinum levels than with carboplatin as well as rapid and improved tumor accumulation, and predominantly tumor-localized DNA damage. Moreover, Albuplatin achieves sustained growth control in human colorectal cancer and non-small-cell lung cancer xenografts and outperforms carboplatin in carboplatin-resistant HEp-2/7T and cisplatin-resistant A2780/cis models. Summarizing, these findings support further development of Albuplatin as a promising lead drug candidate against platinum-resistant tumors.

## 1. Introduction

Despite advances in systemic cancer therapy, including immunotherapy, targeted treatments, and cell-based therapies like CAR-T cells, cancer remains a leading cause of mortality, accounting for nearly 10 million deaths worldwide in 2024.^1^ Noteworthy, platinum-based drugs remain key components in combinatorial therapy, offering opportunities to enhance therapeutic efficacy when combined with immunotherapeutic and targeted agents.^2, 3^ Prominent examples are FDA-approved regimens combining platinum drugs with immune checkpoint inhibitors, such as pembrolizumab or atezolizumab in breast, lung, and endometrial cancers,^4, 5, 6, 7^ or the combination of platinum-based chemotherapy with targeted therapies, such as the EGFR inhibitor Osimertinib,^8^ improving overall survival in patients with advanced EGFR-mutated non-small cell lung cancer. These examples illustrate the high antitumor potential of combining established (platinum-based) chemotherapeutic regimens with novel therapeutic approaches as key components of modern systemic cancer therapy.

However, platinum-based therapeutics have important limitations, including intrinsic or acquired drug resistance and severe adverse effects resulting from limited tumor selectivity.^9, 10^ To address these challenges, current research focuses on the development of targeted drug delivery systems.^11^ A broad variety of such platforms has been developed, including nanocarrier systems and antibody–drug conjugates (ADCs).^12, 13^ Protein-based nanocarriers, particularly those based on serum albumin, are of particular interest for tumor-targeted drug delivery.^14^

Albumin is the most abundant protein in human plasma with a molecular weight of ∼66 kDa and a long circulation half-life of 19 days in humans.^15^ It has multiple physiological functions, including the maintenance of the colloidal osmotic pressure and the transport of a variety of nutrients such as fatty acids, vitamins and metal ions.^16^ Owing to its favorable biochemical properties and the enhanced permeability and retention (EPR) effect,^17^ which arises from abnormal and highly permeable vasculature as well as impaired lymphatic drainage of the malignant tissue, albumin preferentially accumulates in the tumor.^18^ Moreover, rapidly proliferating malignant cells exploit albumin and its cargo as nutrient sources. Consequently, tumor tissue is often characterized by increased albumin uptake, retention, and consumption.^19, 20, 21^ This preferential accumulation of albumin in tumors has stimulated the preclinical and clinical development of a range of albumin-based drug delivery systems, including drug-loaded nanoparticles and albumin-binding prodrugs.^22, 23^ A famous example is Abraxane© (nab paclitaxel; ABI-007), an albumin-based paclitaxel nanoparticle that has been approved by the US Food and Drug Administration (FDA) for the treatment of advanced lung,^24^ breast^25^ and pancreatic cancer.^26, 27^ Another example is aldoxorubicin, a low-molecular weight prodrug of doxorubicin that binds covalently and selectively to the cysteine 34 residue of circulating albumin via a maleimide moiety. Its acid-sensitive linker is designed to release doxorubicin preferentially under the acidic conditions in the tumor microenvironment.^28^ Aldoxorubicin has been evaluated clinically, including in a phase III trial in patients with soft tissue sarcoma.^29^

To extend this promising targeting concept to platinum-based drugs, we recently reported on the first albumin-binding oxaliplatin(IV) prodrugs, which demonstrated promising anticancer activity *in vivo.*^30, 31, 32^ The proposed mode of action of this prodrug concept is illustrated in Figure 1. Briefly, the maleimide-containing platinum(IV) prodrug binds to the free cysteine 34 of endogenous albumin, which results in a prolonged plasma half-life, enhanced accumulation of the albumin-bound drug in the tumor tissue. There the enhanced needs for nutrients results in uptake into the cancer cells via endocytosis. The altered albumin biology of the cancer cells leads to lysosomal prodrug activation by reduction and in turn release of active platinum(II) species, which induces apoptotic cancer cell death. In the presented study, a large compound library was synthesized and systematically evaluated using chemical and biological screening approaches to identify the most suitable drug candidate for clinical development. This process led to the identification of the carboplatin-releasing lead compound Albuplatin. Albuplatin was subsequently characterized in detail for its pharmacological properties in comparison to carboplatin and its anticancer activity was further assessed in several *in vivo* xenograft models. These data revealed that Albuplatin conjugates to albumin in a very rapid and highly specific manner in the blood of the treated animals. This leads to a distinctly altered pharmacological profile of the prodrug compared with conventional small molecules. Subsequently, our data suggest that the increased and prolonged platinum levels in the malignant tissue result in superior anticancer activity of Albuplatin against multiple human tumor types *in vivo* and demonstrated potential to overcome resistance to platinum-based therapy.

**Figure 1.**
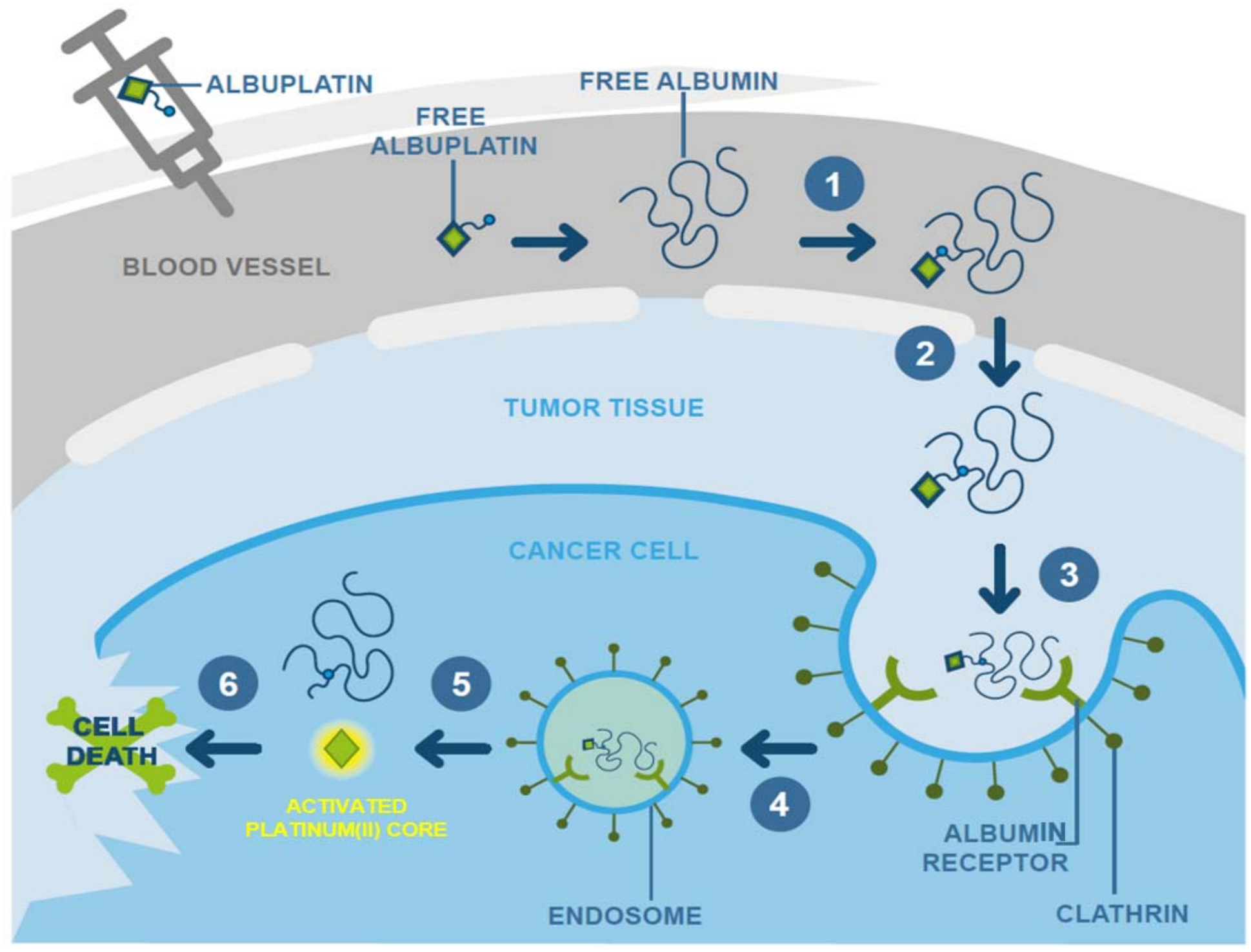
Prodrug concept of albumin-binding platinum(IV) complexes (Albuplatin as example). (1) The maleimide-containing platinum(IV) prodrug (Albuplatin) binds to the free cysteine 34 of endogenous albumin, (2) accumulation in the tumor tissue, (3) enhanced albumin uptake by cancer cells, (4) endocytosis and lysosomal prodrug activation by reduction, (5) release of active platinum(II), (6) apoptotic cancer cell death.

## 2. Results and discussion

### 2.1. Synthesis

To enable a detailed structure-activity relationship study, a broad panel of maleimide-bearing platinum(IV) complexes was synthesized. As platinum core structures, cisplatin, carboplatin, oxaliplatin, its mono-methylated (1*R*, 2*R*, 4*R*)-4-methyl-1,2-cyclohexanediamine derivative^33^ (MeOx) and the mixed oxaliplatin/carboplatin core termed COxplatin^34^ (COx) were used (Scheme 1A; for synthetic details, see experimental section). All platinum(II) complexes were oxidized asymmetrically to the corresponding platinum(IV)-OH-OAc or platinum(IV)-OH-OMe precursors using H_2_O_2_ in acetic acid or methanol, respectively.^35^ Maleimide-containing carboxylic acid ligands were converted to the isocyanates^31, 36^ and attached to the platinum(IV)-OH-OAc complexes generating a “carbamate” type linkage (Scheme 1B/C). A variety of aliphatic linker lengths between the maleimide moiety and the platinum core were employed, including ‘’-(CH_2_)_2_-’’, ‘’-(CH_2_)_5_-’’ and ‘’-(CH_2_)_7_-’’ (Scheme 1B/C). Only in one case, direct coupling *via* the asymmetric anhydride derived from isobutyl chloroformate^37^ was performed generating an “ester” type linkage (**Ox-OAc-C_3_-MalEs**). One derivative was synthesized using an exo-cyclic double bond for thiol-binding (**Ox-OAc-C_2_-C=CH_2_**).

**Scheme 1.**
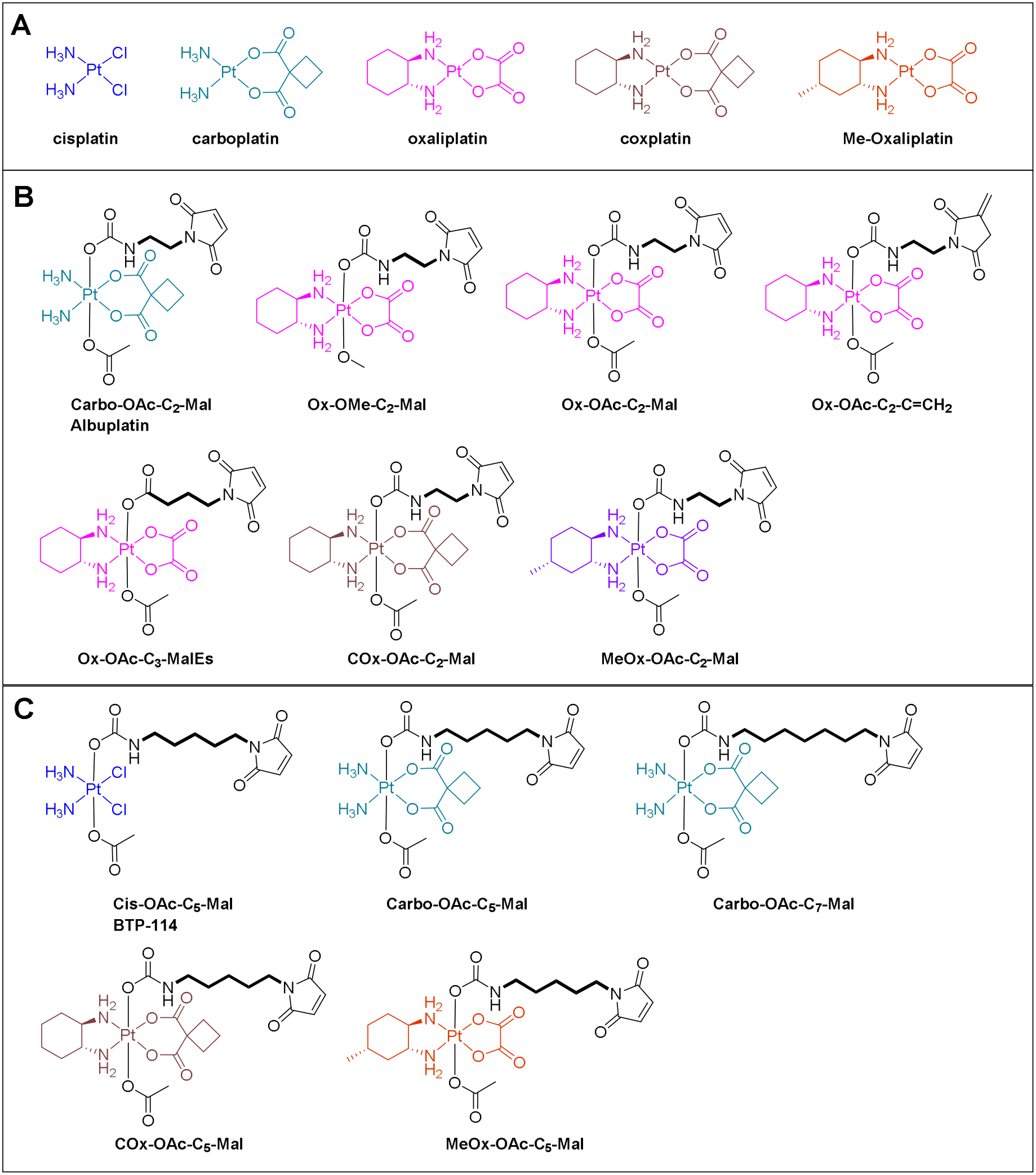
(A) Structures of the platinum(II) complexes; cisplatin, carboplatin, oxaliplatin, coxplatin (COx) and MeOxaliplatin (MeOx). (B) Structures of all synthesized platinum(IV) complexes containing C_2_ and C_3_ linkers; (C) Structures of all synthesized platinum(IV) complexes containing C_5_ and C_7_ linkers.

### 2.2. Reduction kinetics

Activation by reduction is considered as the central step in platinum(IV) prodrug activation with release of the active platinum(II) species. Typically, the reduction kinetics of platinum(IV) complexes are investigated by co-incubation with excess L-ascorbic acid as reducing agent in buffered solution at physiological pH. However, it has been shown that in cell extracts, the high-molecular weight fraction is far more important in reducing platinum(IV) complexes compared to the low-molecular weight fraction (also containing L-ascorbic acid).^38^ Thus, we decided to study the reduction kinetics of the platinum(IV)-maleimide complexes in a more realistic model by co-incubation with cytochrome C in the presence of reduced NADH, a system which was already used to investigate the reduction of satraplatin and other platinum(IV) complexes.^39, 40^ Furthermore, all investigated complexes contain a maleimide moiety, which is prone to hydrolysis under physiological conditions. To suppress this reaction, the experiments were performed in phosphate buffer at pH 6.0 and 20 °C. The amount of remaining intact platinum(IV) complex at given time points was measured over 6 h *via* ultra-high performance liquid chromatography (UHPLC) and the results are depicted in Figure 2A. The results showed that among the compounds tested in this panel, only the cisplatin complex **Cis-OAc-C5-Mal** underwent rapid reduction, with approximately 40% of the intact complex remaining after 6 h of incubation. The panel of oxaliplatin(IV) complexes **Ox-OMe-C_2_-Mal**, **Ox-OAc-C_2_-Mal**, and **Ox-OAc-C_3_-MalEs** was distinctly more stable in the presence of cytochrome C, with ∼80% intact complex left after 6 h. The carboplatin(IV) and COx(IV) complexes showed highest reductive stability with 90–95% intact complex after the same incubation time. Of note, there was no distinct difference in reduction kinetics between the carboplatin analogues with various maleimide linker lengths: **Carbo-OAc-C_2_-Mal**, **Carbo-OAc-C_5_-Mal,** and **Carbo-OAc-C_7_-Mal**. The similar reduction behavior of the carboplatin and COxplatin derivatives indicates that the exchange of the two ammine ligands by (1*R*, 2*R*)-DACH does not have a distinct impact on this parameter. The general order of the rate of reduction with cisplatin(IV) > oxaliplatin(IV) > carboplatin(IV) is in accordance with literature when using an excess of L-ascorbic acid at pH 7.4.^31, 41, 42^ The much faster reduction of the cisplatin(IV) complexes originates from the equatorial chlorido ligands, which strongly accelerate electron transfer to the platinum core.^38^

**Figure 2.**
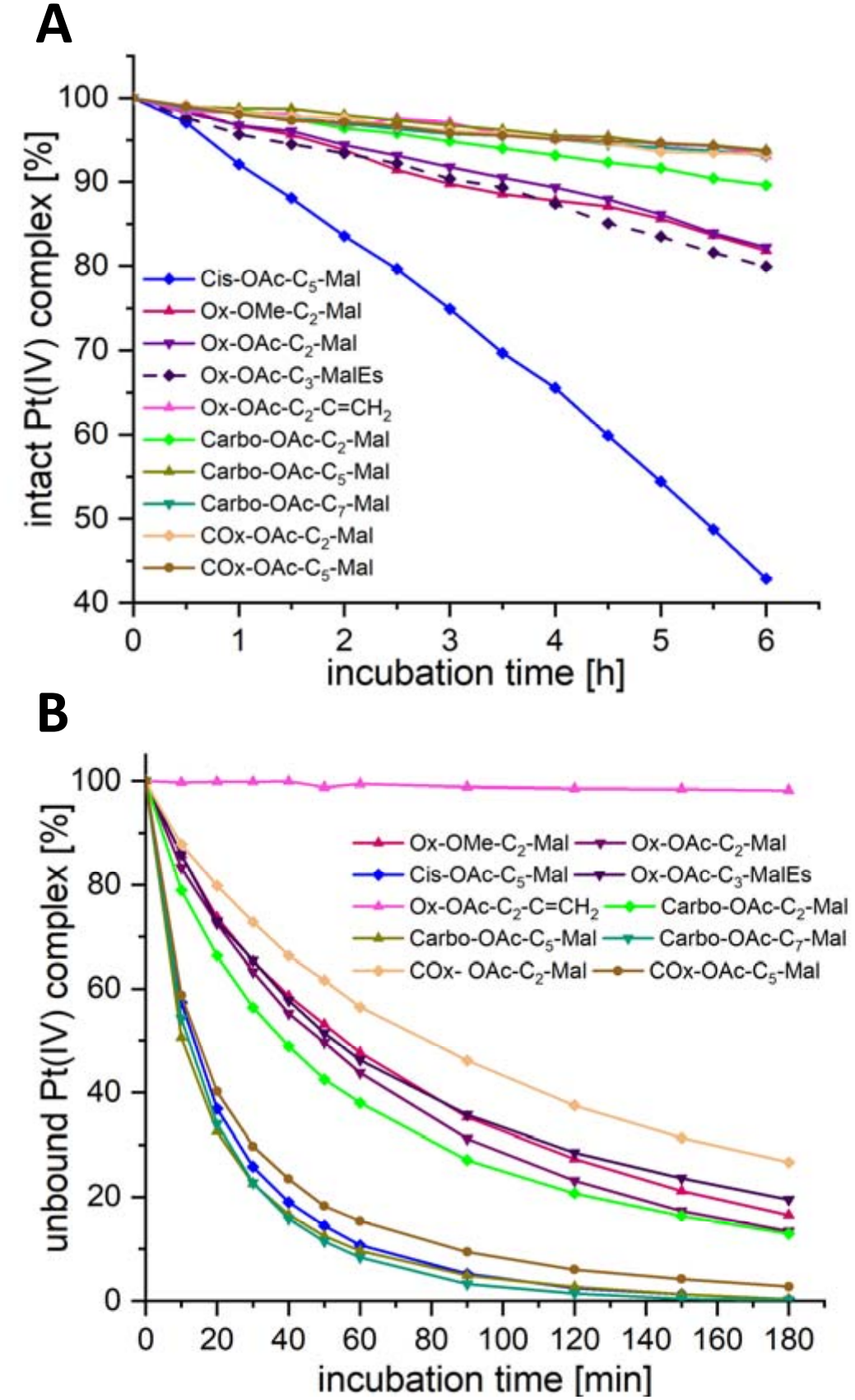
Reduction and albumin-binding studies *in vitro*. A) Reduction kinetics of the different maleimide platinum(IV) complexes (700 µM) with 0.1 eq. cytochrome C in the presence of reduced NADH in phosphate buffer (pH = 6.0) at 20°C, measured with UHPLC. The amount of remaining intact complex is plotted over time. B) Albumin-binding kinetics of the different maleimide platinum(IV) complexes (50 µM) using a 6-fold excess albumin in phosphate buffer (pH = 6.0) at 20°C, measured with UHPLC. The amount of remaining unbound complex is plotted over time.

### 2.3. Albumin-binding studies (spiking experiments)

To study the albumin binding, we incubated the platinum(IV)-maleimide complexes (50 µM) with a 6-fold excess of albumin at 20 °C for 3 h. The buffer was set to pH 6.0 to suppress maleimide hydrolysis. The amount of remaining intact platinum(IV) complex at given time points was measured *via* UHPLC (Figure 2B). Interestingly, the length of the carbon chain linkage between the maleimide moiety and platinum(IV) complex had a strong influence on the rate of albumin binding. Platinum(IV)-maleimide complexes containing short C_2_ and C_3_ carbon chain lengths (**Ox-OMe-C_2_-Mal**, **Ox-OAc-C_2_-Mal**, **Ox-OAc-C_3_-MalEs**, **Carbo-OAc-C_2_-Mal** and **COx-OAc-C_2_-Mal**) formed albumin adducts relatively slowly (t_1/2_ values ∼50–60 min). Complexes with longer C_5_ or C_7_ carbon chain lengths (**Cis-OAc-C_5_-Mal**, **Carbo-OAc-C_5_-Mal**, **Carbo-OAc-C_7_-Mal** and **COx-OAc-C_5_-Mal**) bound to albumin significantly faster (t_1/2_ values ∼10-15 min). A possible explanation could be that cysteine-34 is located in a well-defined hydrophobic pocket on the surface of albumin^43^, and that platinum(IV) complexes with longer carbon chain linkers conjugate more efficiently to the free thiol residue due to a lesser degree of steric interaction. Notably, **Ox-OAc-C_2_-C=CH_2_** did not bind to albumin even over extended incubation times. This is in line with previous findings showing that incubation of **Ox-OAc-C_2_-C=CH_2_** in human serum at 37°C for 7 h resulted in only partial albumin binding (∼30%), whereas **Ox-OAc-C_2_-Mal** exhibited already >70% binding immediately after incubation.^44^

### 2.4. *In vivo* anticancer activity screening

The compounds were screened for their anticancer activity *in vivo* against the murine colon cancer allograft model CT26, which has an intermediate sensitivity to oxaliplatin (Suppl. Fig. S1A)^30, 31^ and strong resistance to carboplatin therapy (Figure 3 and Suppl. Fig. S1B). All oxaliplatin derivatives were administered at a concentration equimolar to 9 mg/kg oxaliplatin, the cisplatin derivative equimolar to 3 mg/kg cisplatin and the carboplatin derivatives equimolar to 12 mg/kg carboplatin (Suppl. Table S1). In accordance with previous work in our group,^31^ **Ox-OAc-C_2_-Mal** exerted profound anticancer activity superior to oxaliplatin (given at MTD) (Figure 3A, Suppl. Fig. S1A and C) and the exchange of the axial acetato group to a methoxido ligand (**Ox-OAc-C_2_-Mal** vs. **Ox-OMe-C_2_-Mal**) slightly reduced the activity. Interestingly, the complex featuring an ester-bound maleimide linker (**Ox-OAc-C_3_-MalEs**) was widely inactive, highlighting the importance of a carbamate-bound maleimide linker for biological activity (Suppl. Fig. S1D). This is surprising, as both the reduction kinetics and the albumin-binding rate was similar to the “carbamate” complex **Ox-OAc-C_2_-Mal**. **Ox-OAc-C_2_-C=CH_2,_** bearing the exo-cyclic double bond, revealed low *in vivo* activity (Suppl. Fig. S1E) consistent with the slow rate of albumin adduct formation (compare Figure 2B). Furthermore, **MeOx-OAc-C_2_-Mal, Cis-OAc-C_5_-Mal, COx-OAc-C_2_-Mal**, and **COx-OAc-C_5_-Mal** were widely inactive against the CT26 tumors (Suppl. Fig. S1D and F). Interestingly, the activity of the MeOx-releasing prodrug could be slightly enhanced by increasing the linker length to a C_5_-chain (Suppl. Fig. S1G). The generally low activity of the COx derivatives is surprising, as the corresponding platinum(II) core has been reported to exhibit distinct *in vitro* anticancer activity.^45, 46^ In case of the carboplatin-releasing complexes, the C_5_- and C_7_-chain derivatives (**Carbo-OAc-C_5_-Mal**; **Carbo-OAc-C_7_-Mal**) exerted some activity against CT26 tumors (Suppl. Fig. S1H and I). However, **Carbo-OAc-C_2_-Mal** (**Albuplatin**) had distinctly improved anticancer activity in comparison to carboplatin and all other prodrugs, which was not only visible by retained tumor growth but complete remission in several animals (Figure 3, Suppl. Fig. S1G and I). This resulted in distinctly prolonged overall survival (40% of animals remained tumor-free until the end of the experiment on day 80 (Figure 3C).

**Figure 3.**
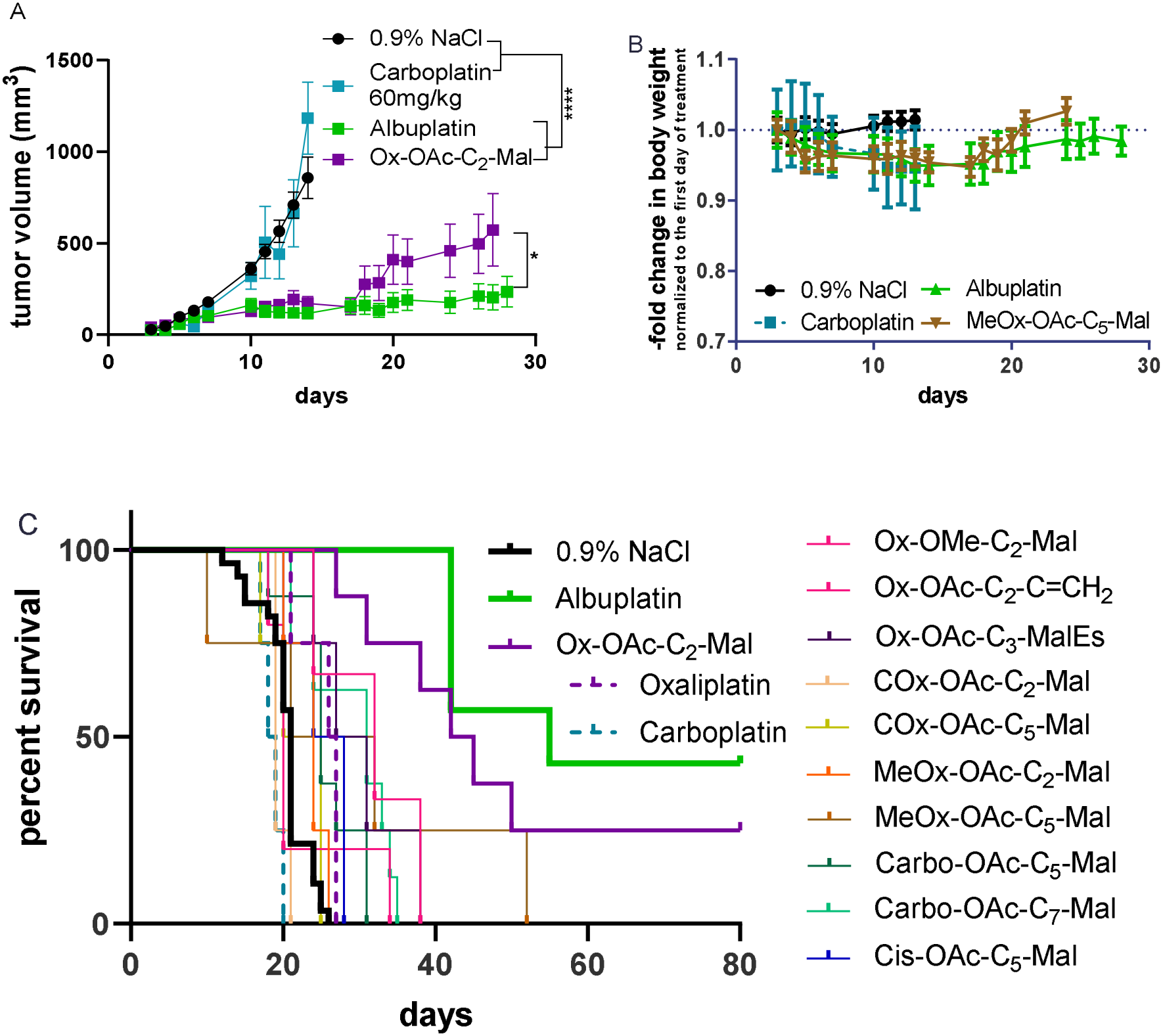
*In vivo* anticancer activity of the indicated albumin-binding platinum(IV) complexes against CT-26 allografts. CT-26 cells were injected subcutaneously into the right flank of male BALB/c mice. Beginning with day 4, when the tumors were palpable, the mice were treated twice a week (Monday and Thursday) for two weeks i.v. with concentrations indicated in Suppl. Table S1. A) Tumor volumes were calculated as described in the experimental part. Data are means ± SEM of pooled data collected during several individual experiments (shown in Suppl. Fig. S1). Statistical significance of tumor volume trajectories was calculated using a 2-way ANOVA, restricted to the period during which all animals were alive. (**** p< 0.0001and * p< 0.05). B) Body weight; Data are means ± SEM. C) The overall survival is depicted via a Kaplan–Meier curve. Data are the pooled results from the total compound library screen.

Overall, these data indicate that rapid albumin binding *in vitro* (compare Figure 2) is not a prerequisite for high antitumor activity: the slower-binding C_2_ derivatives, including **Albuplatin**, were typically more effective in CT26 than the faster-binding C_5_/C_7_ analogues. Furthermore, the cisplatin derivative (**Cis-OAc-C_5_-Mal**), which exhibited a rapid reduction rate was markedly less active than both its carboplatin (**Carbo-OAc-C_2_-Mal/Albuplatin**) and oxaliplatin (**Ox-OAc-C_2_-Mal**) counterparts, which displayed very slow and intermediate reduction rates, respectively. This observation is in line with previous studies in our group. ^31, 36, 41^ In addition, the linkage of the maleimide moiety to the platinum core *via* a “carbamate” was highly favorable compared to an “ester”-type conjugation, while an acetate group was preferred over a methoxido ligand at the second axial position. Based on these encouraging results, **Albuplatin** was selected as lead compound for further preclinical analysis.

### 2.5. Serum protein binding of Albuplatin *(in vitro* studies)

Following the investigation of albumin binding using pure human serum albumin (compare Figure 2B), the behavior of Albuplatin in human serum was examined. The incubation experiments were performed at 37°C for 5 h using size-exclusion chromatography coupled with inductively coupled plasma mass spectrometry (SEC-ICP-MS). Albumin elutes at ∼3.9 min and the data revealed a fast albumin binding (>99% after 1 h) and high stability over time (Figure 4).

**Figure 4.**
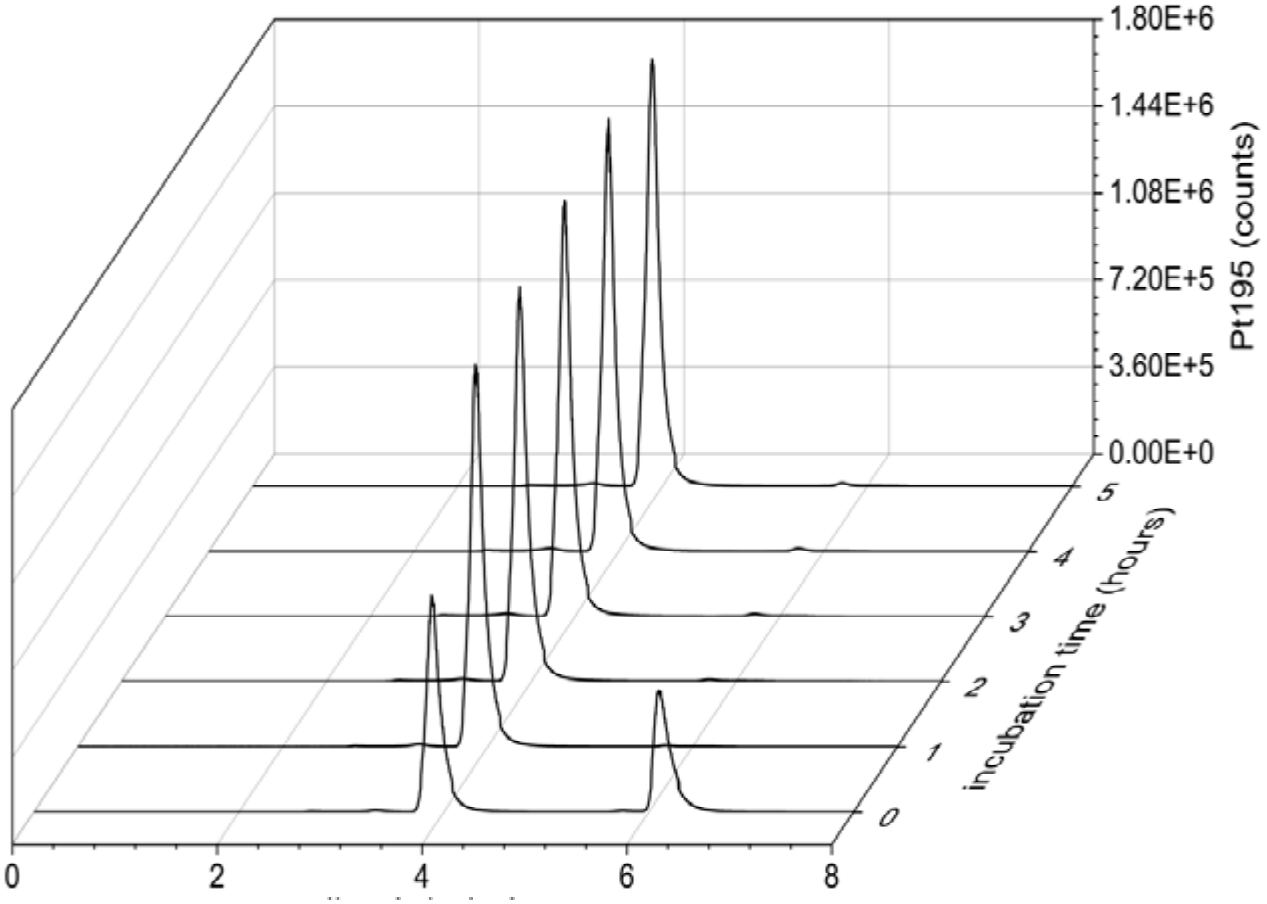
Platinum trace of SEC-ICP-MS measurements of 100 µM **Albuplatin** spiked into in human serum and incubated at 37°C.

To test the selectivity of the drug binding to albumin, interactions with other abundant plasma proteins were investigated using SEC-ICP-MS. Therefore, 100 µM **Albuplatin** was incubated with 200 µM α_1_-antitrypsin, apo-transferrin, α_1_-acid glycoprotein, IgG, fibrinogen, haptoglobin and albumin at 37°C for 2 h. To increase the resolution with respect to the different Pt-protein adducts, in these experiments, a longer SEC column was used where **Albuplatin** elutes at a retention time of 13.9 min, while the derivative containing the hydrolyzed maleimide was detected at 13.15 min (Figure 5). **Albuplatin** revealed only low binding (1–10%) to acid glycoprotein, transferrin, IgG and fibrinogen and moderate binding (∼20%) to α_1_-antitrypsin and haptoglobin (Figure 5). In contrast, binding to albumin was >99% under these conditions (37°C for 2 h). However, when analyzing **Albuplatin** in human plasma in the same setting (Suppl. Fig. S2), only <1% of the platinum could be detected in the >150 kD fraction, in which e.g. haptoglobin, IgG and fibrinogen are present. This indicates that, in the presence of the high albumin concentrations in serum, binding to these proteins is negligible. Considering the relatively low abundance of α1-antitrypsin (1–3% of plasma proteins) compared with albumin in whole serum (approximately 55–70%)^47^, its contribution to overall binding is expected to be minimal as well. Taken together, these data clearly indicate that **Albuplatin** binds to albumin with very high selectivity, whereas conjugation to other serum proteins is only marginally present.

**Figure 5.**
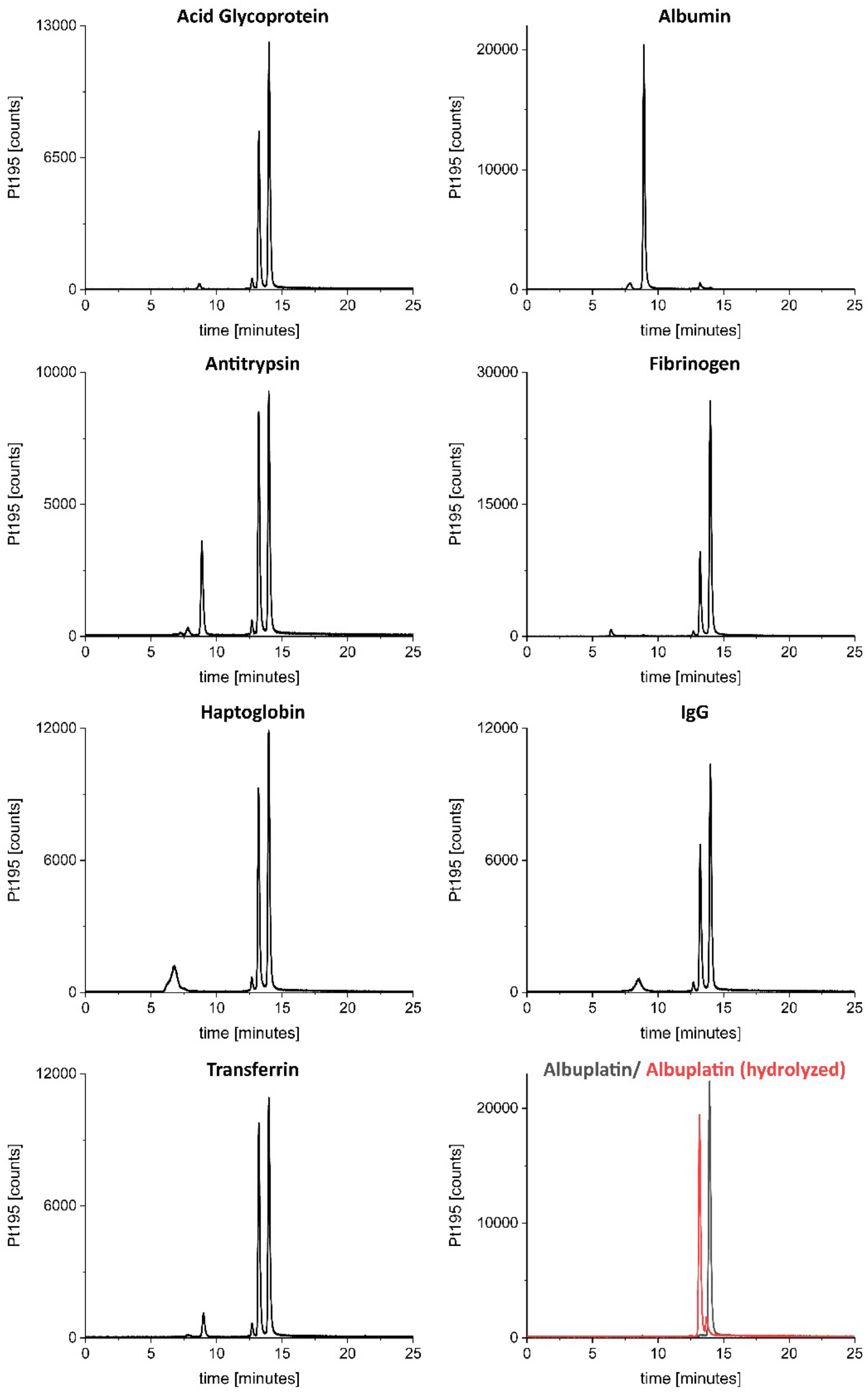
Platinum traces of 100 µM **Albuplatin** spiked into 200 µM pure plasma protein solution (IgG, transferrin, fibrinogen, acid glycoprotein, antitrypsin, haptoglobin, and albumin) after 2 h incubation at 37 °C in 100 mM phosphate buffer pH 7.4. As reference pure **Albuplatin** and its derivative with hydrolyzed maleimide was measured (lower right panel).

### 2.6. Pharmacokinetic characteristics of carboplatin and Albuplatin

In order to compare the exposure of **Albuplatin** to carboplatin, total platinum levels were assessed by ICP-MS in BALB/c nude mice following single-dose i.v. administration at MTD of 80 mg/kg (= 42.0 mg Pt/kg) for carboplatin and 100 mg/kg (= 30.9 mg Pt/kg) for **Albuplatin**, respectively. After carboplatin administration, the total platinum concentration-time profile showed an initial rapid decline followed by a slower elimination phase (Figure 6). This likely reflects the initial distribution and elimination of unchanged carboplatin, followed by the slower elimination of persistent platinum-containing species, including protein-bound platinum. Total platinum concentrations in nude mice were considerably higher 336 h after a single i.v. dose of **Albuplatin** compared to carboplatin (Figure 6 and Suppl. Table S2). Consequently, although the administered platinum dose was 26% lower for **Albuplatin** than for carboplatin, total platinum exposure (AUC_inf_) was ∼45-times higher, indicating markedly greater systemic retention of **Albuplatin**-derived platinum. These findings suggest that a substantial proportion of platinum remained in a slowly cleared form with a lower apparent extent of distribution than carboplatin-derived platinum (apparent CL: 0.451 versus 16.5 mL/min/kg; Vss: 1.7 versus 11.3 L/kg), consistent with the proposed *in vivo* formation of a drug-albumin adduct with prolonged residence in the systemic circulation. Interestingly, despite the marked differences in total platinum levels, terminal half-lives of total platinum were comparable following **Albuplatin** and carboplatin administration (46 h and 51 h, Table S2) at the investigated dose levels. Thus, the exposure difference seemed to be associated with substantially lower apparent clearance and a smaller apparent volume of distribution rather than a slower terminal decline. Together with the proposed *in vivo* formation of an albumin adduct, this pharmacokinetic pattern is consistent with prolonged systemic circulation of **Albuplatin**-derived platinum.

**Figure 6.**
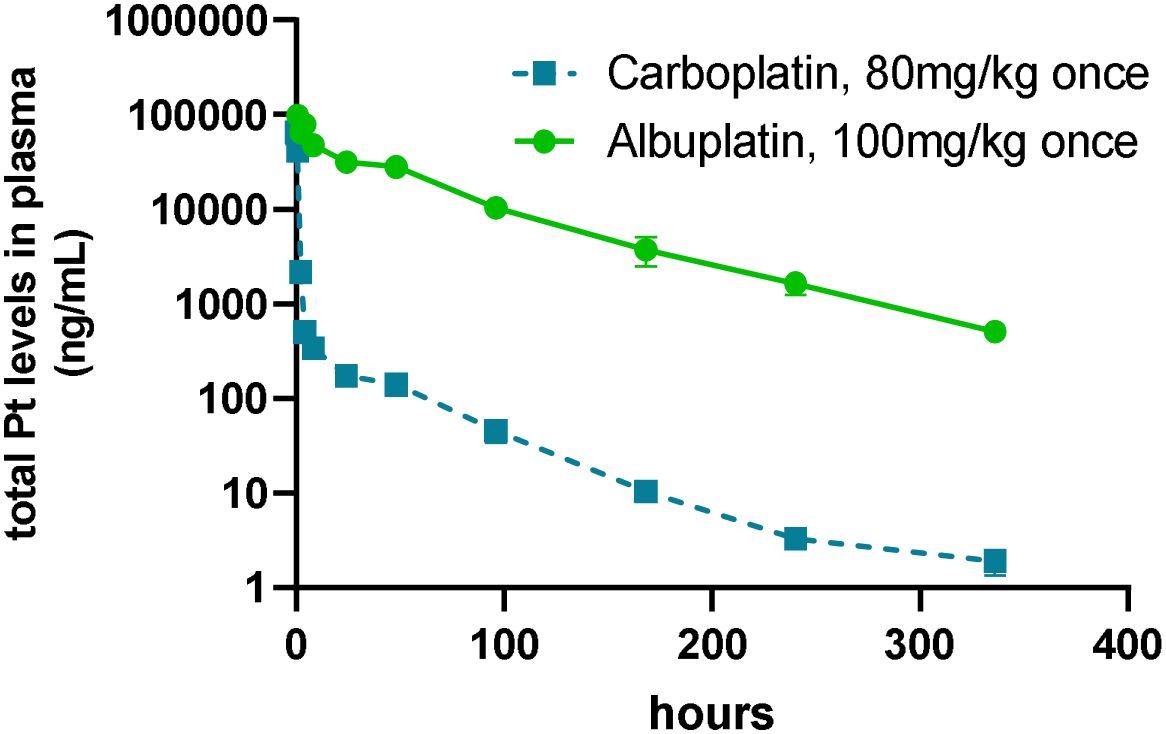
Total platinum levels in healthy Balb/c nude mice after single dose carboplatin and Albuplatin treatment. Mean (+/-SD) plasma concentration profiles of total platinum levels measured by ICP-MS after single i.v. administration of carboplatin (80 mg/kg) or **Albuplatin** (100 mg/kg) of female mice.

To get more information on the dependence of the pharmacokinetic on the injected dose, a second experiment was performed in healthy male Balb/c mice where **Albuplatin** was applied once i.v. at 12.5 mg/kg, 50 mg/kg or 200 mg/kg. Platinum levels after **Albuplatin** administration increased less than proportionally over the dose range of 12.5–200 mg/kg, indicating nonlinear pharmacokinetics, potentially through saturation of plasma-protein binding at higher concentrations (Suppl. Fig. S3). After administration of 12.5, 50 and 200 mg/kg, C_max_ values were 39,900±5,260, 85,400±11,100 and 181,000±33,200 ng/mL and AUC_inf_ was 1,283,000±159,000, 3,117,000±480,000 and 5,058,000±629,000 h*ng/mL, respectively.

Terminal half-lives were broadly comparable across dose groups, suggesting a similar fractional rate of decline during the terminal phase. In addition to the total platinum content, serum binding was assessed by SEC-ICP-MS measurements (Figure 7). These measurements revealed that in all mice most of the platinum was found in the albumin-containing fraction of the samples. However, at early time points in the higher dose groups, some non-protein-bound (low-molecular weight, LMW) platinum was detectable in a dose-dependent manner, aligning with the observed nonlinear pharmacokinetics and potential saturation of plasma-protein binding. In more detail, at the 5 min time point, the LMW fraction was 3% of the total platinum at 12.5 mg/kg, 13% at 50 mg/kg and ∼30% at 200 mg/kg, respectively (Figure 7). Already at the 4 h time point, LMW platinum species were no longer detectable. For the 200 mg/kg dose, measurements were also performed at 20 min and 1 h, revealing fast elimination with no detectable LMW species already at the 1 h time point.

**Figure 7.**
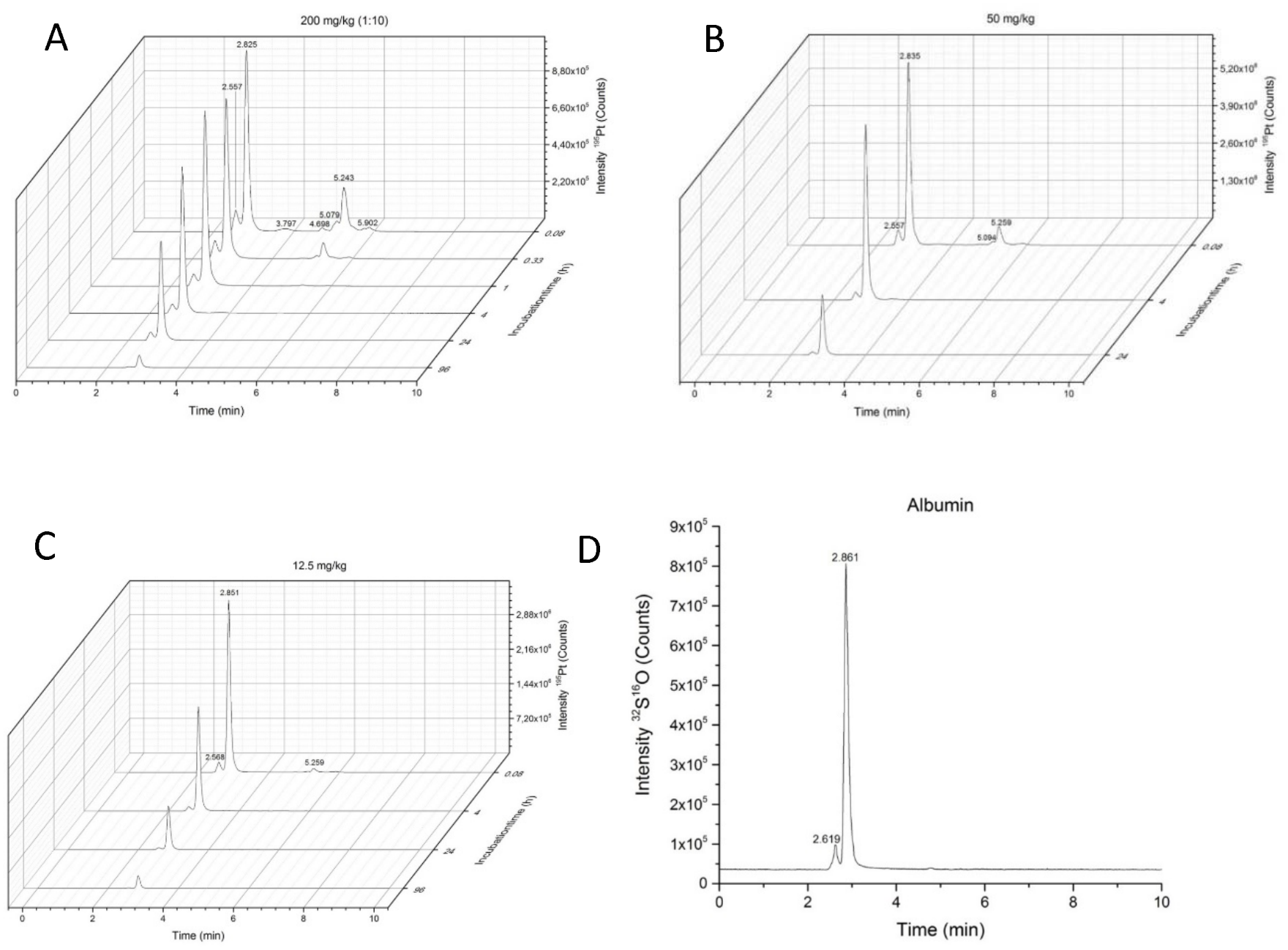
^195^Pt measurement of serum from mice treated with different doses of **Albuplatin** A) 12.5 mg/kg, B) 50 mg/kg, and C) 200 mg/kg at different time points. D) Reference SEC-ICP-MS measurement of the ^32^S^16^O trace of albumin.

To investigate the organ distribution and tumor-targeting properties, CT-26-bearing mice were once treated with **Albuplatin** (50 mg/kg i.v. = 15 mg Pt/kg), followed by tumor and tissue harvesting and blood sampling at several time points (24 h–18 days). Total platinum levels were again analyzed by ICP-MS (Figure 8A). Highest initial tissue concentrations were found in the tumor (up to 72 h), similar concentrations in liver, kidney and lung, and lowest exposure in the brain, reflecting limited penetration of albumin across the blood brain barrier. Platinum levels were rather low in the blood clot (containing the cellular blood fraction). This is noteworthy, as comparable samples after 24 h carboplatin exposure^41^ showed distinctly higher platinum levels in the blood clot than in the serum of the treated animals.

**Figure 8.**
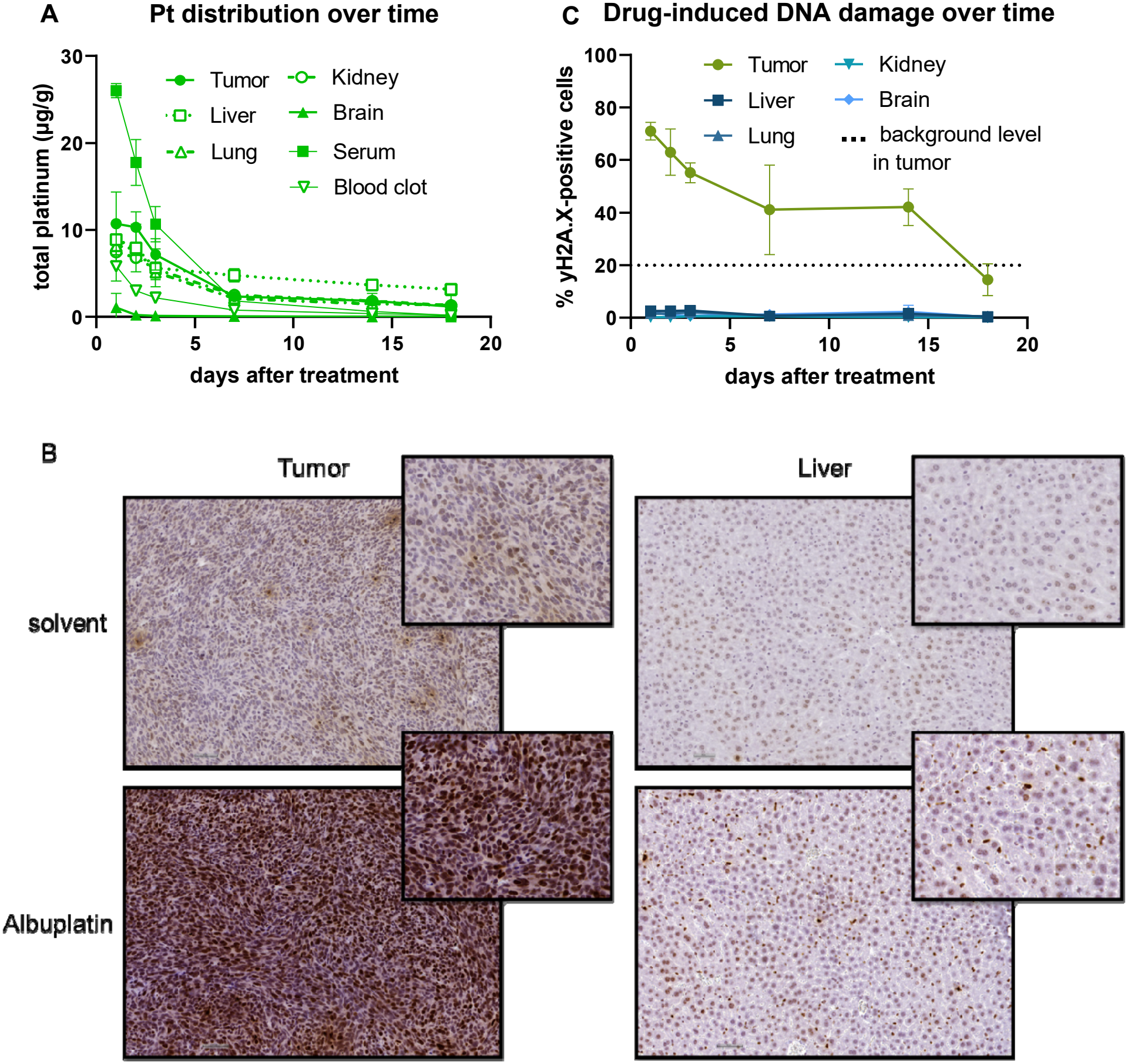
Tumor and tissue platinum levels and tumor-specific DNA damage in CT26-bearing mice after **Albuplatin** treatment. CT-26 cells were injected subcutaneously into the right flank of male BALB/c mice. Beginning with day 8, when the tumors reached a size of about 180 mm^3^, the mice were treated once i.v. with 50 mg/kg **Albuplatin**. After 24 h, 48 h, 72 h, 7 days, 14 days and 18 days, part of the mice was sacrificed (n=4 per group) and tumor as well as tissue samples harvested. Each of the samples were divided to be measured for platinum content by ICP-MS and paraffin-embedded for histological analysis. A) Total platinum levels. Data are means ± SD. B) Example pictures for DNA damage levels in the indicated tissues at the 24 h time point shown by pH2A.X stain. C) Percentage of pH2A.X-positive cells over time were analyzed by Definiens software, the dashed line indicates the background pH2AX levels of untreated CT26 tumors from reference experiments. Data are means ± SD.

With regard to the kinetics, following a rapid and distinct decline of tissue concentrations in the first 3 days after **Albuplatin** administration, highest platinum concentrations were maintained from day 7 on in the liver followed by tumor and kidney tissue. To better understand the tissue distribution compared to carboplatin, the 24 h values were compared to previously published data of carboplatin administered at an equimolar dose (30 mg/kg = 15 mg Pt/kg) (Suppl. Fig. S4).^41^ **Albuplatin** appeared to be retained in the body for a longer time than carboplatin (e.g. 5.5-fold in the kidney and 8.4-fold in the liver at 24 h). This retention is also observed in serum (>100-fold, with carboplatin levels <LOD after 24 h) and within the tumor tissue (13.6-fold higher concentration). Interestingly, higher concentrations (17.5-fold) at 24 h were also observed in the lung, a finding that warrants further investigation. In particular, tissue exposure over time, quantified as the area under the concentration–time curve (AUC), and tissue-to-serum AUC ratios should be determined to provide a more comprehensive assessment of tissue distribution and penetration than concentrations at a single time point.

Overall, **Albuplatin** administration resulted in substantially higher tissue platinum concentrations at 24 h than carboplatin administration, particularly in the lungs and tumor tissue. This distribution pattern shares certain characteristics with those reported for platinum-based nanoformulations^48^ and may reflect the proposed formation of an **Albuplatin**–albumin adduct *in vivo*. Despite the persistence of platinum in tissues, concentrations declined over time. Further characterisation of the extent and duration of tissue retention and the subsequent elimination of platinum is important for the clinical development of **Albuplatin**.

To further investigate how tissue platinum levels were associated with the induction of DNA damage, histological analysis with yH2A.X stains were performed (Figure 8B/C). Healthy tissues showed very low therapy-associated DNA damage (with a maximum of 3% yH2A.X-positive cells in liver samples on days 1-3). In contrast, massive DNA damage was observed in the tumor samples, which was highest after 24 h with ∼70% positive cells and therefore about 3.5-fold higher than the proportion of positive cells typically observed in the fast-growing CT26 tumors (20%). The strong DNA damage effect with more than 40% positive cells remained detectable for up to two weeks after treatment, indicating a long lasting and highly selective anticancer activity of **Albuplatin**.

### 2.7. Anticancer activity of Albuplatin against human xenografts of colon cancer and NSCLC *in vivo*

As a next step, we were interested, whether the promising activity of **Albuplatin** against CT26 allografts also translates to human xenograft systems. As a first model, human HCT116 colon carcinoma was chosen, and treated with the same regimen that had previously proven effective in CT26 allografts (20.4 mg/kg, applied for four times over two weeks). **Albuplatin** therapy efficiently inhibited tumor growth and resulted in long-term disease stabilization up to 109 days (compared to 31 days in the solvent treated reference group, Figure 9A). Comparable to the experiments in Balb/c mice, **Albuplatin** therapy was well tolerated with less than 10% loss in body weight (Suppl Fig. S5A).

**Figure 9.**
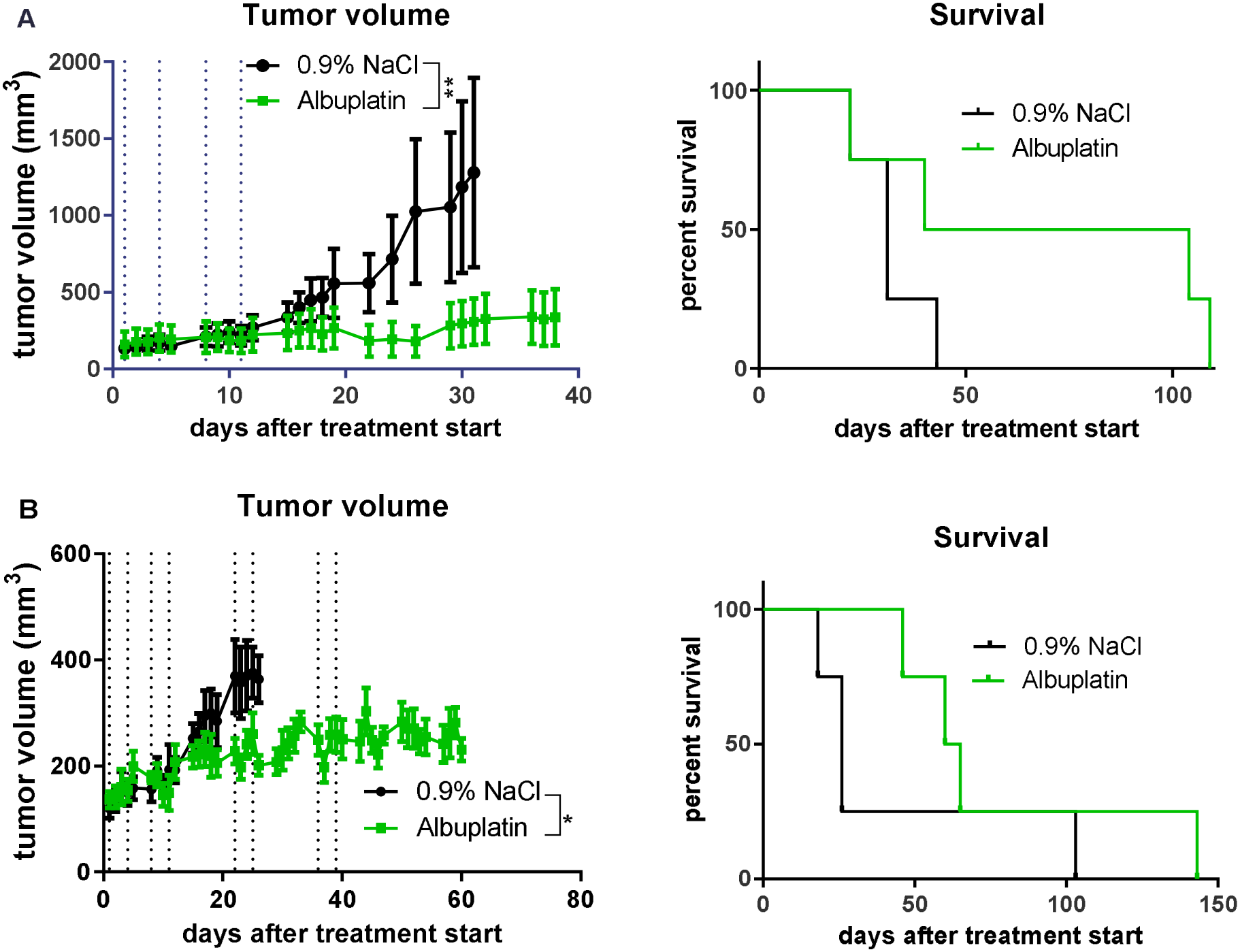
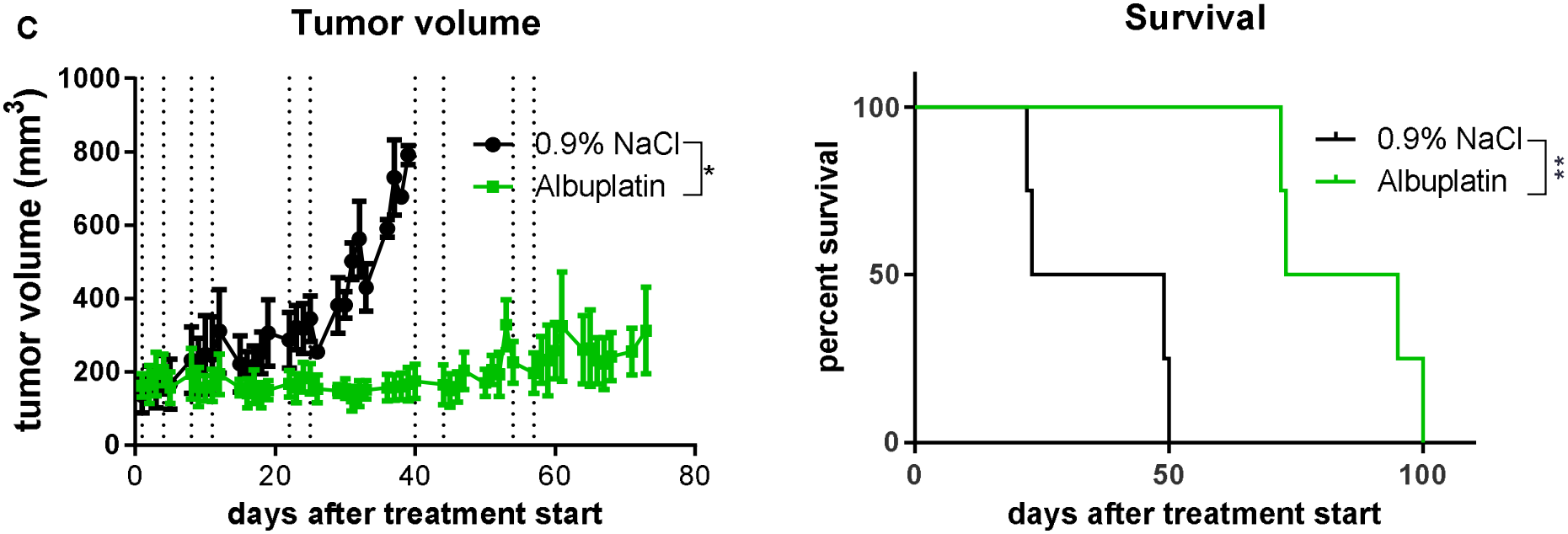
Anticancer activity of **Albuplatin** in human xenografts of colon and lung cancer. Tumor cells were injected subcutaneously into the right flank of male C.B.-17^scid/scid^ mice. When measurable tumors were formed, animals were treated (n= 4 per group) with 20.4 mg/kg **Albuplatin** dissolved in 0.9% NaCl i.v. (doses equimolar to 12 mg/kg carboplatin). Solvent control animals received 0.9% NaCl (i.v.). A) In HCT116 tumors, **Albuplatin** was applied 4 times (on day 1, 4, 8 and 11). B) in A549-bearing mice, **Albuplatin** was applied 8 times (on day 1, 3, 8, 11, 22, 25, 36, and 39) C) In H441-bearing animals, **Albuplatin** was applied 10 times (on day 1, 3, 8, 11, 22, 25, 40, 44, 54 and 57). Data is given as mean ± SEM. Statistical significance of tumor volume trajectories were calculated using a 2-way ANOVA, restricted to the period during which all animals were alive (**p < 0.01 and * p < 0.05). The overall survival is depicted via a Kaplan–Meier curve. Statistical significance was tested by log-rank test and Mantel–Cox posttest (**p < 0.01).

Encouraged by these results, we subsequently aimed for NSCLC tumors, where carboplatin is frequently applied as first-line therapy. As a first model, we tested A549 tumors, with an extended **Albuplatin** therapy scheme (after a recovery period by two more therapy cycles were applied). Upon this therapy scheme, mice experienced continuous loss of body weight up to 15– 20% (Suppl Fig S5B), however, with no other signs of toxicity. Importantly, **Albuplatin** therapy efficiently stopped tumor growth after 2 weeks of therapy and resulted in disease stabilization for up to 100 days (Figure 9B). Consequently, all treated animals experienced a distinct increase in median survival from 26 to 62.5 days (240% compared to solvent control) and were sacrificed due to tumor ulceration at a volume of 250–400 mm^3^. As a second NSCLC model, we selected H441 xenografts, which were treated in total with 10 **Albuplatin** doses over a period of 8 weeks. Also in this model, **Albuplatin** therapy efficiently stopped tumor growth already after the first application (with some short periods of tumor regression) and resulted in long-term disease stabilization (between 50 and 80 days) (Figure 9C). This resulted in a significantly increased median survival from 36 to 84 days (230% compared to solvent control). However, animals bearing H441 tumors experienced continuous loss of body weight. Together with signs of anemia (pale ears) and poor body condition, this necessitated the sacrifice of two of four mice three weeks after the last drug administration (Suppl. Fig. S5C). At necropsy, one of these mice had signs of internal bleedings and a fragile femoral bone structure (both signs of thrombocytopenia, a known adverse effect of carboplatin).^10^ Noteworthy, in both of these mice no tumor tissue could be isolated, as upon section the original tumor area contained only scar-like tissue. Based on these experiments, we hypothesize that **Albuplatin** could represent a promising new strategy for the treatment of both colon cancer and NSCLC, with 8 adiminstrations at 20 mg/kg as the defined MTD of **Albuplatin** for repeated dosing.

### 2.8. Activity against platinum-resistant human cancer *in vivo*

Development of drug resistance remains a major obstacle for successful treatment with platinum-based drugs. Platinum drug resistance can be based on multiple mechanisms and is frequently a multi-facetted phenomenon.^9^ Noteworthy, especially changes in cellular drug uptake e.g. by downregulation of the copper transporter or upregulation of ATP7A/B-mediated drug efflux are often reported.^49^ An attractive modality to circumvent drug resistance and at the same time enhance tumor-specific drug uptake into cancer cells is the use of alternative cellular uptake mechanisms. This has for example been shown for the use of the iron transport protein transferrin.^50, 51^ Noteworthy, albumin-conjugation was able to prevent ABC transporter-mediated drug efflux of e.g. doxorubicin by endocytotic drug delivery.^52^ Consequently, we hypothesized that also albumin-mediated uptake in case of **Albuplatin** could break platinum resistance. As a first resistance model, we employed HEp-2/7T cells, which are strongly resistant to carboplatin due to reduced platinum uptake (Suppl. Fig. S6) and increased glutathione levels.^53^ Indeed, while the tumor cells did not show any significant response to carboplatin therapy over the whole experiment, starting on the 5^th^ day after **Albuplatin** therapy, the tumor growth was distinctly inhibited resulting in a significantly prolonged overall mean survival from 39 to 71 days (Figure 10A). Also in the well-known platinum resistance model A2780/cis,^49^ **Albuplatin** had strong and significantly enhanced activity compared to carboplatin (Figure 10B). These findings suggest that the albumin-mediated drug delivery of **Albuplatin** has the potential to break acquired platinum resistance *in vivo*, highlighting its potential as a promising therapeutic candidate for treatment of platinum-refractory cancer.

**Figure 10.**
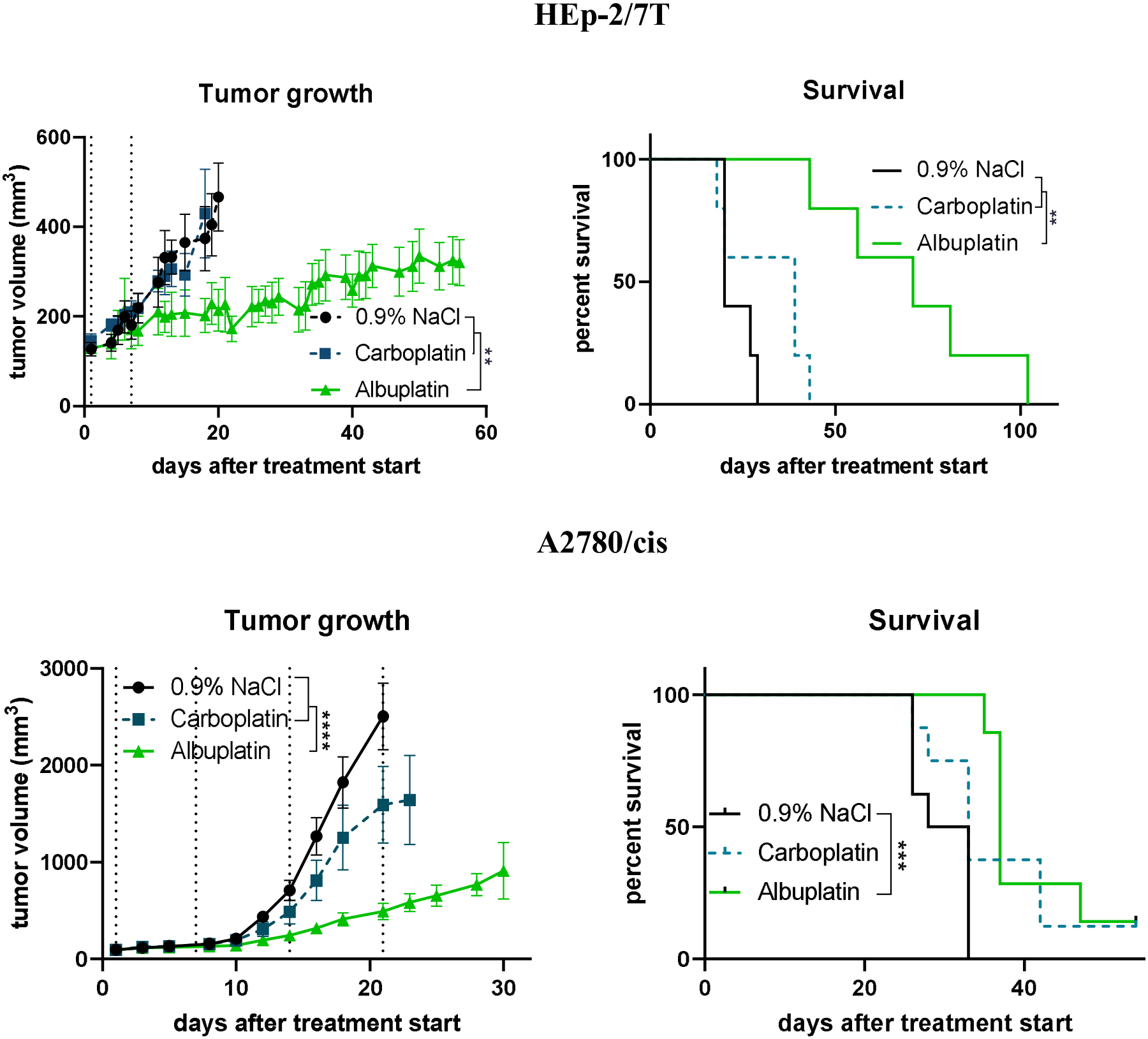
Anticancer activity of **Albuplatin** in human platinum-resistant xenografts. A) Carboplatin-resistant HEp-2/7T tumor cells were injected subcutaneously into the right flank of male C.B.-17^scid/scid^ mice. When measurable tumors were formed, animals (n= 5 per group) were treated i.v. with 50 mg/kg **Albuplatin** dissolved in 0.9% NaCl or 60 mg/kg carboplatin dissolved in 5% glucose on day 1 and 7. B) cisplatin-resistant A2780/cis cells were injected into the right flank of female Balb/c nude mice. When measurable tumors were formed, animals (n= 8 per group) were treated i.v. with 100 mg/kg **Albuplatin** dissolved in 0.9% NaCl or 80 mg/kg carboplatin dissolved in 5% glucose on day 1, 7, 14, and 21. Tumor data is given as mean ± SEM. Statistical significance of tumor volume trajectories were calculated using a 2-way ANOVA, restricted to the period during which all animals were alive (**p < 0.01). The overall survival is depicted via a Kaplan–Meier curve. Statistical significance was tested by log-rank test and Mantel–Cox posttest (**p < 0.01)

## 3. Conclusion

In the presented study, a library of maleimide-functionalized platinum(IV) complexes was synthesized and evaluated to identify a lead candidate for albumin-targeted drug delivery. The reductive stability was strongly dependent on the platinum core, with oxaliplatin- and carboplatin-based complexes exhibiting intermediate to high stability, whereas the cisplatin-based derivative underwent rapid reduction. Longer aliphatic linkers accelerated albumin binding, but this did not necessarily correlate to improved antitumor activity *in vivo*. Rapid reduction compromised efficacy but a carbamate linkage between the maleimide moiety and the platinum core was essential for in vivo efficacy. From the combined analytical and initial *in vivo* studies, **Albuplatin** bearing a C2 carbamate-linked maleimide and an acetate as axial ligand, emerged as the lead compound. It markedly inhibited CT26 tumor growth, induced complete remissions, and impressively prolonged survival, with 40% of animals remaining tumor-free until day 80.

The pharmacological properties of **Albuplatin** were further characterized in serum protein binding, pharmacokinetics, tissue distribution and antitumor activity studies. Following intravenous administration, **Albuplatin** rapidly and selectively bound to serum albumin, with negligible levels of unbound drug or conjugates with other plasma proteins. Albumin binding shifted its pharmacological behavior, resulting in a substantially prolonged plasma half-life and increased tumor accumulation compared with free carboplatin. **Albuplatin** treatment also induced substantial DNA damage in malignant tissue while causing minimal damage to healthy organs.

Additionally, **Albuplatin** displayed significant antitumor activity against human HCT116 colorectal as well as A549 and H441 non-small-cell lung cancer xenografts, where it provided sustained tumor growth control. Moreover, **Albuplatin** outperformed carboplatin in carboplatin-resistant HEp-2/7T and cisplatin-resistant A2780/cis xenografts. Together, these findings support albumin-targeted platinum delivery as a promising strategy to enhance antitumor efficacy and potentially overcome acquired platinum resistance *in vivo*.

In general, these findings position **Albuplatin** as a promising new candidate in the arsenal of albumin-binding drugs such as Aldoxorubicin and Abraxane, with which it shares its pharmacological behavior (e.g. extended plasma-half life, tumor accumulation) and tolerability.^23, 29, 54, 55, 56^ Noteworthy, the albumin-binding prodrug strategy is especially suitable for carboplatin to overcome several specific problems related to the application of the platinum(II) drug. Firstly, carboplatin is known to be almost entirely cleared from the body via the kidneys. Consequently, standard body-size dosing often leads to severe side effects or ineffective treatment in case of carboplatin, which results in the need of drug dosing based on the individual patient drug AUC using the “Calvert” formula.^57^ We have shown that our tumor-specifically activated albumin-targeted prodrug system has the potential to circumvent this problem, as albumin binding prohibits renal excretion of the drug, entry into the red blood cells as well as unspecific DNA damage in healthy tissue. Notably, there are also indications that exceeding physiologically available albumin levels through excessive dosing (e.g., excessively high single doses or overly frequent repeated administration) may lead to adverse effects commonly associated with carboplatin overdose, such as thrombocytopenia and liver damage. Secondly, resistance to platinum drugs is frequently associated with altered signaling processes resulting in reduced drug levels inside the cancer cells. Albumin binding enables bypassing such forms of drug resistance via two effects. On the one hand, the enhanced accumulation and retention of the **Albuplatin**-albumin adduct results in a persistently high drug levels in the tumor microenvironment, which prevents that cancer cells can simply tolerate treatment e.g. by temporary growth inhibition.^58, 59^ On the other hand, platinum resistance is frequently based on reduced intracellular drug levels, either via decreased uptake or increased efflux.^49^ However, albumin-mediated drug delivery could offer an alternative entry pathway (via endocytosis),^50–52^ with the potential to bypass these acquired resistance mechanisms and restoration of an effective drug delivery system.

Summarizing, **Albuplatin** is a promising new drug candidate on its path to clinical testing with high potential especially for patients with platinum-refractory tumors.

## 4. Experimental section

### 4.1. Chemicals

Potassium tetrachloridoplatinate was purchased from Johnson Matthey (Switzerland). Water for synthesis was taken from a reverse osmosis system and distilled twice before use. For HPLC measurements, Milli-Q water (18.2 MΩ·cm, Merck Milli-Q Advantage, Darmstadt, Germany) was used. All chemicals and solvents were purchased from commercial suppliers (Sigma-Aldrich, Merck, Acros, Fluka, and FisherScientific). All solutions were freshly prepared before usage. **Cisplatin**^60^**, carboplatin**^61^**, oxaliplatin**^62^**, coxplatin**^34^**, MeOx**^33^ **Mal-C_2_-NCO**^30^**, Mal-C_5_-NCO**^36^**, Mal-C_3_-isoBu anhydride**^37^**, Cis-OAc-OH**^63^**, Carbo-OAc-OH**^63^**, Ox-OAc-OH**^63^**, Ox-OMe-C_2_-Mal**^31^**, Ox-OAc-C_2_-Mal**^31^**, Ox-OAc-C_2_-C=CH_2_**^44^ were synthesized as described in the literature. **Mal-C_7_-NCO**, **COx-OAc-OH** and **MeOx-OAc-OH** were synthesized according to typical literature procedures.^30, 63^ Electrospray ionization (ESI) mass spectra were recorded on a Bruker amazon SL ion trap mass spectrometer in the positive and/or negative mode by direct infusion at the Mass Spectrometry Centre of the University of Vienna. One- and two-dimensional ^1^H, ^15^N and ^13^C spectra were recorded on a Bruker AV Neo 500 or AV III 600 spectrometer at 298K. For ^1^H and ^13^C NMR spectra, the solvent residual peak was taken as an internal reference. **The ^1^H and ^13^C NMR spectra of the final compounds are depicted in Figures S7−S15**. Purification by preparative reverse phase (RP) HPLC was performed on an Agilent 1200 series system using a Waters XBridge C18 column (19×250mm). Elemental analysis measurements were carried out on a PerkinElmer 2400 CHN elemental analyzer at the Microanalytical Laboratory of the University of Vienna and are within ±0.4%, confirming >95% purity. The content of TFA and water can vary between different batches of the same compound.

### 4.2. Chemical synthesis

#### 4.2.1. (OC-6-35)-Acetato[(1R,2R,4R)-4-methylcyclohexane-1,2-diamine]oxalato[2(2,5-dioxo-2,5-dihydro-1H-pyrrol-1-yl)ethylcarbamato]platinum(IV) (MeOx-OAc-C_2_-Mal)

**MeOx-OAc-OH** (50 mg; 0.1 mmol) was dissolved in dry DMF (1.5 mL) under argon at RT. **Mal-C_2_-NCO** (51.1 mg; 0.3 mmol) was added and the reaction mixture was left stirring for 16 h at RT. The crude was purified *via* preparative RP HPLC (0-0.5 min A:B 77:23, 0.5-20 min linear gradient to A:B 67:33, 20-23 min A:B 5:95, 23-26 min A:B 77:23 / A:H_2_O (+0.1% HCOOH), B:MeOH (+0.1% HCOOH)) and lyophilized to afford the title compound as a white solid (16.7 mg; 25%). ^1^H NMR (500 MHz, DMSO-d6) δ 9.69-9.48 (m, 1H, *N*H_2_), 8.61-8-41 (m, 1H, *N*H_2_), 8.38-8.11 (m, 2H, *N*H_2_), 6.99 (s, 2H, C*H*_Mal_), 6.83-6.74 + 6.43-6.34 (m, 1H, C*H*_Me_), 3.53-3.48 (m, 1H, C*H*_2_N(CO)_2_), 3.15-3.11 (m, 1H, C*H*_2_NH_Ca_), 2.98-2.93 (m, 1H, C*H*_2_NH_Ca_), 2.59-2.43 (m, 2H, C*H*_cHex_, under DMSO peak), 2.16-2.03 (m, 2H, C*H*_cHex_), 1.94 (s, 3H, PtOCOC*H*_3_), 1.55-1.40 (m, 3H, C*H*_cHex_), 1.30-1.07 (m, 2H, C*H*_cHex_), 1.03-0.82 (m, 4H, C*H*_cHex_ + C*H*_3_) ppm. MS (m/z): calcd. C_18_H_26_N_4_O_10_NaPt (M + Na)^+^, 676.1190; found, 676.1190. EA calcd C_18_H_26_N_4_O_10_Pt·0.5H_2_O: C, 32.63; H, 4.11; N, 8.47. Found: C, 32.69; H, 4.12; N, 8.15.

#### 4.2.2. (OC-6-44)-Acetatodiamminedichlorido[5-(2,5-dioxo-2,5-dihydro-1H-pyrrole-1-yl)pentylcarbamoyloxy]platinum(IV) (BTP-114; Cis-OAc-C_5_-Mal)

**Cis-OAc-OH** (250 mg; 0.66 mmol) was dissolved in dry DMF (2.5 mL) under argon at RT. **Mal-C_5_-NCO** (277 mg; 1.33 mmol) was added and the reaction mixture was left stirring for 40 h at RT. The crude was purified *via* preparative RP HPLC (20% MeOH (+0.1% HCOOH) in H_2_O (+0.1% HCOOH); isocratic) and lyophilised to afford the title compoun**d** as a yellow solid (136.4 mg; 35%). ^1^H NMR (500 MHz, DMSO-*d_6_*) δ 7.00 (s, 2H, C*H*_Mal_), 6.82-6.42 (m, 7H, N*H*_3_ + N*H*_Ca_), 3.40-3.33 (m, 2H, C*H*_2_N(CO)_2_), 2.91-2.81 (m, 2H, C*H*_2_NH_Ca_), 1.89 (s, 3H, PtOCOC*H*_3_), 1.50-1.49 (m, 2H, C*H*_2_), 1.40-1.29 (m, 2H, C*H*_2_), 1.22-1.13 (m, 2H, C*H*_2_) ppm. ^13^C NMR (126 MHz, DMSO-d6) δ 178.2 (PtO*<u>C</u>*OCH_3_), 171.1 (2x*C*O_Mal_), 163.9 (*C*ONH_Ca_), 134.5 (2x*C*H_Mal_), 40.7 (*C*H_2_NH_Ca_), 37.1 (*C*H_2_N(CO)_2_), 29.3 (*C*H_2_), 27.9 (*C*H_2_), 27.8 (*C*H_2_), 23.6 (*C*H_2_), 22.5 (PtOCO*<u>C</u>*H_3_) ppm. MS (m/z): calcd. C_12_H_22_N_4_O_6_NaPt (M + Na)^+^, 607.0454; found, 607.0453. EA calcd C_12_H_22_Cl_2_N_4_O_6_Pt: C, 24.67; H, 3.80; N, 9.59. Found: C, 24.48; H, 3.83; N, 9.69.

#### 4.2.3. (OC-6-44)-Acetato[(1R,2R)-cyclohexane-1,2-diamine]oxalato[4-(2,5-dioxo-2,5-dihydro-1H-pyrrol-1-yl)butanoato]platinum(IV) (Ox-OAc-C_3_-MalEs)

**Ox-OAc-OH** (150 mg; 0.32 mmol) was dissolved in dry DMF (2 mL) under argon at RT. **Mal-C_3_-isoBu anhydride** (135 mg; 0.48 mmol) was added and the reaction mixture was left stirring for 40 h at RT. The crude was purified *via* preparative RP HPLC (0-0.5 min A:B 85:15, 0.5-20 min linear gradient to A:B 65:35, 20-23 min A:B 5:95, 23-26 min A:B 85:15 / A:H_2_O (+0.1% HCOOH), B:MeOH (+0.1% HCOOH)) and lyophilised to afford the title compound as a white solid (84 mg; 41%). ^1^H NMR (500 MHz, DMSO-d6) δ 8.48-8.21 (m, 4H, N*H*_2_), 7.00 (s, 2H, C*H*_Mal_), 3.41-3.37 (m, 2H, C*H*_2_N(CO)_2_), 2.63-2.53 (m, 2H, C*H*_cHex_), 2.28-2.23 (t, J = 7.5 Hz, 2H, C*H*_2_COOPt), 2.14-2.08 (m, 2H, CH_cHex_), 1.95 (s, 3H, PtOCOC*H*_3_), 1.70-1.63 (quintet, J = 7.0 Hz, 2H, C*H*_2_), 1.53-1.46 (m, 2H, CH_cHex_), 1.46-1.37 (m, 2H, CH_cHex_), 1.21-1.11 (m, 2H, CH_cHex_) ppm. ^13^C NMR (126 MHz, DMSO-d6) δ 179.9 (PtO*<u>C</u>*OCH_2_), 178.5 (PtO*<u>C</u>*OCH_3_), 171.1 (2x*C*O_Mal_), 163.4 (2x*C*O_Ox_), 134.5 (2x*C*H_Mal_), 61.0 (2x*C*H_cHex_), 36.5 (*C*H_2_N(CO)_2_), 32.8 (PtOCO*<u>C</u>*H_2_), 30.9 (*C*H_2,cHex_), 24.2 (*C*H_2_), 23.5 (*C*H_2,cHex_), 23.4 (*C*H_2,cHex_), 23.0 (PtOCO*<u>C</u>*H_3_) ppm. MS (m/z): calcd. C_18_H_25_N_3_O_10_NaPt (M + Na)^+^, 661.1082; found, 661.1080. EA calcd C_18_H_25_N_3_O_10_Pt·1H_2_O: C, 32.93; H, 4.15; N, 6.40. Found: C, 33.02; H, 4.12; N, 6.33.

#### 4.2.4. (OC-6-34)-Acetatodiamminecyclobutane-1,1-dicarboxylato[2-(2,5-dioxo-2,5-dihydro-1H-pyrrol-1-yl)ethylcarbamato]platinum(IV) (Albuplatin; Carbo-OAc-C_2_-Mal)

**Carbo-OAc-OH** (261.3 mg; 0.67 mmol) was dissolved in dry DMF (2 mL) under argon at RT. **Mal-C_2_-NCO** (145.6 mg; 1.34 mmol) was added and the reaction mixture was left stirring for 16 h at RT. The crude was purified *via* preparative RP HPLC (7% MeCN (+0.1% HCOOH) in H_2_O (+0.1% HCOOH); isocratic) and lyophilised to afford the title compound as a white solid (104.3 mg; 29%). ^1^H NMR (500 MHz, DMSO-*d_6_*) δ 6.98 (s, 2H, C*H*_Mal_), 6.69-6.28 (m, 7H, N*H*_3_ + N*H*_Ca_), 3.39-3.27 (m, 2H, C*H*_2_N(CO)_2_, under H_2_O peak), 3.07-3.00 (m, 2H, C*H*_2_NH_Ca_), 2.59-2.43 (m, 4H, C*H*_2,carbo_, under DMSO peak), 1.89 (s, 3H, PtOCOC*H*_3_), 1.84-1.75 (quintet, J = 8.0 Hz, 2H, C*H*_2,carbo_) ppm. ^13^C NMR (126 MHz, DMSO-d6) δ 177.4 (PtO*<u>C</u>*OCH_3_), 176.1 (2x*C*O_carbo_), 171.1 (2x*C*O_Mal_), 163.2 (*C*ONH_Ca_), 134.5 (2x*C*H_Mal_), 55.4 (*C*_q,Carbo_), 38.9 (*C*H_2_NH_Ca_), 37.4 (*C*H_2_N(CO)_2_), 31.4 (*C*H_2,carbo_), 31.1 (*C*H_2,carbo_), 22.5 (PtOCO*<u>C</u>*H_3_), 15.7 (*C*H_2,Carbo_) ppm. MS (m/z): calcd. C_15_H_22_N_4_O_10_NaPt (M + Na)^+^, 636.0877; found, 636.0871. EA calcd C_15_H_22_N_4_O_10_Pt·0.5H_2_O: C, 28.94; H, 3.72; N, 9.00. Found: C, 28.76; H, 3.56; N, 9.13.

#### 4.2.5. (OC-6-35)-Acetato[(1R,2R,4R)-4-methylcyclohexan-1,2-diamin]oxalato[2-(2,5-dioxo-2,5-dihydro-1H-pyrrol-1-yl)ethylcarbamato]platinum(IV) (MeOx-OAc-C_5_-Mal)

**MeOx-OAc-OH** (52 mg; 0.11 mmol) was dissolved in dry DMF (1.5 mL) under argon at RT. **Mal-C_5_-NCO** (66.6 mg; 0.32 mmol) was added and the reaction mixture was left stirring for 17 h at RT. The crude was purified *via* preparative RP HPLC (0-0.5 min A:B 82:18, 0.5-20 min linear gradient to A:B 72:28, 20-23 min A:B 5:95, 23-26 min A:B 72:28 / A:H_2_O (+0.1% HCOOH), B:MeCN (+0.1% HCOOH)) and lyophilised to afford the title compound as a white solid (23.2 mg; 31%). ^1^H NMR (500 MHz, DMSO-d6) δ 9.94-9.43 (m, 1H, *N*H_2_), 8.75-8-41 (m, 1H, *N*H_2_), 8.38-8.06 (m, 2H, *N*H_2_), 7.00 (s, 2H, C*H*_Mal_), 6.81-6.71 + 6.36-6.26 (m, 1H, N*H*_Ca_), 3.39-3.27 (m, 2H, C*H*_2_N(CO)_2_, under H_2_O peak), 2.94-2.76 (m, 2H, C*H*_2_NH_Ca_), 2.14-2.00 (m, 2H, C*H*_cHex_), 1.94 (s, 3H, PtOCOC*H*_3_), 1.55-1.02 (m, 12H, C*H*_cHex_ + C*H*_2_), 1.00-0.82 (m, 4H, C*H*_cHex_ + C*H*_3_) ppm. MS (m/z): calcd. C_21_H_32_N_4_O_10_NaPt (M + Na)^+^, 718.1660; found, 718.1661. EA calcd C_21_H_32_N_4_O_10_Pt·0.5H_2_O: C, 35.80; H, 4.72; N, 7.95. Found: C, 36.11; H, 4.68; N, 7.63.

#### 4.2.6. (OC-6-34)-Acetatodiammine(cyclobutane-1,1-dicarboxylato)[5-(2,5-dioxo-2,5-dihydro-1H-pyrrol-1-yl)pentylcarbamato]platinum(IV) (Carbo-OAc-C_5_-Mal)

**Carbo-OAc-OH** (414 mg; 0.93 mmol) was dissolved in dry DMF (4 mL) under argon at RT. **Mal-C_5_-NCO** (385 mg, 1.85 mmol) was added and the reaction mixture was left stirring for 17 h at RT. The crude was purified *via* preparative RP HPLC (17% MeCN (+0.1% HCOOH) in H_2_O (+0.1% HCOOH); isocratic) and lyophilised to afford the title compound as a white solid (141 mg; 23%). ^1^H NMR (500 MHz, DMSO-d6) δ 6.99 (s, 2H, C*H*_Mal_), 6.66-6.32 (m, 7H, N*H*_3_ + N*H*_Ca_), 3.39-3.27 (m, 2H, C*H*_2_N(CO)_2_, under H_2_O peak), 2.90-2.82 (m, 2H, C*H*_2_NH_Ca_), 2.59-2.43 (m, 4H, C*H*_2,carbo_, under DMSO peak), 1.89 (s, 3H, PtOCOC*H*_3_), 1.85-1.74 (quintet, J = 8.1 Hz, 2H, C*H*_2,carbo_), 1.48-1.40 (m, 2H, C*H*_2_), 1.38-1.27 (m, 2H, C*H*_2_), 1.20-1.07 (m, 2H, C*H*_2_) ppm. ^13^C NMR (126 MHz, DMSO-d6) δ 177.4 (PtO*<u>C</u>*OCH_3_), 176.2 (2x*C*O_carbo_), 171.1 (2x*C*O_Mal_), 163.2 (*C*ONH_Ca_), 134.5 (2x*C*H_Mal_), 55.4 (*C*_q,Carbo_), 40.7 (*C*H_2_NH_Ca_), 37.0 (*C*H_2_N(CO)_2_), 31.7 (*C*H_2,carbo_), 30.8(*C*H_2,carbo_), 29.3 (*C*H_2_), 27.9 (*C*H_2_), 23.6 (*C*H_2_), 22.5 (PtOCO*<u>C</u>*H_3_), 15.5 (*C*H_2,Carbo_) ppm. MS (m/z): calcd. C_18_H_28_N_4_O_10_NaPt (M + Na)^+^, 678.1347; found, 678.1334. EA calcd C_18_H_28_N_4_O_10_Pt·0.5H_2_O: C, 32.53; H, 4.40; N, 8.43. Found: C, 32.66; H, 4.36; N, 8.23.

#### 4.2.7. (OC-6-34)-Acetatodiammine(cyclobutane-1,1-dicarboxylato)[7-(2,5-dioxo-2,5-dihydro-1H-pyrrol-1-yl)heptylcarbamato]platinum(IV) (Carbo-OAc-C_7_-Mal)

**Carbo-OAc-OH** (351 mg; 0.78 mmol) was dissolved in dry DMF (4 mL) under argon at RT. **Mal-C_7_-NCO** (556 mg, 2.35 mmol) was added and the reaction mixture was left stirring for 17 h at RT. The crude was purified *via* preparative RP HPLC (24% MeCN (+0.1% HCOOH) in H_2_O (+0.1% HCOOH); isocratic) and lyophilised to afford the title compound as a white solid (78 mg; 15%). ^1^H NMR (500 MHz, DMSO-*d_6_*) δ 7.00 (s, 2H, C*H*_Mal_), 6.70-6.29 (m, 7H, N*H*_3_ + N*H*_Ca_), 3.38-3.34 (m, 2H, C*H*_2_N(CO)_2_, under H_2_O peak), 2.88-2.84 (m, 2H, C*H*_2_NH_Ca_), 2.59-2.43 (m, 4H, C*H*_2,carbo_, under DMSO peak), 1.89 (s, 3H, PtOCOC*H*_3_), 1.82-1.76 (quintet, J = 7.9 Hz, 2H, C*H*_2,carbo_), 1.49-1.41 (m, 2H, C*H*_2_), 1.35-1.25 (m, 2H, C*H*_2_), 1.24-1.12 (m, 6H, C*H*_2_).) ppm. ^13^C NMR (126 MHz, DMSO-d6) δ 177.5 (PtO*<u>C</u>*OCH_3_), 176.1 (2x*C*O_carbo_), 171.1 (2x*C*O_Mal_), 163.3 (*C*ONH_Ca_), 134.5 (2x*C*H_Mal_), 55.4 (*C*_q,Carbo_), 40.9 (*C*H_2_NH_Ca_), 37.0 (*C*H_2_N(CO)_2_), 31.6 (*C*H_2,carbo_), 30.9 (*C*H_2,carbo_), 29.7 (*C*H_2_), 28.3 (*C*H_2_), 27.9 (*C*H_2_), 26.2 (*C*H_2_), 26.1 (*C*H_2_), 22.5 (PtOCO*<u>C</u>*H_3_), 15.7 (*C*H_2,Carbo_) ppm. MS (m/z): calcd. C_20_H_32_N_4_O_10_NaPt (M + Na)^+^, 706.1660; found, 706.1647. EA calcd C_20_H_32_N_4_O_10_Pt·0.5H_2_O: C, 34.68; H, 4.80; N, 8.09. Found: C, 34.76; H, 4.77; N, 8.06.

#### 4.2.8. (OC-6-34)-Acetatocyclobutane-1,1-dicarboxylato(trans-1,2-cyclohexanediamine)[2-(2,5-dioxo-2,5-dihydro-1H-pyrrol-1-yl)ethylcarbamato]platinum(IV) (COx-OAc-C_2_-Mal)

**Cox-OAc-OH** (154 mg; 0.29 mmol) was dissolved in dry DMF (3 mL) under argon at RT. **Mal-C_2_-NCO** (194 mg, 1.17 mmol) was added and the reaction mixture was left stirring for 17 h at RT. The crude was purified *via* preparative RP HPLC (9% MeCN (+0.1% HCOOH) in H_2_O (+0.1% HCOOH); isocratic) and lyophilised to afford the title compound as a white solid (13.5 mg; 7%). ^1^H NMR (500 MHz, DMSO-d6) δ 9.95-9.79 (m, 1H, N*H*_2_), 8.56-8.40 (m, 1H, N*H*_2_), 8.34-8.01 (m, 2H, N*H*_2_), 6.99 (s, 2H, C*H*_Mal_), 6.61-6.55 + 6.32-6.22 (m, 1H, N*H*_Ca_), 3.55-3.49 (m, 1H, C*H*_2_N(CO)_2_), 3.42-3.23 (m, 1H, C*H*_2_N(CO)_2_, under H_2_O peak), 3.18-3.11 (m, 1H, C*H*_2_NH_Ca_), 3.00-2.91 (m, 1H, C*H*_2_NH_Ca_), 2.72-2.63 (m, 1H, C*H*_cHex_), 2.59-2.53 (m, 1H, C*H*_cHex_), 2.47-2.41 (m, 4H, C*H*_2,carbo_), 2.17-2.09 (m, 2H, C*H*_cHex_), 1.92 (s, 3H, PtOCOC*H*_3_), 1.84-1.73 (quintet, J = 8.0 Hz, 2H, C*H*_2,carbo_), 1.56-1.48 (m, 2H, C*H*_cHex_), 1.42-1.28 (m, 2H, C*H*_cHex_), 1.26-1.11 (m, 2H, C*H*_cHex_) ppm. ^13^C NMR (126 MHz, DMSO-d6) δ 178.7 (PtO*<u>C</u>*OCH_3_), 176.2 (2x*C*O_carbo_), 171.0 (2x*C*O_Mal_), 164.3 (*C*ONH_Ca_), 134.5 (2x*C*H_Mal_), 61.0 (*C*H_cHex_), 60.8 (*C*H_cHex_), 55.5 (*C*_q,Carbo_), 38.9 (*C*H_2_NH_Ca_), 37.2 (*C*H_2_N(CO)_2_), 31.7 (*C*H_2,cHex_), 31.0 (*C*H_2,cHex_), 30.3 (2x*C*H_2,Carbo_), 23.6 (*C*H_2,cHex_), 23.5 (*C*H_2,cHex_), 23.1 (PtOCO*<u>C</u>*H_3_), 15.5 (*C*H_2,Carbo_) ppm. MS (m/z): calcd. C_21_H_30_N_4_O_10_NaPt (M + Na)^+^, 716.1504; found, 716.1487. EA calcd C_21_H_30_N_4_O_10_Pt·1H_2_O: C, 35.45; H, 4.53; N, 7.87. Found: C, 35.38; H, 4.38; N, 7.51.

#### 4.2.9. (OC-6-34)-Acetatocyclobutane-1,1-dicarboxylato[(1R,2R)-1,2-cyclohexanediamine][5-(2,5-dioxo-2,5-dihydro-1H-pyrrol-1-yl)pentylcarbamato]platinum(IV) (COx-OAc-C_5_-Mal)

**COx-OAc-OH** (301 mg; 0.57 mmol) was dissolved in dry DMF (6 mL) under argon at RT. **Mal-C_5_-NCO** (595 mg, 2.85 mmol) was added and the reaction mixture was left stirring for 17 h at RT. The crude was purified *via* preparative RP HPLC (19% MeCN (+0.1% HCOOH) in H_2_O (+0.1% HCOOH); isocratic) and lyophilised to afford the title compound as a white solid (65 mg; 16%). ^1^H NMR (500 MHz, DMSO-d6) δ 10.11-9.78 (m, 1H, N*H*_2_), 8.60-8.45 (m, 1H, N*H*_2_), 8.39-8.21 (m, 1H, N*H*_2_), 8.11-7.97 (m, 1H, N*H*_2_), 6.99 (s, 2H, C*H*_Mal_), 6.55-6.45 + 6.24-6.19 (m, 1H), 3.39-3.27 (m, 2H, C*H*_2_N(CO)_2_, under H_2_O peak), 2.96-2.79 (m, 2H, C*H*_2_NH_Ca_), 2.59-2.43 (m, 6H, C*H*_2,carbo_ + C*H*_cHex_, under DMSO peak), 2.15-2.05 (m, 2H, C*H*_cHex_), 1.93 (s, 3H, PtOCOC*H*_3_), 1.85-1.73 (quintet, J = 8.0 Hz, 2H, C*H*_2,carbo_), 1.54-1.29 (m, 8H, C*H*_cHex_ + C*H*_2_), 1.20-1.04 (m, 4H, C*H*_cHex_ + C*H*_2_) ppm. ^13^C NMR (126 MHz, DMSO-d6) δ 178.9 (PtO*<u>C</u>*OCH_3_), 176.2 (2x*C*O_carbo_), 171.1 (2x*C*O_Mal_), 164.5 (*C*ONH_Ca_), 134.5 (2x*C*H_Mal_), 61.2 (*C*H_cHex_), 61.0 (*C*H_cHex_), 55.5 (*C*_q,Carbo_), 40.6 (*C*H_2_NH_Ca_), 37.0 (*C*H_2_N(CO)_2_), 31.2 (*C*H_2,Carbo_), 31.0 (*C*H_2,Carbo_), 30.9 (*C*H_2,cHex_), 30.8 (*C*H_2,cHex_), 29.2 (*C*H_2_), 27.8 (*C*H_2_), 23.6 (*C*H_2,cHex_), 23.4 (*C*H_2,cHex_ + *C*H_2_), 23.1 (PtOCO*<u>C</u>*H_3_), 15.6 (*C*H_2,Carbo_) ppm. MS (m/z): calcd. C_24_H_36_N_4_O_10_NaPt (M + Na)^+^, 758.1973; found, 758.1960. EA calcd C_24_H_36_N_4_O_10_Pt·0.5H_2_O: C, 38.71; H, 5.01; N, 7.52. Found: C, 38.71; H, 4.95; N, 7.34.

### 4.3. HPLC measurements

#### 4.3.1. Reduction kinetics

Phosphate buffer (20 mM, pH 6.0) containing 700 µM platinum compound and 1% DMF was incubated at 20 °C, with the addition of 0.1 eq. horse heart cytochrome C and 10 eq. reduced NADH. The reaction was monitored on a Thermo Scientific Dionex UltiMate 3000 UHPLC-system using a Waters Acquity UPLC BEH peptide C18 1.7 μm 2.1 × 100 mm column. Milli-Q water, containing 0.1% TFA, and acetonitrile containing 0.1% TFA were used as eluents. Only for Carbo-OAc-C_7_-Mal, methanol, containing 0.1% TFA was used instead. A gradient of 5–95% over 7 minutes was used. To evaluate the reaction progress, the peak area of the parent complex was monitored. This approach was necessary because, in most cases, the reduction products exhibited insufficient retention to be clearly separated from the injection peak.

#### 4.3.2. Albumin-binding kinetics

Phosphate buffer (20 mM, pH 6.0) containing 50 µM platinum compound and 2% DMF was incubated at 20 °C, with the addition of 6 eq. albumin. The reaction was monitored on a Thermo Scientific Dionex UltiMate 3000 UHPLC-system using a Waters Acquity UPLC BEH peptide C18 1.7 μm 2.1 × 100 mm column. Milli-Q water, containing 0.1% TFA, and acetonitrile containing 0.1% TFA were used as eluents. A gradient of 5–95% over 7 minutes was used. To evaluate the reaction progress, the peak area of the parent complex was monitored.

### 4.4. Cell culture

Detailed information about the used cell lines is provided in Suppl. Table S3. All cell cultures were grown under standard conditions and regularly checked for *Mycoplasma* contamination. Fetal bovine calf serum (FBS) was purchased from PAA (Linz, Austria). The resistant subclones were continuously selected with the indicated drugs.

### 4.5. Animals

Eight- to twelve-week-old mice were purchased from Envigo Laboratories (San Pietro al Natisone, Italy). The animals were kept in a pathogen-free condition, controlled environment with 12 h light-dark cycle and every procedure was done in a laminar airflow cabinet. All experiments were approved by the Ethics Committee for the Care and Use of Laboratory Animals at the Medical University Vienna (proposal numbers BMBWF-66.009/0157-V/3b/2019 and 2022-0.770.291) and performed according to the guidelines from the Austrian Animal Science Association and from the Federation of European Laboratory Animal Science Associations (FELASA).

### 4.6. CT26 allograft anticancer activity experiments

CT-26 cells (5×10^5^ in serum-free medium) were injected subcutaneously into the right flank of male Balb/c mice. Therapy was started when tumor nodules were palpable (day 4). Animals were treated i.v. with the drugs (dissolved in 0.9% NaCl) at concentrations indicated in Suppl. Table S1 on day 4, 7, 11 and 14 after cell inoculation. Animals were controlled for distress development every day and tumor size was assessed regularly by caliper measurement. Tumor volume was calculated using the formula: (length × width^2^)/2. In the overall survival experiments, mice were sacrificed by cervical dislocation in the case of a tumor length >20 mm or tumor ulceration.

### 4.7. Single dose experiments in nude mice

Healthy nude mice were treated with a single dose of carboplatin (80 mg/kg = 42.0 mg Pt/kg) or Albuplatin (100 mg/kg = 30.9 mg Pt/kg). The drug formulations were based on 5 mM citrate-buffer (pH 5.0). Blood samples were taken at 0.1, 0.5, 2, 4, 8, 24, 48, 96, 168, 240, and 336 h post-administration (3 mice/timepoint) using K2-EDTA tubes and kept on ice until centrifugation at 4°C before storage at −80°C. For ICP-MS analysis, 10 μL mouse plasma was combined with 1.99 mL of iridium internal standard solution and mixed for ≥30 minutes before analysis. An aliquot of each processed sample was then analyzed by ICP-MS together with quality control samples and a multilevel calibration. Calibration samples were prepared by mixing mouse plasma with calibration stock solutions to give nominal concentrations of 1.00, 2.50, 10.0, 50.0, 200, 500, 750, and 1000 ng/mL. A dual calibration line was run bracketing the study samples. Plasma blanks prepared without (matrix blank), and with internal standard (QC0), were included with each analytical run.

### 4.8. Single dose experiments in tumor-free Balb/c mice

Healthy, male Balb/c mice were treated with a single dose of Albuplatin (200 mg/kg [n=8], 50 mg/kg [n=3] or 12.5 mg/kg [n=4] i.v. dissolved in 0.9% NaCl). Six to 12 samples were collected via the mandibular vein of the mice for each dosing group (200 mg/kg: 5 min, 1 h, 24 h, 72 h, 5 d, 9 d [n=4] or 20 min, 4 h, 48 h, 96 h, 7 d, 11 d, 14 d, 17 d [n=4]; 12 mg/kg and 50 mg/kg: 5 min, 4 h, 24 h, 48 h, 72 h, 96 h, 5 d, 7 d, 9 d, 11 d, 14 d, 17 d). Blood samples were allowed to clot at room temperature. Serum was collected by centrifugation at 900 g for 10 min twice and stored at −20 °C.

Total platinum content was measured via flow injection (FI)-ICP-MS following digestion in PFA vials using an open-vessel graphite heating system (Labter, ODLAB). Samples were treated with 2 mL of 20% HNO_3_ (suprapur, VWR) and 100 µL H_2_O_2_ (30%, Merck) and heated via a multi-step temperature program up to 200 °C for approximately 6 h. After cooling, the digested solutions were transferred to 15 mL tubes, rinsed twice with ultrapure H_2_O (18.2 MΩ cm, Milli-Q), and diluted to a final volume of ∼10 mL (< 5% HNO_3_). Analysis was performed using an Agilent 7800 ICP-MS (Agilent Technologies, Tokyo, Japan) equipped with an Agilent SPS 4 autosampler (Agilent Technologies, Tokyo, Japan) and a MicroMist nebulizer (0.2 mL/min uptake rate). Platinum and rhenium (internal standard) standards were obtained from Labkings (Hilversum, Netherlands). Data evaluation was performed with the Agilent MassHunter software package (Version C.01.04). The experimental parameters for ICP-MS are summarized in Suppl. Table S4.

### 4.9. SEC–ICP–MS analysis

A 5 mM Albuplatin stock solution in MilliQ H_2_O was diluted in human serum (Sigma Aldrich, H4522) or human plasma to a final concentration of 100 µM and incubated at 37°C. Samples were analyzed hourly for 5 h, with a H_2_O blank run between each measurement. For protein coincubation experiments 200 µM solutions of α_1_-antitrypsin (Sigma Aldrich, A6150), apo-transferrin (Sigma Aldrich, T1147), α_1_-acid glycoprotein (Sigma Aldrich, G9885), fibrinogen (Sigma Aldrich, F3879), haptoglobin (Athens, 16-16-080116) and albumin (Albuminbio, #1001) in MilliQ H_2_O were prepared. 1 µL of the 5 mM Albuplatin stock solution in MilliQ H_2_O was added to each protein solution (final concentration 100 µM), put into the autosampler at 37°C and measured after 2 h of incubation. Between each sample, a pure water blank was measured.

Murine serum samples (see details above) collected at 5 min, 4 h, 24 h, and 96 h following administration of Albuplatin at doses of 12.5 and 50 mg/kg were analyzed directly by SEC-ICP-MS. For the 200 mg/kg dose, additional samples collected at 20 min and 1 h were available. These samples were diluted 1:10 with 50 mM ammonium acetate buffer (pH 6.8) prior to analysis. The autosampler temperature was maintained at 4°C.

The instrumental setup consisted of an Agilent 1200 HPLC (Agilent Technologies, Waldbronn, Germany) coupled to an Agilent 7800 ICP-MS (Agilent Technologies, Tokyo, Japan). Detailed instrumental parameters are provided in **Table 1** and **Table 2**.

**Table 1.** ICP-MS operation parameters.

|  |  |
|---|---|
| Nebulizer | Quartz |
| Spray chamber | Scott type |
| Nebulizer gas flow | 1.08 L/min |
| Aux. gas | 0.90 L/min |
| Plasma gas | 15 L/min |
| Reaction gas | 30 % (O<sub>2</sub>) |
| RF power | 1550 W |
| m/z measured | 48, 195 |

**Table 2.** Chromatographic conditions.

|  |  |
|---|---|
| HPLC column | Acquity UPLC BEH 200 1.7 µm, 4.6x150 mm, |
| Eluent | 50 mM CH3COONH4, pH = 6.8 |
| Flow rate | 400 µl/min |
| Injection volume | 2-5 µl |
| Column temperature | 37°C |

### 4.10. Organ and tumor distribution in CT26-bearing mice after a single Albuplatin dose

CT-26 cells (5×10^5^ in 50 µl serum-free RMPI medium) were injected into the flank of 25 male Balb/c mice. On day 8, when tumors had reached a size of 25-500 mm^3^, all animals were treated with a single i.v. dose of Albuplatin (50 mg/kg dissolved in 0.9% NaCl). After 24 h, 48 h, 72 h, 7 days, 14 days and 18 days, always four mice were anesthetized (rompun/ketavet) and blood was collected by heart puncture. The anesthetized mice were sacrificed by cervical dislocation and organs (lung, kidney, liver, brain, bone, heart and spleen) as well as tumor samples were harvested. Blood samples were stored at room temperature ∼25 min to allow clotting, then serum was separated from the cellular compartment by centrifugation (two times, 900 g, 10 min 4°C). Serum samples as well as tumor/organ samples for ICP-MS were stored at −20°C. Sample digestion and ICP-MS measurements were performed as described above. Additionally, tissue samples of all mice were formalin-fixed, paraffin-embedded and sliced into 3 µm thick sections to allow histological evaluation. As a first step for tissue evaluation, hematoxylin and eosin staining was performed by routine procedures. To evaluate DNA damage, staining against the marker yH2A.X was performed. For this purpose, the samples were heated for 10 min in 10 mM citrate buffer (pH 6.0), followed by incubation with the yH2A.X primary antibody (#9718, Cell Signaling Technology, USA) diluted in antibody diluent (#8112, Cell Signaling Technology, USA). Binding of primary antibodies was detected with the UltraVision LP detection system according to the manufacturer’s instructions (Thermo Fisher Scientific), followed by incubation with 3,3′-diaminobenzidine (Dako, cat.no. K3468) and counterstaining with hematoxylin Gill III (Merck, cat.no. 1.05174.0500). Quantification of % of yH2A.X-positive cells was performend using Definiens software.

### 4.11. Anticancer activity experiments in human xenografts (SCID mice)

The human cancer cells (A549, HCT116, H441, or Hep/T7) were injected in serum-free medium subcutaneously into the right flank of male C.B.16 ^Scid/scid^ mice (1 x 10^6^ in 50 µl). In case of Hep/T7 cells the resistance of the injected cancer cell clone was confirmed also by MTT experiments (Suppl. Figure S6A). Therapy was started when tumor nodules were clearly measurable. Animals were treated i.v. with 20.5 mg/kg Albuplatin dissolved in 0.9% NaCl on the indicated days. Animals were controlled for distress development every day and tumor size was assessed regularly by caliper measurement. Tumor volume was calculated using the formula: (length × width^2^)/2. In the overall survival experiments, mice were sacrificed by cervical dislocation in the case of a tumor length > 20 mm or tumor ulceration.

### 4.12. Anticancer activity experiments in A2780/cis xenografts

The experiment was performed by Crown Bioscience using established protocols, as described below. A2780/cis cancer cells (1 x 10^6^ in 0.1 ml of phosphate-buffered saline with matrigel) were injected in serum-free medium subcutaneously into the right flank of female Balb/c nude mice. Therapy was started when tumor nodules were 100 mm^3^. Animals were treated i.v. with 100 mg/kg Albuplatin (dissolved in 0.9% NaCl) or 80 mg/kg carboplatin dissolved in 5% glucose. Animals were controlled for distress development every day and tumor size was assessed regularly by caliper measurement. Tumor volume was calculated using the formula: (length × width^2^)/2. In the overall survival experiments, mice were sacrificed by cervical dislocation in the case the individual tumor volume exceeding 3000 mm^3^, tumor ulceration or loss of body weight >20%.

### 4.13. Statistics

Results were analyzed and illustrated and statistical analyses performed (as indicated in the Figure legends) with GraphPad Prism (GraphPad Software version 8, San Diego, CA). Serum and tissue pharmacokinetics of Albuplatin were assessed using noncompartmental analysis and compartimental analysis using Phoenix WinNonLin 6.4.

## Author Contributions

Conceptualization, H.S., C.K. P.H. methodology, H.S., A.R., I.M., A.S., B.A., M.G., P.F., M.D., M.S. J.M., A.K., R.W., N.S., P.H., validation, I.M., G.K, N.S. C.K. formal analysis, H.S., I.M, R.W., P.H investigation, H.S., A.R., I.M., A.S., B.A., M.G., P.F., M.D., M.S. J.M., A.K., R.W., N.S., P.H, resources, B.K.K., W.B, C.K., P.H. data curation, H.S., N.S., C.K., P.H..; writing – original draft preparation, H.S., I.M., C.K., P.H. writing – review and editing, all authors; visualization, H.S., A.R, C.K., P.H. supervision, G.K., C.K., N.S., P.H. funding acquisition, G.K., W.B., C.K., P.H. All authors have read and agreed to the published version of the manuscript.

## Data Availability Statement

The data that support the findings of this study are available from the corresponding author upon reasonable request.

## Acknowledgements

We thank Andreas Schweikert and Julia Zolles for some of the (SEC)-ICP-MS measurements as well as Gerhard Zeitler (financed by the Obermann-Mahlke Stiftung) for devoted animal care and support with sample digestion for ICP-MS analysis. We are deeply grateful to Claudia Kuntner and Xenida Hudec for their skillful technical assistance. We thank Gerald Timelthaler and Dominik Kirchhofer for the competent help with imaging acquisition and analysis.

Albuplatin harnesses endogenous albumin for tumor-directed delivery of a carboplatin-releasing platinum(IV) prodrug. It combines high reductive stability with efficient albumin binding and preferential early tumor accumulation. Treatment induces complete remissions in a murine tumor model and sustained growth control in human xenografts, including platinum-resistant tumors, highlighting its potential for further development.

## Funding

This research was funded in whole or in part by the FWF (Austrian Science Fund) grants: DOI 10.55776/FG3 (to GK, WB, CK, PH), DOI 10.55776/ESP582 (to BA), DOI 10.55776/PAT4755825 (to GK, CK, PH), DOI 10.55776/DOC59 (to PH), DOI 10.55776/P37111 (to CK, PH) and FFG (Austrian Research Promotion Agency) grant 35809231. For open access purposes, the author has applied a CC BY public copyright license to any author accepted manuscript version arising from this submission.

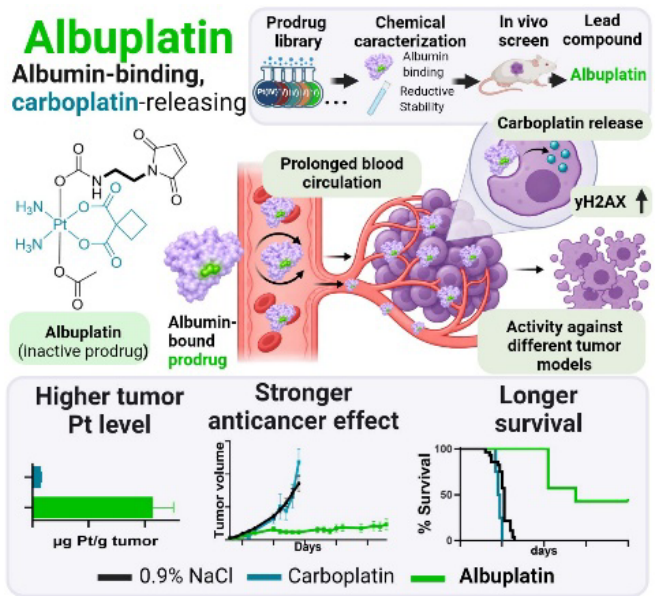

## References

(1) Sung, H.; Filho, A. M.; Laversanne, M.; Ferlay, J.; Siegel, R. L.; Soerjomataram, I.; Jemal, A.; Bray, F. Global cancer statistics 2024: GLOBOCAN estimates of incidence and mortality worldwide for 34 cancers in 186 countries. CA Cancer J Clin 2026, 76 (4), e70090. DOI: 10.3322/caac.70090.

(2) Yusoh, N. A.; Ahmad, H.; Vallis, K. A.; Gill, M. R. Advances in platinum-based cancer therapy: overcoming platinum resistance through rational combinatorial strategies. Med Oncol 2025, 42 (7), 262. DOI: 10.1007/s12032-025-02812-3 From NLM.

(3) Yu, C.; Wang, Z.; Sun, Z.; Zhang, L.; Zhang, W.; Xu, Y.; Zhang, J. J. Platinum-Based Combination Therapy: Molecular Rationale, Current Clinical Uses, and Future Perspectives. J Med Chem 2020, 63 (22), 13397–13412. DOI: 10.1021/acs.jmedchem.0c00950 From NLM.

(4) Wang, Y.; Minden, A. Current Molecular Combination Therapies Used for the Treatment of Breast Cancer. Int J Mol Sci 2022, 23 (19). DOI: 10.3390/ijms231911046.

(5) Hellmann, M. D.; Paz-Ares, L.; Caro, R. B.; Zurawski, B.; Kim, S. W.; Costa, E. C.; Park, K.; Alexandru, A.; Lupinacci, L.; Jimenez, E. D.;, et al. Nivolumab plus Ipilimumab in Advanced Non-Small-Cell Lung Cancer. New Engl J Med 2019, 381 (21), 2020–2031. DOI: 10.1056/NEJMoa1910231.

(6) Reck, M.; Ciuleanu, T. E.; Cobo, M.; Schenker, M.; Zurawski, B.; Menezes, J.; Richardet, E.; Bennouna, J.; Felip, E.; Juan-Vidal, O.;, et al. First-line nivolumab plus ipilimumab with two cycles of chemotherapy versus chemotherapy alone (four cycles) in advanced non-small-cell lung cancer: CheckMate 9LA 2-year update. ESMO Open 2021, 6 (5), 100273. DOI: 10.1016/j.esmoop.2021.100273.

(7) Akinboro, O.; Drezner, N.; Amatya, A.; Runyan, J.; Fourie-Zirkelbach, J.; Zhao, M.; Bi, Y.; Korsah, K.; Mixter, B.; Tang, S.;, et al. US Food and Drug Administration Approval Summary: Nivolumab Plus Platinum-Doublet Chemotherapy for the Neoadjuvant Treatment of Patients With Resectable Non-Small-Cell Lung Cancer. J Clin Oncol 2023, 41 (17), 3249–3259. DOI: 10.1200/JCO.22.02509.

(8) Janne, P. A.; Planchard, D.; Kobayashi, K.; Yang, J. C.; Liu, Y.; Valdiviezo, N.; Kim, T. M.; Jiang, L.; Kagamu, H.; Yanagitani, N.;, et al. Survival with Osimertinib plus Chemotherapy in EGFR-Mutated Advanced NSCLC. N Engl J Med 2026, 394 (1), 27–38. DOI: 10.1056/NEJMoa2510308.

(9) Valente, A.; Podolski-Renic, A.; Poetsch, I.; Filipovic, N.; Lopez, O.; Turel, I.; Heffeter, P. Metal-and metalloid-based compounds to target and reverse cancer multidrug resistance. Drug Resist Updat 2021, 58, 100778. DOI: 10.1016/j.drup.2021.100778.

(10) Oun, R.; Moussa, Y. E.; Wheate, N. J. The side effects of platinum-based chemotherapy drugs: a review for chemists. Dalton Trans 2018, 47 (19), 6645–6653. DOI: 10.1039/c8dt00838h From NLM Medline.

(11) Noh, K.; Jung, E.; Kim, J. Y.; Kim, E.; Kim, S.; Yoo, W. Drug delivery systems: current applications and future directions. Signal Transduct Target Ther 2026, 11 (1). DOI: 10.1038/s41392-026-03086-5 From NLM.

(12) Tao, H. Y.; Wang, R. Q.; Sheng, W. J.; Zhen, Y. S. The development of human serum albumin-based drugs and relevant fusion proteins for cancer therapy. Int J Biol Macromol 2021, 187, 24–34. DOI: 10.1016/j.ijbiomac.2021.07.080.

(13) Mitchell, M. J.; Billingsley, M. M.; Haley, R. M.; Wechsler, M. E.; Peppas, N. A.; Langer, R. Engineering precision nanoparticles for drug delivery. Nat Rev Drug Discov 2021, 20 (2), 101–124. DOI: 10.1038/s41573-020-0090-8 From NLM.

(14) Howard, K. A. Albumin: the next-generation delivery technology. Ther Deliv 2015, 6 (3), 265–268. DOI: 10.4155/tde.14.124.

(15) Merlot, A. M.; Kalinowski, D. S.; Richardson, D. R. Unraveling the mysteries of serum albumin-more than just a serum protein. Front Physiol 2014, 5, 299. DOI: 10.3389/fphys.2014.00299.

(16) Ashraf, S.; Qaiser, H.; Tariq, S.; Khalid, A.; Makeen, H. A.; Alhazmi, H. A.; Ul-Haq, Z. Unraveling the versatility of human serum albumin - A comprehensive review of its biological significance and therapeutic potential. Curr Res Struct Biol 2023, 6, 100114. DOI: 10.1016/j.crstbi.2023.100114 From NLM.

(17) Matsumura, Y.; Maeda, H. A new concept for macromolecular therapeutics in cancer chemotherapy: mechanism of tumoritropic accumulation of proteins and the antitumor agent smancs. Cancer Res 1986, 46 (12 Pt 1), 6387–6392. From NLM.

(18) Hoogenboezem, E. N.; Duvall, C. L. Harnessing albumin as a carrier for cancer therapies. Adv Drug Deliv Rev 2018, 130, 73–89. DOI: 10.1016/j.addr.2018.07.011 From NLM.

(19) Finicle, B. T.; Jayashankar, V.; Edinger, A. L. Nutrient scavenging in cancer. Nat Rev Cancer 2018, 18 (10), 619–633. DOI: 10.1038/s41568-018-0048-x.

(20) Commisso, C.; Davidson, S. M.; Soydaner-Azeloglu, R. G.; Parker, S. J.; Kamphorst, J. J.; Hackett, S.; Grabocka, E.; Nofal, M.; Drebin, J. A.; Thompson, C. B.;, et al. Macropinocytosis of protein is an amino acid supply route in Ras-transformed cells. Nature 2013, 497 (7451), 633–637. DOI: 10.1038/nature12138.

(21) Davidson, S. M.; Jonas, O.; Keibler, M. A.; Hou, H. W.; Luengo, A.; Mayers, J. R.; Wyckoff, J.; Del Rosario, A. M.; Whitman, M.; Chin, C. R.;, et al. Direct evidence for cancer-cell-autonomous extracellular protein catabolism in pancreatic tumors. Nature medicine 2017, 23 (2), 235–241. DOI: 10.1038/nm.4256.

(22) Danhier, F. To exploit the tumor microenvironment: Since the EPR effect fails in the clinic, what is the future of nanomedicine? J Control Release 2016, 244 (Pt A), 108–121. DOI: 10.1016/j.jconrel.2016.11.015 From NLM Medline.

(23) Ullah, A.; Shin, G.; Lim, S. I. Human serum albumin binders: A piggyback ride for long-acting therapeutics. Drug Discov Today 2023, 28 (10), 103738. DOI: 10.1016/j.drudis.2023.103738 From NLM Medline.

(24) Socinski, M. A.; Bondarenko, I.; Karaseva, N. A.; Makhson, A. M.; Vynnychenko, I.; Okamoto, I.; Hon, J. K.; Hirsh, V.; Bhar, P.; Zhang, H.;, et al. Weekly nab-paclitaxel in combination with carboplatin versus solvent-based paclitaxel plus carboplatin as first-line therapy in patients with advanced non-small-cell lung cancer: final results of a phase III trial. J Clin Oncol 2012, 30 (17), 2055–2062. DOI: 10.1200/jco.2011.39.5848 From NLM.

(25) Gradishar, W. J.; Tjulandin, S.; Davidson, N.; Shaw, H.; Desai, N.; Bhar, P.; Hawkins, M.; O’Shaughnessy, J. Phase III trial of nanoparticle albumin-bound paclitaxel compared with polyethylated castor oil-based paclitaxel in women with breast cancer. J Clin Oncol 2005, 23 (31), 7794–7803. DOI: 10.1200/jco.2005.04.937 From NLM.

(26) Evtushenko, A. S.; Torres, B. L.; Fruk, L. Protein-based nanocarriers in the management of hard-to-treat solid tumours. Adv Drug Deliver Rev 2026, 233. DOI: ARTN 115842 10.1016/j.addr.2026.115842.

(27) Von Hoff, D. D.; Ervin, T.; Arena, F. P.; Chiorean, E. G.; Infante, J.; Moore, M.; Seay, T.; Tjulandin, S. A.; Ma, W. W.; Saleh, M. N.;, et al. Increased survival in pancreatic cancer with nab-paclitaxel plus gemcitabine. N Engl J Med 2013, 369 (18), 1691–1703. DOI: 10.1056/NEJMoa1304369 From NLM.

(28) Kratz, F.; Warnecke, A.; Scheuermann, K.; Stockmar, C.; Schwab, J.; Lazar, P.; Drückes, P.; Esser, N.; Drevs, J.; Rognan, D.;, et al. Probing the cysteine-34 position of endogenous serum albumin with thiol-binding doxorubicin derivatives. Improved efficacy of an acid-sensitive doxorubicin derivative with specific albumin-binding properties compared to that of the parent compound. J Med Chem 2002, 45 (25), 5523–5533. DOI: 10.1021/jm020276c From NLM.

(29) Cranmer, L. D. Spotlight on aldoxorubicin (INNO-206) and its potential in the treatment of soft tissue sarcomas: evidence to date. Onco Targets Ther 2019, 12, 2047–2062. DOI: 10.2147/OTT.S145539.

(30) Pichler, V.; Mayr, J.; Heffeter, P.; Dömötör, O.; Enyedy, É. A.; Hermann, G.; Groza, D.; Köllensperger, G.; Galanksi, M.; Berger, W. Maleimide-functionalised platinum (IV) complexes as a synthetic platform for targeted drug delivery. Chemical Communications 2013, 49 (22), 2249–2251.

(31) Mayr, J.; Heffeter, P.; Groza, D.; Galvez, L.; Koellensperger, G.; Roller, A.; Alte, B.; Haider, M.; Berger, W.; Kowol, C. R. An albumin-based tumor-targeted oxaliplatin prodrug with distinctly improved anticancer activity in vivo. Chemical Science 2017, 8 (3), 2241–2250.

(32) Schueffl, H.; Theiner, S.; Hermann, G.; Mayr, J.; Fronik, P.; Groza, D.; van Schonhooven, S.; Galvez, L.; Sommerfeld, N. S.; Schintlmeister, A.;, et al. Albumin-targeting of an oxaliplatin-releasing platinum(iv) prodrug results in pronounced anticancer activity due to endocytotic drug uptake in vivo. Chem Sci 2021, 12 (38), 12587–12599. DOI: 10.1039/d1sc03311e.

(33) Abramkin, S. A.; Jungwirth, U.; Valiahdi, S. M.; Dworak, C.; Habala, L.; Meelich, K.; Berger, W.; Jakupec, M. A.; Hartinger, C. G.; Nazarov, A. A. {(1 R, 2 R, 4 R)-4-methyl-1, 2-cyclohexanediamine} oxalatoplatinum (II): a novel enantiomerically pure oxaliplatin derivative showing improved anticancer activity in vivo. Journal of medicinal chemistry 2010, 53 (20), 7356–7364.

(34) Ravera, M.; Gabano, E.; Pelosi, G.; Fregonese, F.; Tinello, S.; Osella, D. A new entry to asymmetric platinum (IV) complexes via oxidative chlorination. Inorganic chemistry 2014, 53 (17), 9326–9335.

(35) Reithofer, M. R.; Valiahdi, S. M.; Jakupec, M. A.; Arion, V. B.; Egger, A.; Galanski, M. S.; Keppler, B. K. Novel di-and tetracarboxylatoplatinum (IV) complexes. Synthesis, characterization, cytotoxic activity, and DNA platination. Journal of medicinal chemistry 2007, 50 (26), 6692–6699.

(36) Fronik, P.; Poetsch, I.; Kastner, A.; Mendrina, T.; Hager, S.; Hohenwallner, K.; Schueffl, H.; Herndler-Brandstetter, D.; Koellensperger, G.; Rampler, E. Structure–activity relationships of triple-action platinum (IV) Prodrugs with albumin-binding properties and immunomodulating ligands. Journal of Medicinal Chemistry 2021, 64 (16), 12132–12151.

(37) Cheronis, J. C.; Whalley, E. T.; Nguyen, K. T.; Eubanks, S. R.; Allen, L. G.; Duggan, M. J.; Loy, S. D.; Bonham, K. A.; Blodgett, J. K. A new class of bradykinin antagonists: synthesis and in vitro activity of bissuccinimidoalkane peptide dimers. Journal of medicinal chemistry 1992, 35 (9), 1563–1572.

(38) Wexselblatt, E.; Gibson, D. What do we know about the reduction of Pt (IV) pro-drugs? Journal of inorganic biochemistry 2012, 117, 220–229.

(39) Carr, J. L.; Tingle, M. D.; McKeage, M. J. Satraplatin activation by haemoglobin, cytochrome C and liver microsomes in vitro. Cancer chemotherapy and pharmacology 2006, 57, 483–490.

(40) Lasorsa, A.; Stuchlíková, O.; Brabec, V.; Natile, G.; Arnesano, F. Activation of platinum (IV) prodrugs by cytochrome c and characterization of the protein binding sites. Molecular pharmaceutics 2016, 13 (9), 3216–3223.

(41) Kastner, A.; Mendrina, T.; Babu, T.; Karmakar, S.; Poetsch, I.; Berger, W.; Keppler, B. K.; Gibson, D.; Heffeter, P.; Kowol, C. R. Stepwise optimization of tumor-targeted dual-action platinum(iv)-gemcitabine prodrugs. Inorg Chem Front 2024, 11 (2), 534–548. DOI: 10.1039/d3qi02032k.

(42) Chen, S.; Yao, H.; Zhou, Q.; Tse, M. K.; Gunawan, Y. F.; Zhu, G. Stability, Reduction, and Cytotoxicity of Platinum(IV) Anticancer Prodrugs Bearing Carbamate Axial Ligands: Comparison with Their Carboxylate Analogues. Inorg Chem 2020, 59 (16), 11676–11687. DOI: 10.1021/acs.inorgchem.0c01541 From NLM.

(43) Kratz, F. Albumin as a drug carrier: design of prodrugs, drug conjugates and nanoparticles. Journal of controlled release 2008, 132 (3), 171–183.

(44) Sommerfeld, N. S.; Strohhofer, D.; Cseh, K.; Theiner, S.; Jakupec, M. A.; Koellensperger, G.; Galanski, M. S.; Keppler, B. K. Platinum (IV) complexes featuring axial Michael acceptor ligands–synthesis, characterization, and cytotoxicity. European Journal of Inorganic Chemistry 2017, 2017 (34), 4049–4054.

(45) Escribano, E.; Font-Bardia, M.; Calvet, T.; Lorenzo, J.; Gamez, P.; Moreno, V. DNA binding studies of a series of -[Pt(Am) X] complexes (Am = inert amine, X = labile carboxylato ligand). Inorg Chim Acta 2013, 394, 65–76. DOI: 10.1016/j.ica.2012.07.018.

(46) Buss, I.; Kalayda, G. V.; Lindauer, A.; Reithofer, M. R.; Galanski, M. S.; Keppler, B. K.; Jaehde, U. Effect of reactivity on cellular accumulation and cytotoxicity of oxaliplatin analogues. J Biol Inorg Chem 2012, 17 (5), 699–708. DOI: 10.1007/s00775-012-0889-9.

(47) Larsson, A.; Hansson, L. O. Plasma protein fractions in healthy blood donors quantitated by an automated multicapillary electrophoresis system. J Chromatogr Sci 2006, 44 (8), 479–483. DOI: DOI 10.1093/chromsci/44.8.479.

(48) Kai, M. P.; Keeler, A. W.; Perry, J. L.; Reuter, K. G.; Luft, J. C.; O’Neal, S. K.; Zamboni, W. C.; DeSimone, J. M. Evaluation of drug loading, pharmacokinetic behavior, and toxicity of a cisplatin-containing hydrogel nanoparticle. J Control Release 2015, 204, 70–77. DOI: 10.1016/j.jconrel.2015.03.001 From NLM Medline.

(49) Heffeter, P.; Jungwirth, U.; Jakupec, M.; Hartinger, C.; Galanski, M.; Elbling, L.; Micksche, M.; Keppler, B.; Berger, W. Resistance against novel anticancer metal compounds: differences and similarities. Drug Resist Updat 2008, 11 (1-2), 1–16.

(50) Peng, H.; Jin, H.; Zhuo, H.; Huang, H. Enhanced antitumor efficacy of cisplatin for treating ovarian cancer in vitro and in vivo via transferrin binding. Oncotarget 2017, 8 (28), 45597–45611. DOI: 10.18632/oncotarget.17316.

(51) Tortorella, S.; Karagiannis, T. C. Transferrin receptor-mediated endocytosis: a useful target for cancer therapy. J Membr Biol 2014, 247 (4), 291–307. DOI: 10.1007/s00232-014-9637-0.

(52) Stukan, I.; Zuk, A.; Pukacka, K.; Mierzejewska, J.; Pawlowski, J.; Kowalski, B.; Dabkowska, M. Wolf in Sheep’s Clothing: Taming Cancer’s Resistance with Human Serum Albumin? Int J Nanomed 2025, 20, 3493–3525. DOI: 10.2147/Ijn.S500997.

(53) Vajs, J.; Steiner, I.; Brozovic, A.; Pevec, A.; Ambriovic-Ristov, A.; Matkovic, M.; Piantanida, I.; Urankar, D.; Osmak, M.; Kosmrlj, J. The 1,3-diaryltriazenido(p-cymene)ruthenium(II) complexes with a high in vitro anticancer activity. J Inorg Biochem 2015, 153, 42–48. DOI: 10.1016/j.jinorgbio.2015.09.005.

(54) Chamberlain, F. E.; Jones, R. L.; Chawla, S. P. Aldoxorubicin in soft tissue sarcomas. Future oncology 2019, 15 (13), 1429–1435. DOI: 10.2217/fon-2018-0922.

(55) Yardley, D. A. nab-Paclitaxel mechanisms of action and delivery. J Control Release 2013, 170 (3), 365–372. DOI: 10.1016/j.jconrel.2013.05.041 From NLM Medline.

(56) Cho, H.; Jeon, S. I.; Ahn, C. H.; Shim, M. K.; Kim, K. Emerging Albumin-Binding Anticancer Drugs for Tumor-Targeted Drug Delivery: Current Understandings and Clinical Translation. Pharmaceutics 2022, 14 (4). DOI: 10.3390/pharmaceutics14040728 From NLM PubMed-not-MEDLINE.

(57) Calvert, A. H.; Newell, D. R.; Gumbrell, L. A.; O’Reilly, S.; Burnell, M.; Boxall, F. E.; Siddik, Z. H.; Judson, I. R.; Gore, M. E.; Wiltshaw, E. Carboplatin dosage: prospective evaluation of a simple formula based on renal function. J Clin Oncol 1989, 7 (11), 1748–1756. DOI: 10.1200/JCO.1989.7.11.1748 From NLM Medline.

(58) Russo, M.; Chen, M.; Mariella, E.; Peng, H.; Rehman, S. K.; Sancho, E.; Sogari, A.; Toh, T. S.; Balaban, N. Q.; Batlle, E.;, et al. Cancer drug-tolerant persister cells: from biological questions to clinical opportunities. Nat Rev Cancer 2024, 24 (10), 694–717. DOI: 10.1038/s41568-024-00737-z From NLM Medline.

(59) Feng, T.; Xie, F.; Lee, L. M. Y.; Lin, Z.; Tu, Y.; Lyu, Y.; Yu, P.; Wu, J.; Chen, B.; Zhang, G.;, et al. Cellular senescence in cancer: from mechanism paradoxes to precision therapeutics. Mol Cancer 2025, 24 (1), 213. DOI: 10.1186/s12943-025-02419-2 From NLM Medline.

(60) Dhara, S. A rapid method for the synthesis of cis-[Pt (NH3) 2Cl2]. Indian J Chem 1970, 8 (1), 193–194.

(61) Rochon, F. D.; Gruia, L. M. Synthesis and characterization of Pt (II) complexes with amine and carboxylato ligands. Crystal structure of (1, 1-cyclobutanedicarboxylato) di (ethylamine) platinum (II)· H2O. Inorg Chim Acta 2000, 306 (2), 193–204.

(62) Kidani, Y.; Inagaki, K.; Iigo, M.; Hoshi, A.; Kuretani, K. Antitumor activity of 1, 2-diaminocyclohexaneplatinum complexes against Sarcoma-180 ascites form. Journal of medicinal chemistry 1978, 21 (12), 1315–1318.

(63) Lee, Y.-a.; Myung jung, S.; Won kang, S.; Jung, O.-s. Hydrogen peroxide oxidation of di (hydroxo) platinum (II) species in carboxylic acids. Transition metal chemistry 2004, 29, 710–713.

