## Supplemental material for "Albuplatin, a novel albumin-targeted prodrug of carboplatin, with exceptional anticancer activity against drug-resistant cancer"

^§^ shared last author position

**Suppl. Table S1**. Therapy schemes of the investigated drugs

| Drug | Applied drug dose | Solvent | Equimolar to |
| --- | --- | --- | --- |
| Oxaliplatin | 9 mg/kg | 5% glucose |  |
| Carboplatin low dose | 12 mg/kg | 5% glucose |  |
| Carboplatin median dose | 24 mg/kg | 5% glucose |  |
| Carboplatin high dose | 60 mg/kg | 5% glucose |  |
| **Ox-OMe-C_2_-Mal** | 14.3 mg/kg | 10% PG in 0.9%NaCl | 9 mg/kg oxaliplatin |
| **Ox-OAc-C_2_-Mal** | 14.9 mg/kg | 0.9% NaCl | 9 mg/kg oxaliplatin |
| **MeOx-OAc-C_2_-Mal** | 14.4 mg/kg. | 0.9% NaCl | 9 mg/kg oxaliplatin |
| **BTP-114; Cis-OAc-C_5_-Mal** | 8.5 mg/kg. | 0.9% NaCl | 3 mg/kg cisplatin |
| **Ox-OAc-C_3_-MalEs** | 14.9 mg/kg | 0.9% NaCl | 9 mg/kg oxaliplatin |
| **Ox-OAc-C_2_-C=CH_2_** | 14.9 mg/kg | 0.9% NaCl | 9 mg/kg oxaliplatin |
| **Albuplatin; Carbo-OAc-C_2_-Mal** | 20.4 mg/kg | 0.9% NaCl | 12 mg/kg carboplatin |
| **MeOx-OAc-C_5_-Mal** | 15.9 mg/kg | 0.9% NaCl | 9 mg/kg oxaliplatin |
| **Carbo-OAc-C_5_-Mal** | 21.5 mg/kg | 0.9% NaCl | 12 mg/kg carboplatin |
| **Carbo-OAc-C_7_-Mal** | 22.4 mg/kg | 0.9% NaCl | 12 mg/kg carboplatin |
| **COx- OAc-C_2_-Mal** | 16.1 mg/kg | 0.9% NaCl | 9 mg/kg oxaliplatin |
| **COx-OAc-C_5_-Mal** | 16.9 mg/kg | 0.9% NaCl | 9 mg/kg oxaliplatin |

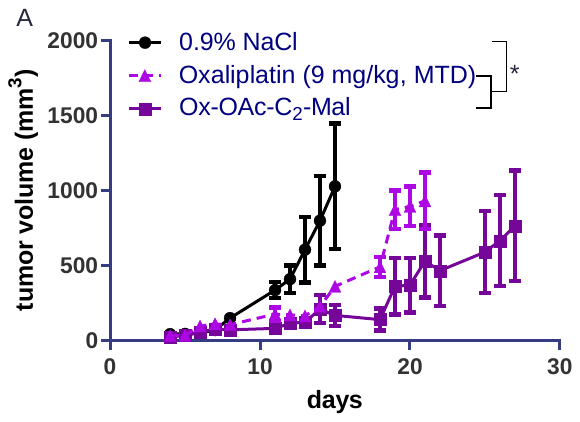

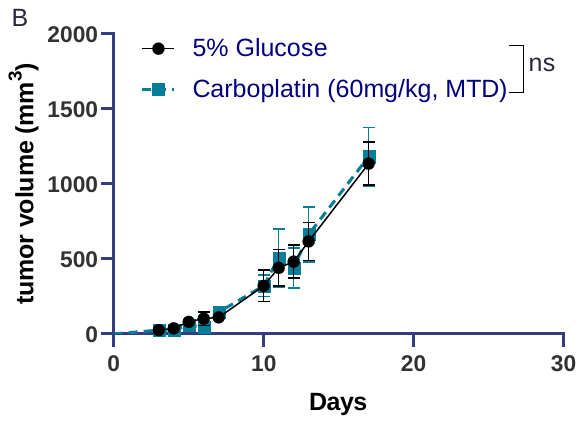

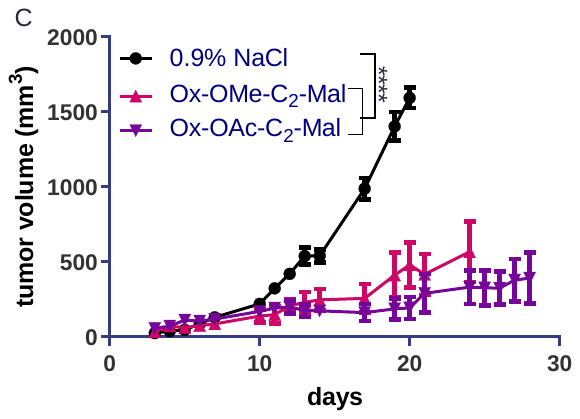

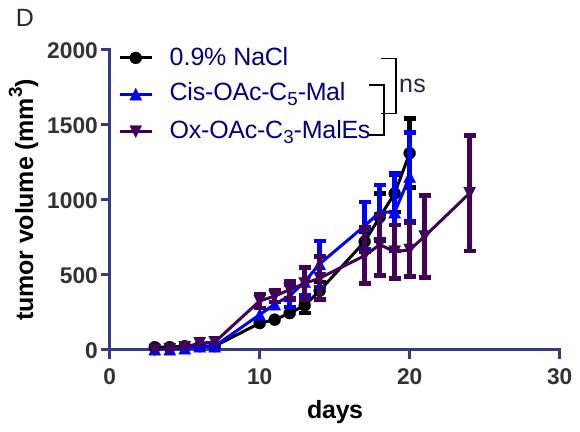

**Suppl. Figure S1**. *In vivo* anticancer activity of the indicated drugs against CT26 allografts. CT-26 cells were injected subcutaneously into the right flank of male BALB/c mice. Beginning with day 4, when the tumors were palpable, the mice were treated twice a week (Monday and Thursday) for two weeks i.v. with concentrations indicated in Table S1 (each experimental group contained four animals). Tumor volumes were calculated as described in the experimental part. Data are means ± SEM. The graphs show the individual experiments, which were performed in course of the compound library screen. Tumor volume trajectories were compared between treatment groups using a 2-way ANOVA, restricted to the period during which all animals were alive (**** p< 0.0001, * p< 0.05 and ns = not significant).

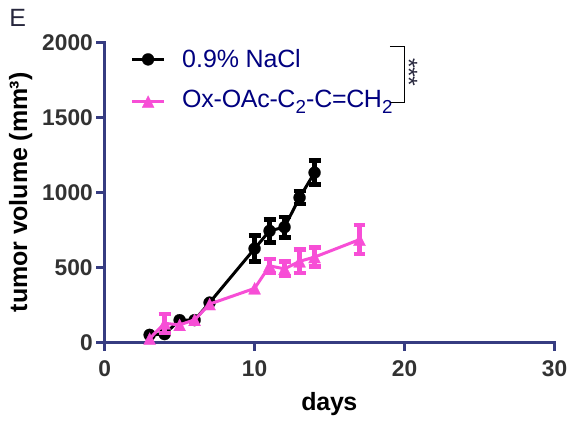

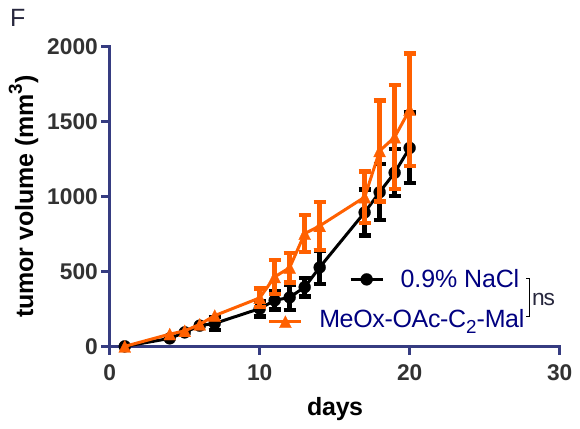

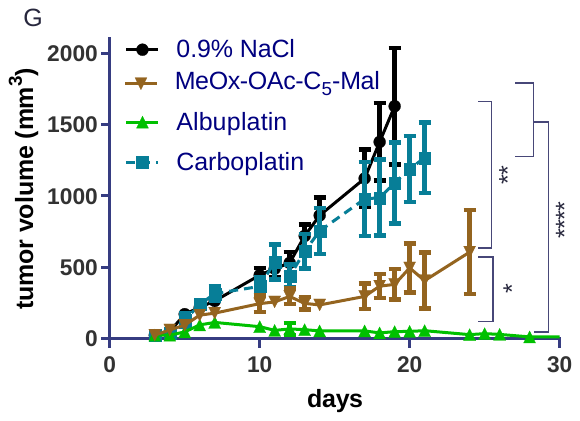

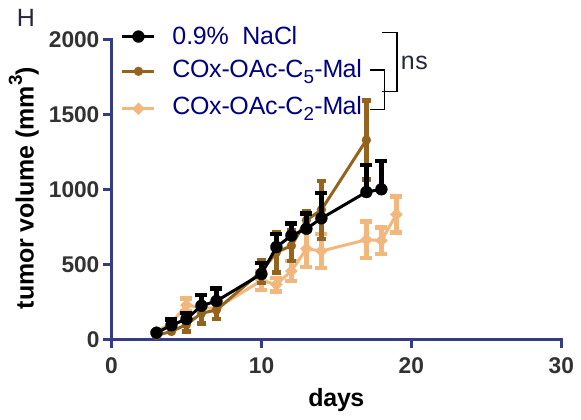

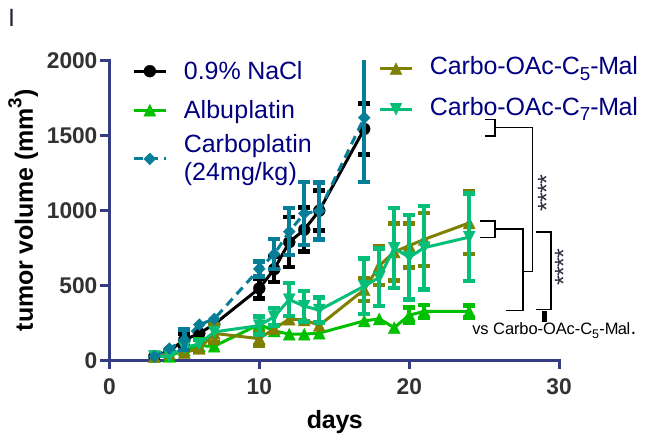

**Suppl. Figure S1 (continued)**. *In vivo* anticancer activity of the indicated drugs against CT26 allografts. CT-26 cells were injected subcutaneously into the right flank of male BALB/c mice. Beginning with day 4, when the tumors were palpable, the mice were treated twice a week (Monday and Thursday) for two weeks i.v. with concentrations indicated in Table S1 (each experimental group contained four animals). Tumor volumes were calculated as described in the experimental part. Data are means ± SEM. The graphs show the individual experiments, which were performed in course of the compound library screen. Tumor volume trajectories were compared between treatment groups using a 2-way ANOVA, restricted to the period during which all animals were alive (**** p< 0.0001, *** p< 0.001, ** p< 0.01, * p< 0.05 and ns = not significant).

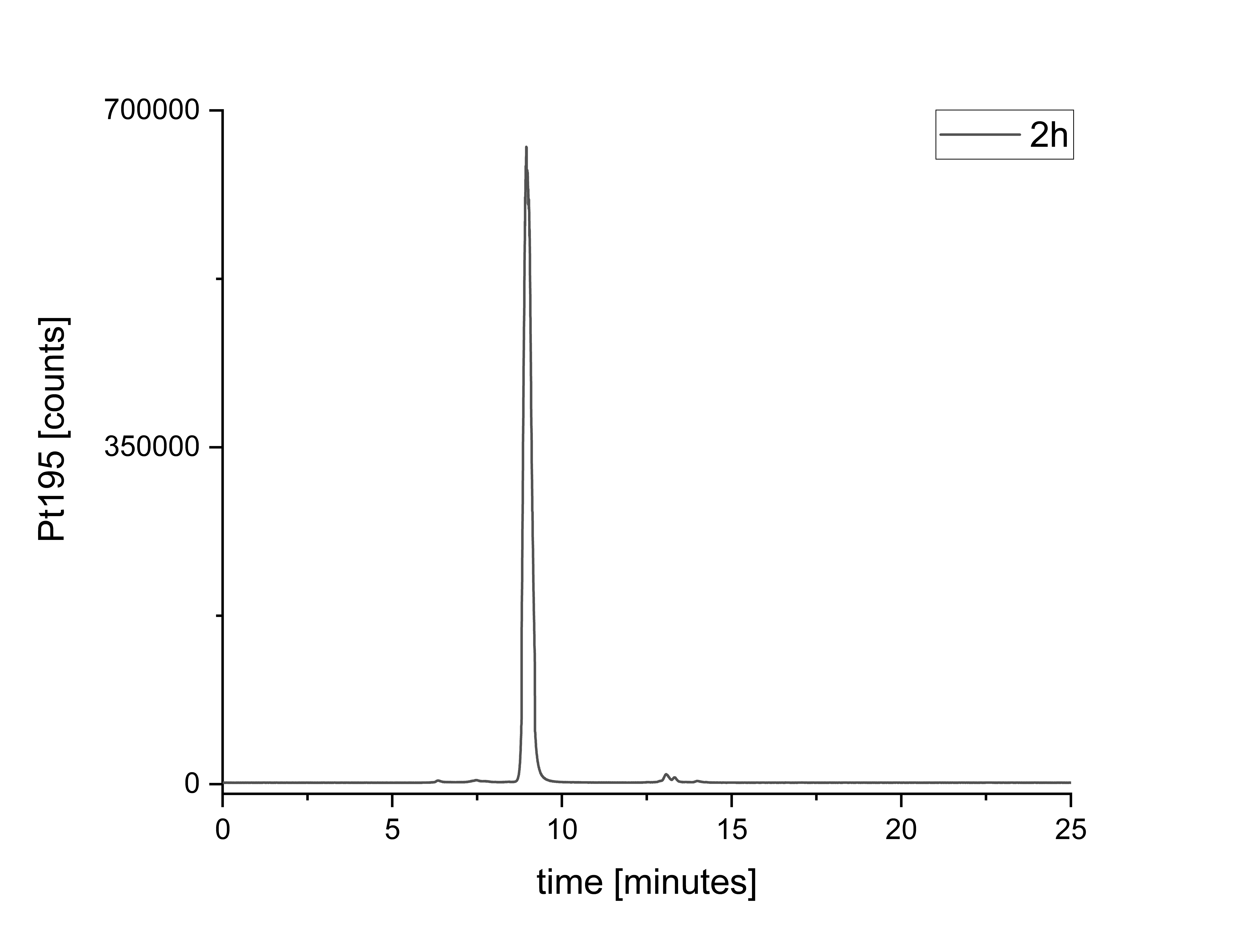

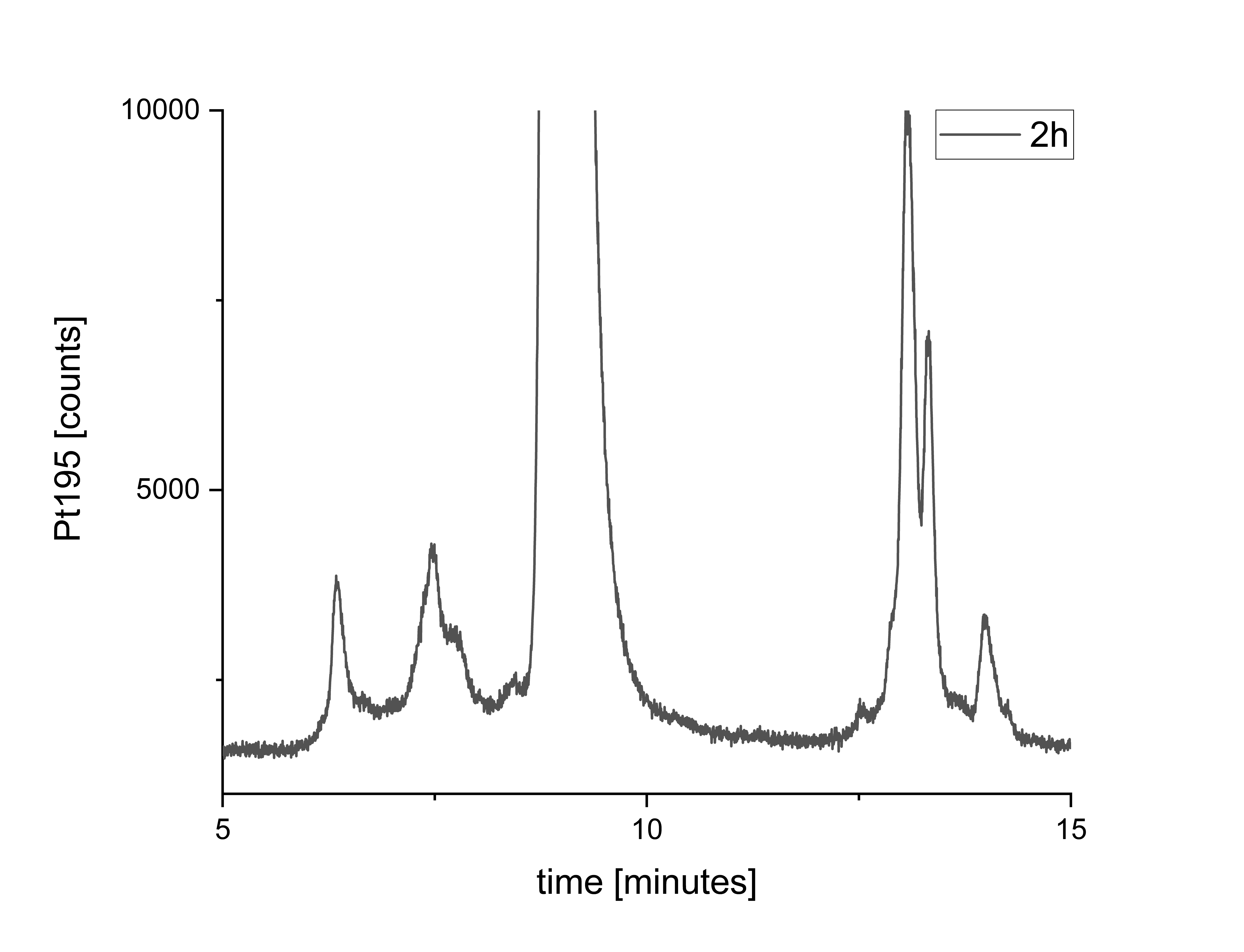

**Suppl. Figure S2.** Top: Platinum traces of SEC-ICP-MS measurements of 100 µM **Albuplatin** in human plasma after 2 h. Bottom: Zoom of the platinum trace.

**Suppl. Table S2.** Pharmacokinetic parameters for total platinum levels following a single i.v. MTD dose of **Albuplatin** and carboplatin in healthy Balb/c nude mice

|  | Carboplatin (80 mg/kg) | Albuplatin (100 mg/kg) |
| --- | --- | --- |
| C0 (ng/mL) | 74000 | 114000 |
| C_last_ (ng/mL) | 1.92 | 508 |
| AUC_last_ (h*ng/mL) | 80700 | 3660000 |
| AUC_last_/Dose (h*ng/mL)/(mg/kg) | 1010 | 36600 |
| AUC_inf_ (h*ng/mL) | 80800 | 3690000 |
| AUC_inf_/Dose (h*ng/mL)/(mg/kg) | 1010 | 36900 |
| AUC% extrapolated | 0.157 | 1.01 |
| T_1/2_ (h) | 45.7 | 51.1 |

AUC_last_ corresponds to AUC0–336h

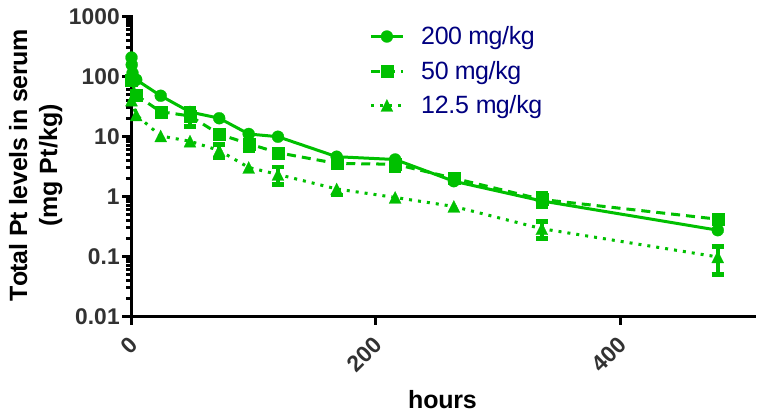

**Suppl. Figure S3.** Total platinum levels in healthy Balb/c mice after single dose **Albuplatin** treatment. Mean (± SD) serum concentration profiles of total platinum levels measured by ICP-MS after single i.v. administration of the indicated **Albuplatin** doses.

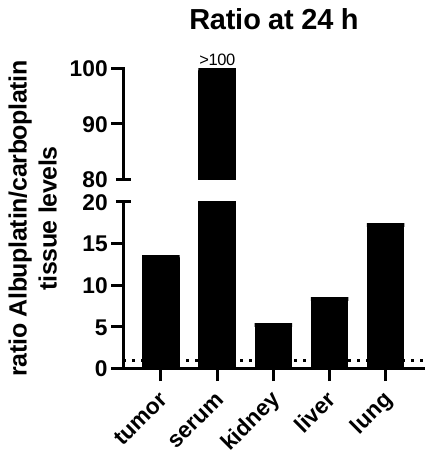

**Suppl. Figure S4.** Ratio between **Albuplatin** and carboplatin platinum tissue distribution in CT26-bearing mice 24 h after injection of a single equimolar dose i.v..

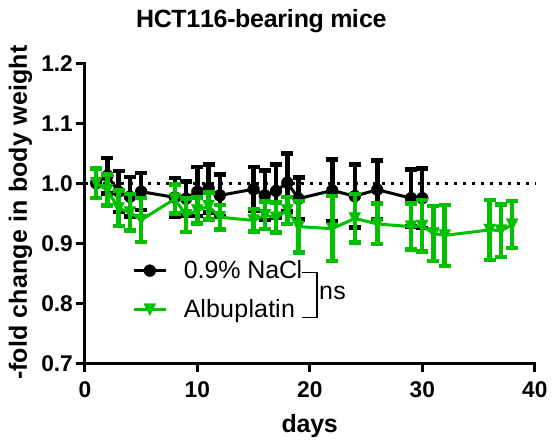

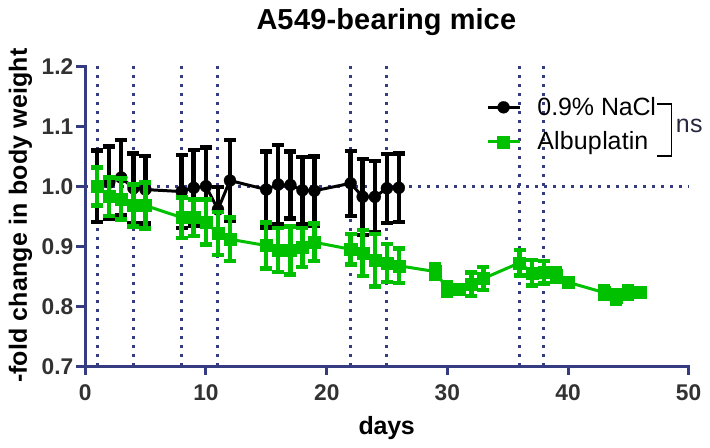

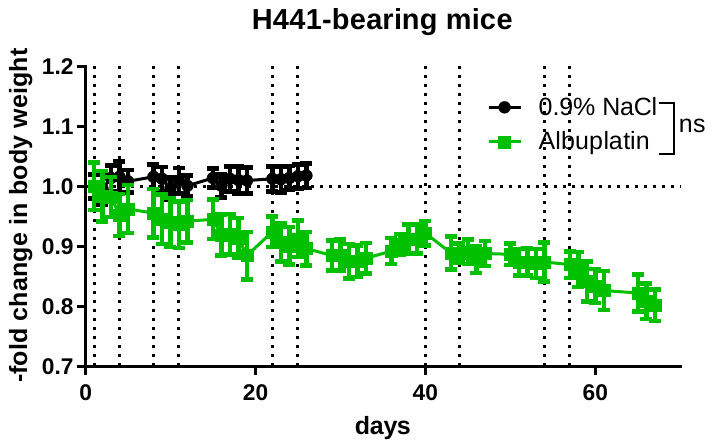

**Suppl. Figure S5.** Body weight during **Albuplatin** treatment. The indicated tumor cells were injected subcutaneously into the right flank of male C.B.-17^scid/scid^ mice. When measurable tumors were formed, animals were treated with 20.4 mg/kg **Albuplatin** dissolved in 0.9% NaCl i.v.. Solvent control animals received 0.9% NaCl (i.v.). A) In HCT116 tumors **Albuplatin** was applied 4 times (on day 1, 4, 8 and 11). B) in A549-bearing mice **Albuplatin** was applied 8 times (on day 1, 3, 8, 11, 22, 25, 36, and 39) C) In H441-bearing animals **Albuplatin** was applied 10 times (on day 1, 3, 8, 11, 22, 25, 40, 44, 54 and 57). Data is given as mean ± SEM. Body weight trajectories were compared between the two treatment groups using a 2-way ANOVA, restricted to the period during which all animals were alive. ns = not significant

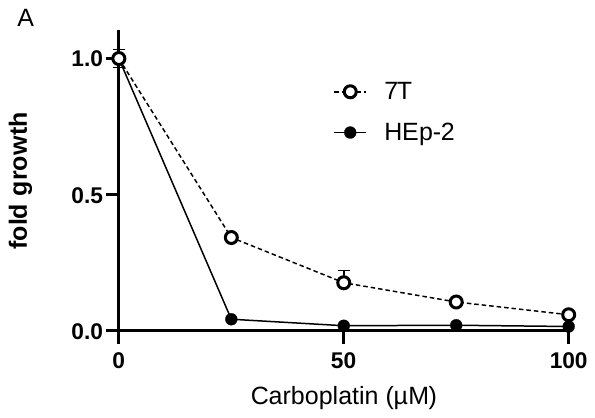

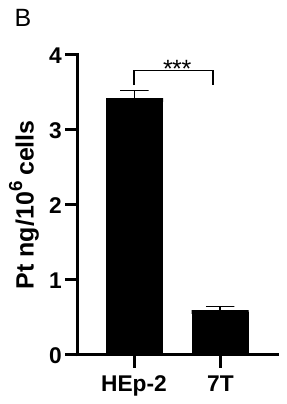

**Suppl. Figure S6.** Characterization of HEp-2/7T cells *in vitro*. A) Confirmation of carboplatin resistance before *in vivo* cell injection. HEp-2/7T cells and parental, sensitive HEp-2 cells were treated with carboplatin for 72 h. Then, cell viability was determined by MTT assay. Values given in the graph are the mean ± SD of triplicates. B) platinum levels after 5 h treatment with carboplatin were determined by ICP-MS. Values given are the mean ± SD of triplicates. Statistical significance was calculated by two-tailed paired t-test (*** p<0.001).

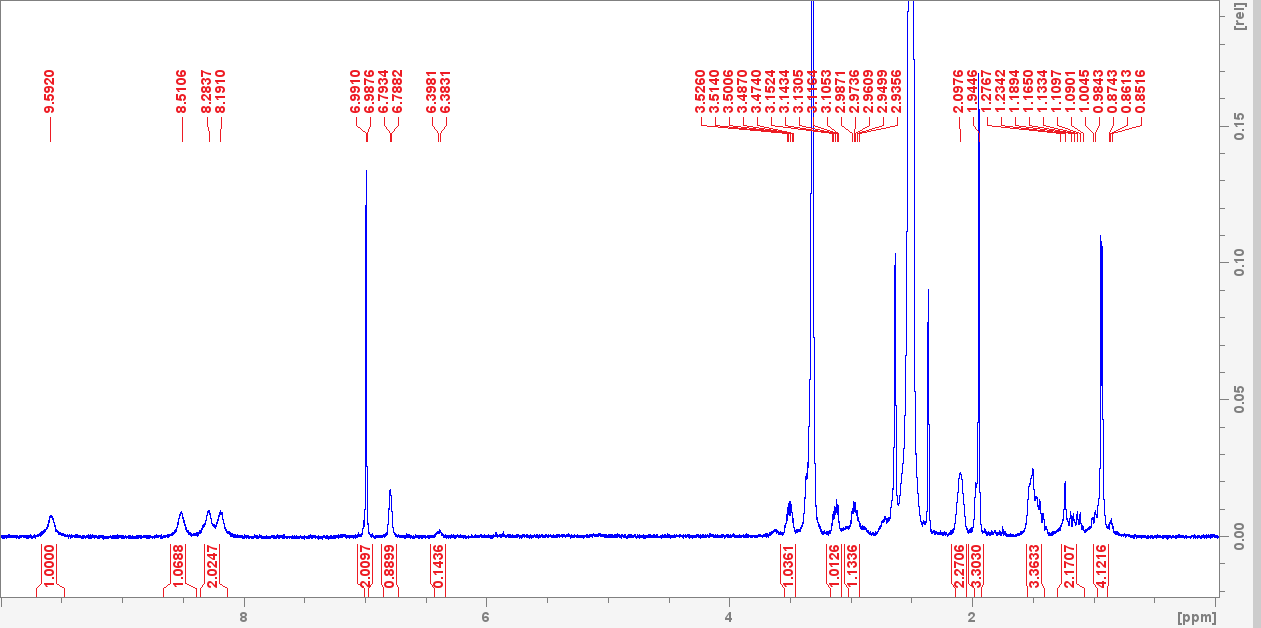

**Suppl. Figure S7.** ^1^H -NMR spectrum of **MeOx-OAc-C_2_-Mal** measured in DMSO-d6.

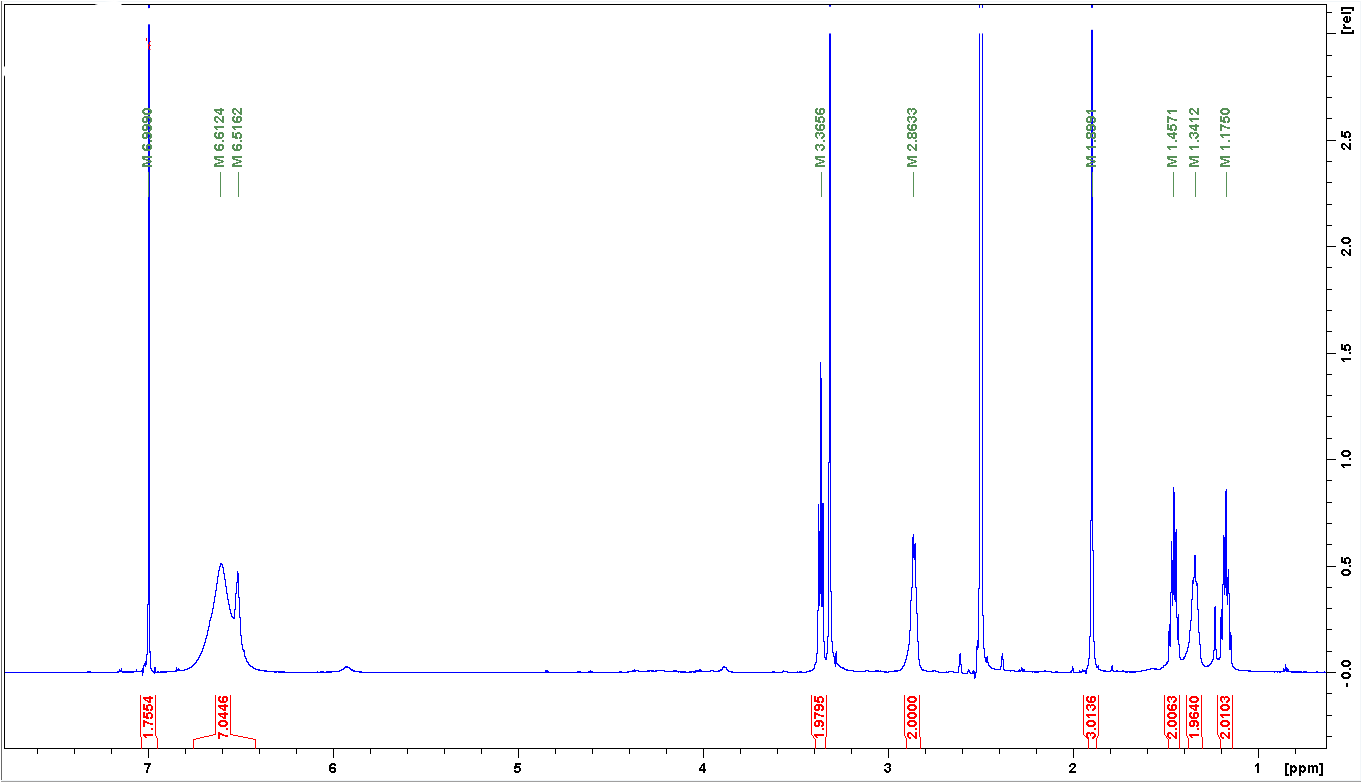

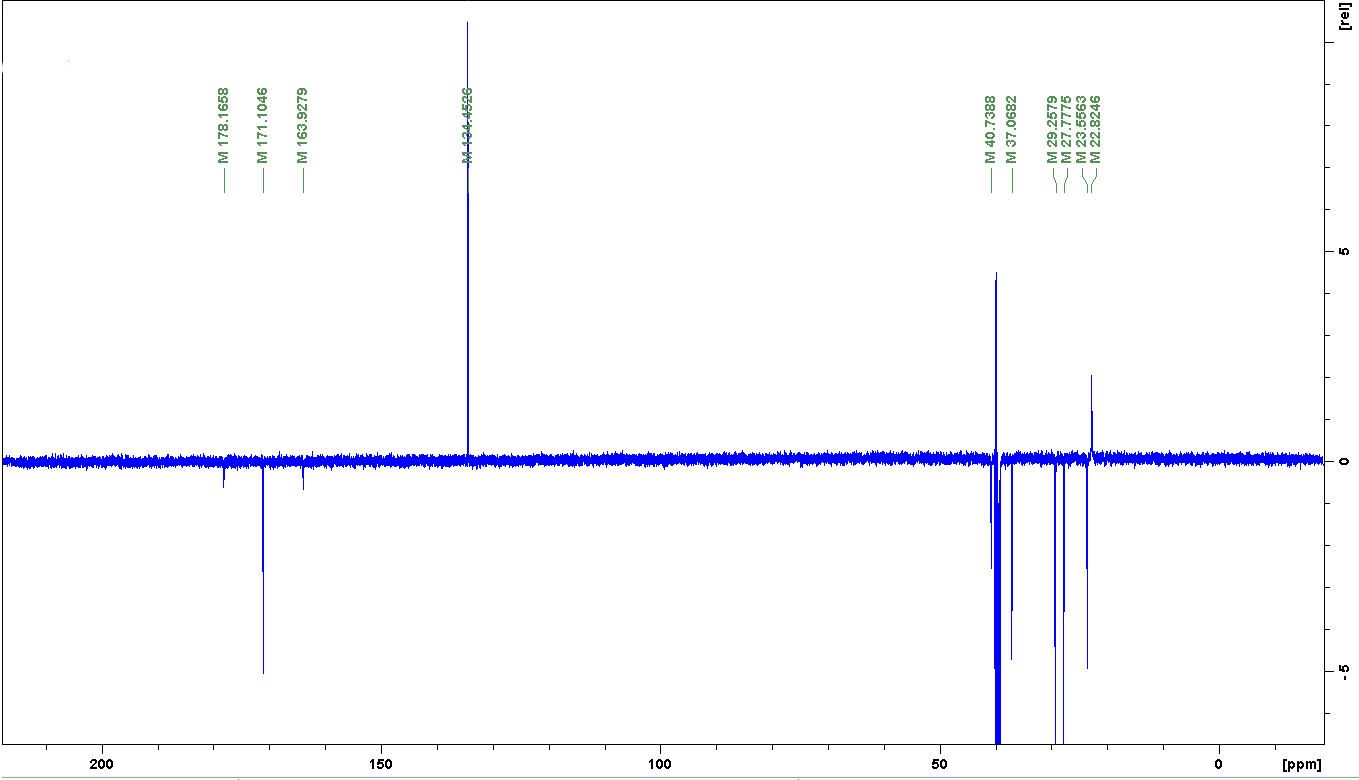

**Suppl. Figure S8.** ^1^H and ^13^C-NMR spectra of **Cis-OAc-C_5_-Mal** measured in DMSO-d6.

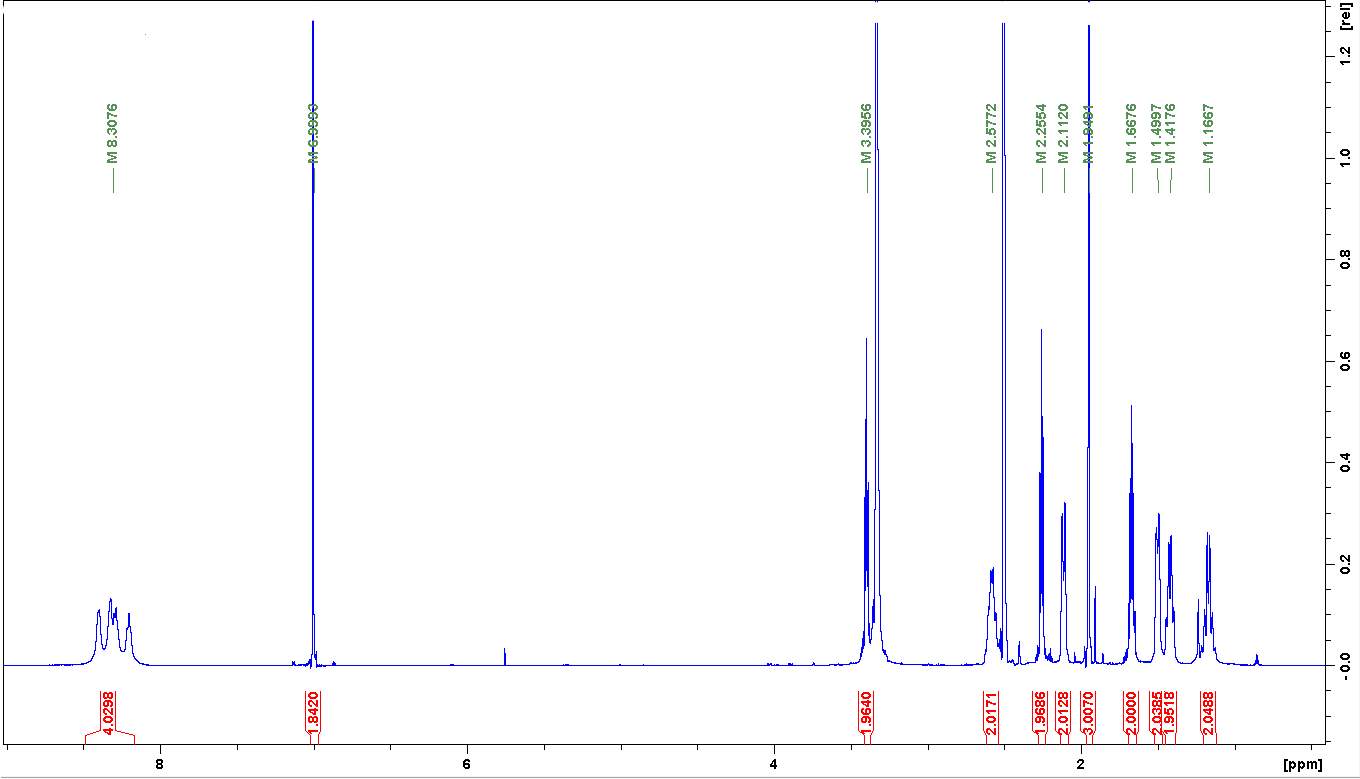

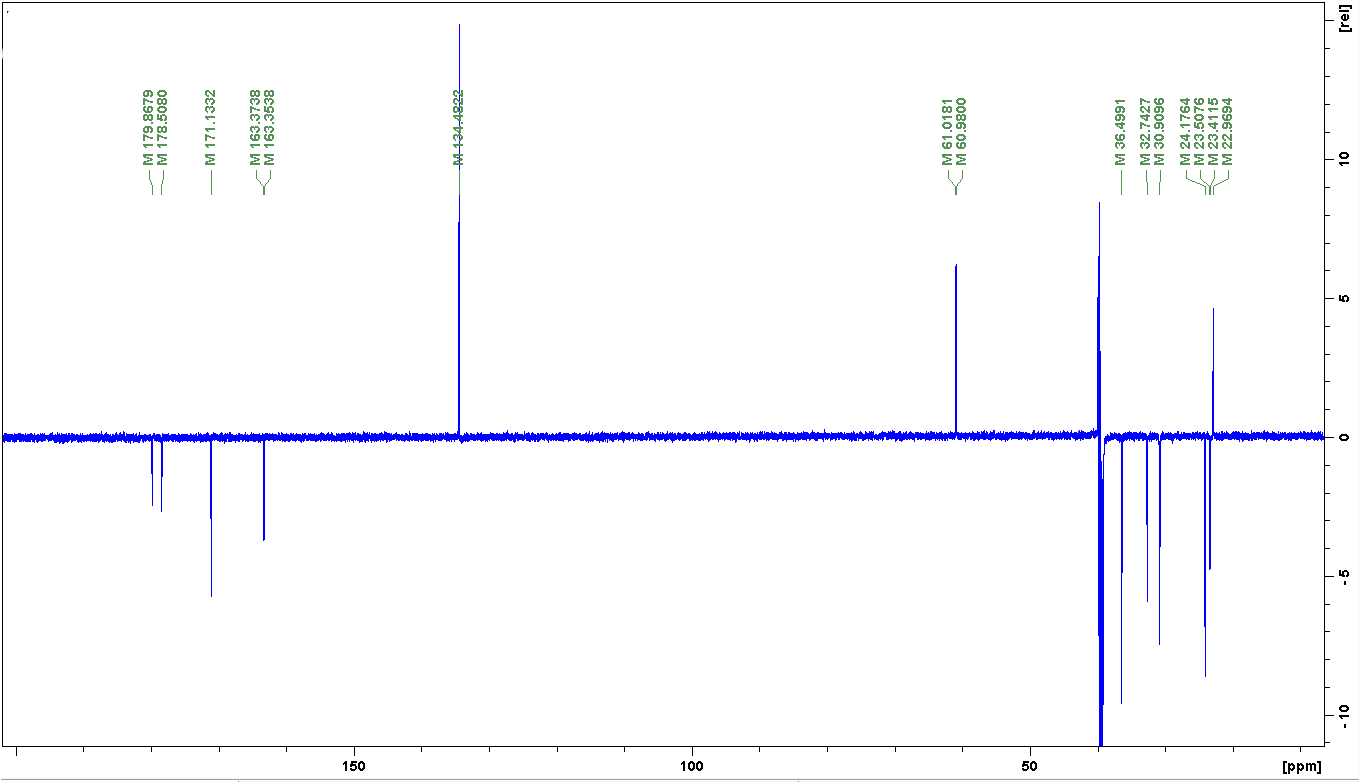

**Suppl. Figure S9.** ^1^H and ^13^C-NMR spectra of **Ox-OAc-C_3_-MalEs** measured in DMSO-d6.

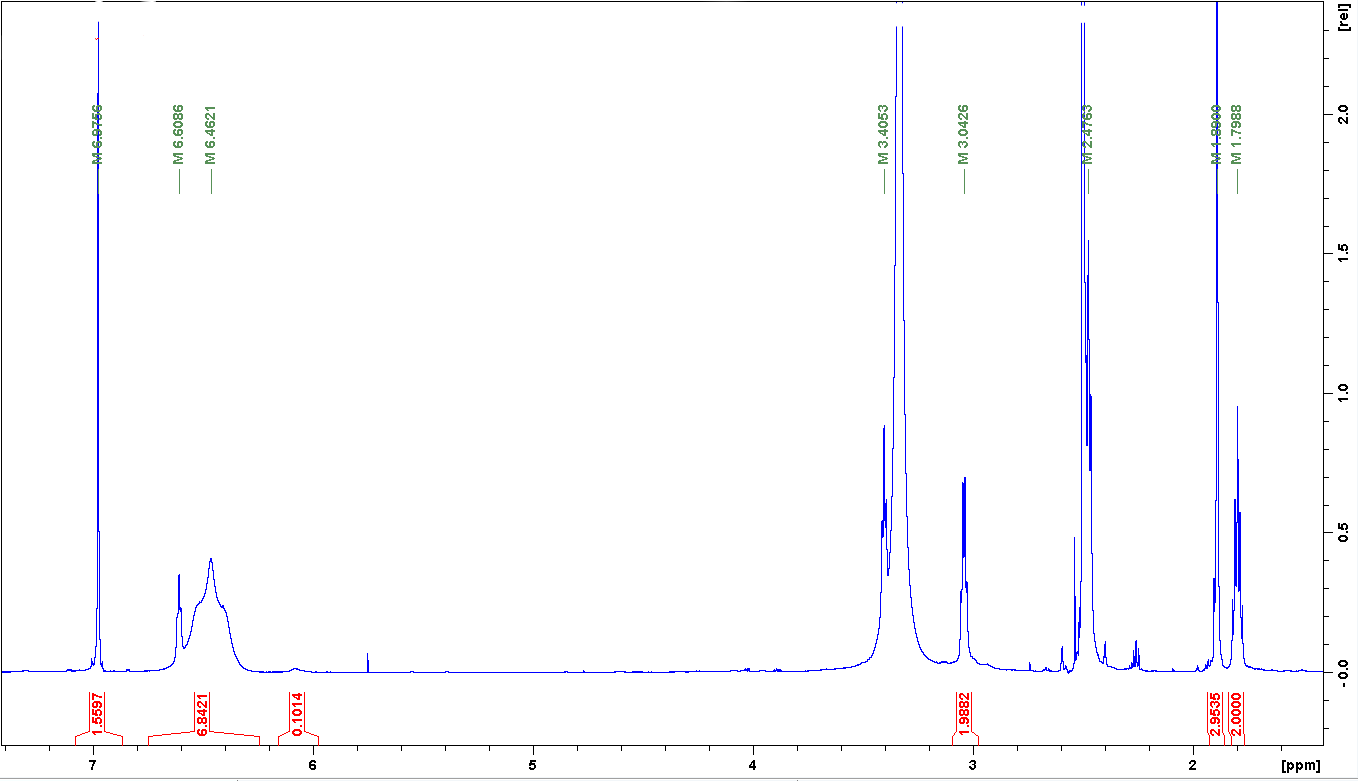

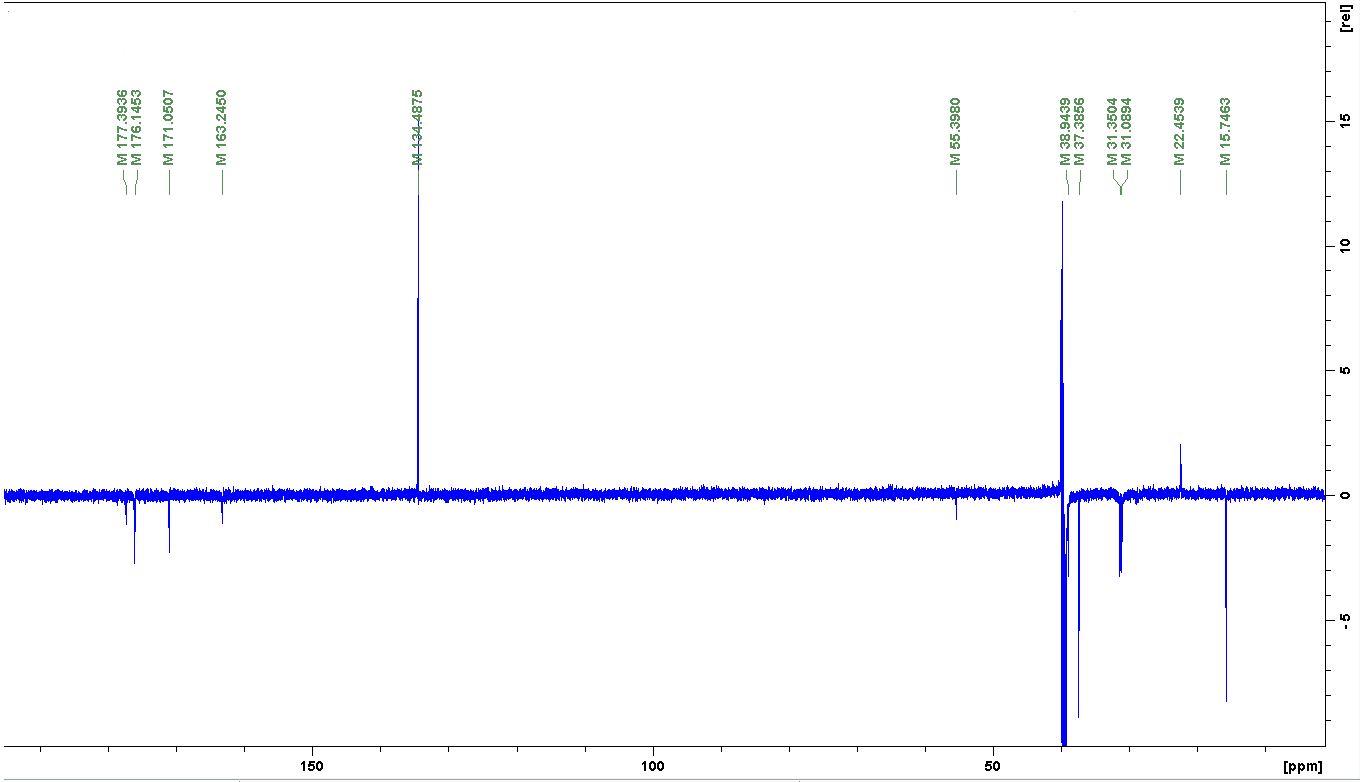

**Suppl. Figure S10.** ^1^H and ^13^C-NMR spectra of **Albuplatin** (**Carbo-OAc-C_2_-Mal**) measured in DMSO-d6.

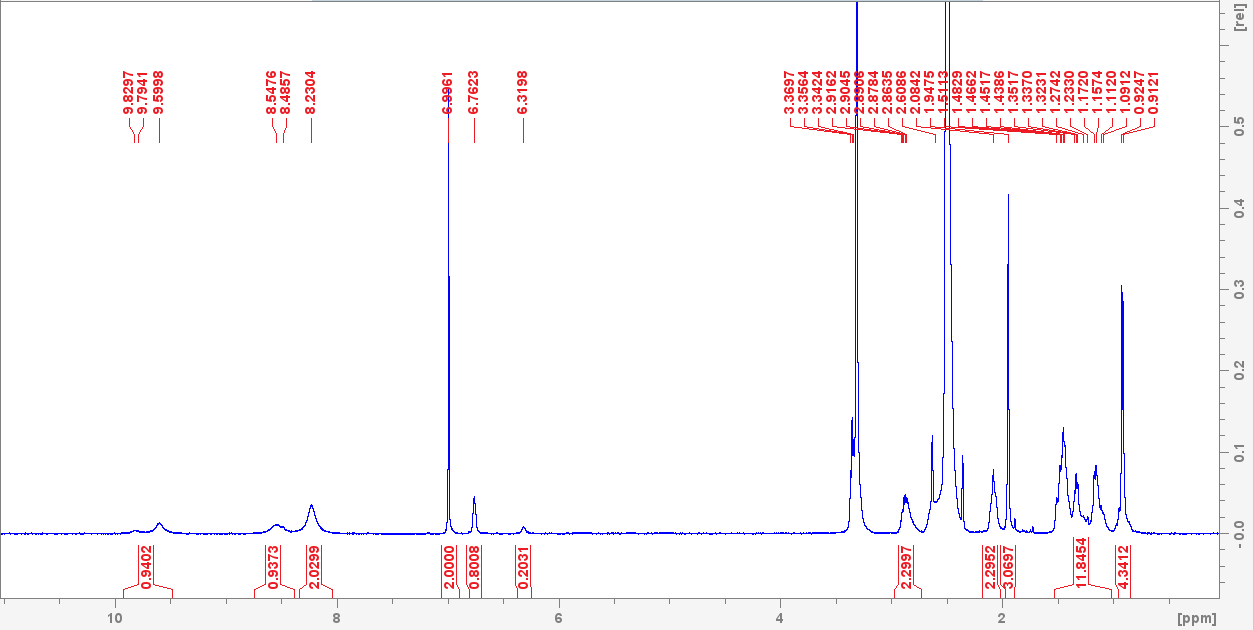

**Suppl. Figure S11.** ^1^H-NMR spectrum of **MeOx-OAc-C_5_-Mal** measured in DMSO-d6.

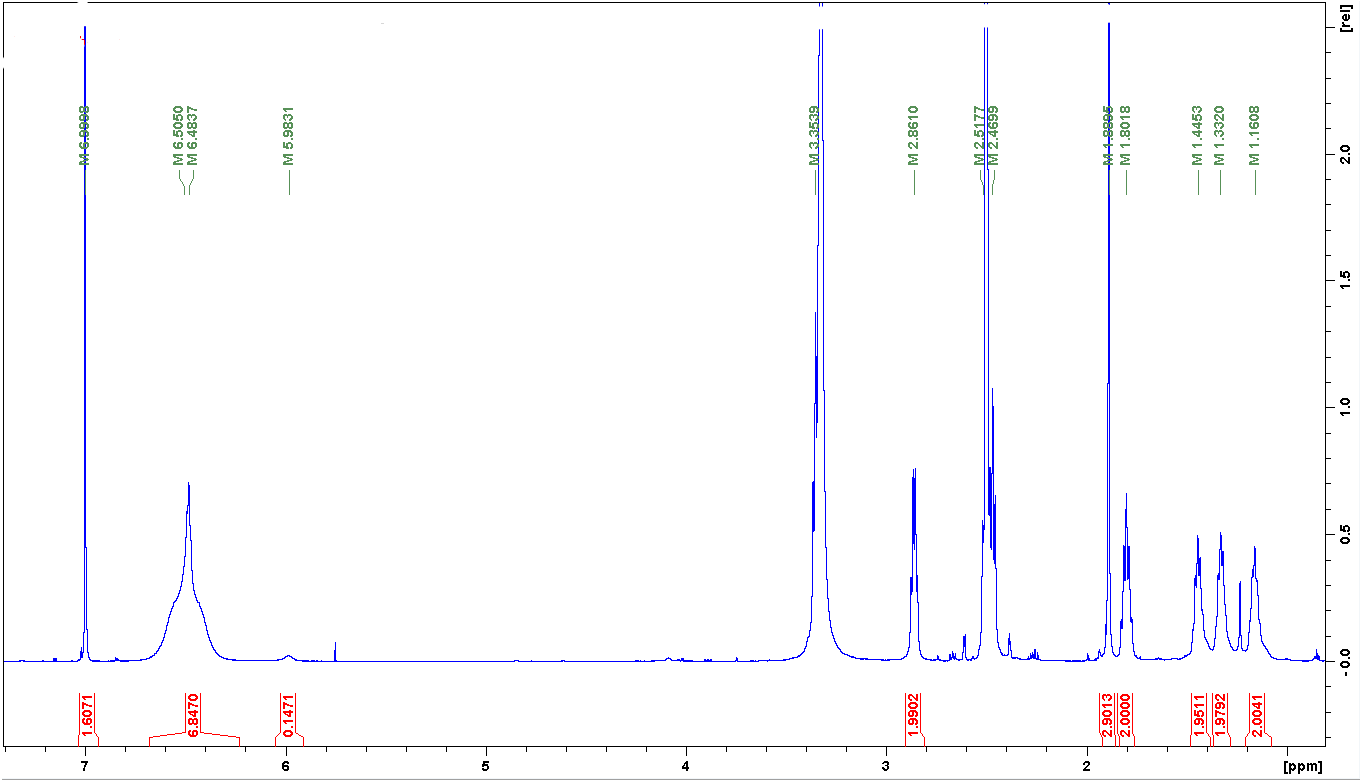

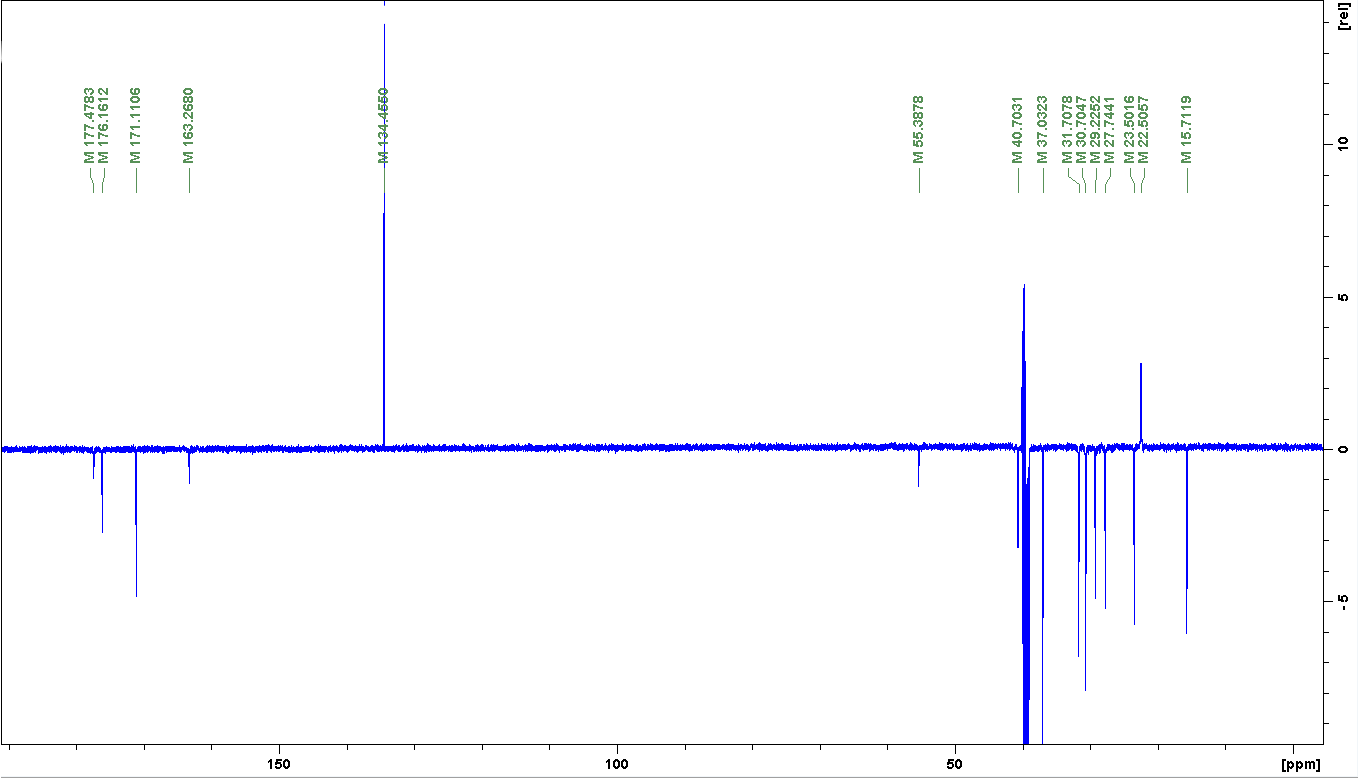

**Suppl. Figure S12.** ^1^H and ^13^C-NMR spectra of **Carbo-OAc-C_5_-Mal** measured in DMSO-d6.

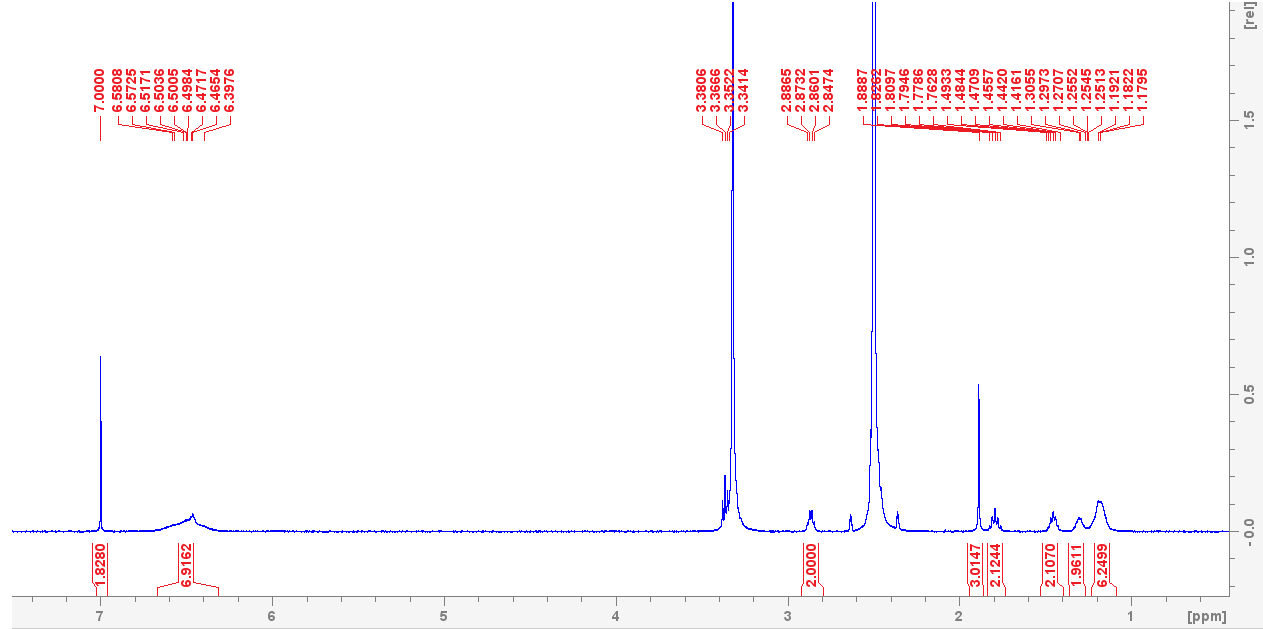

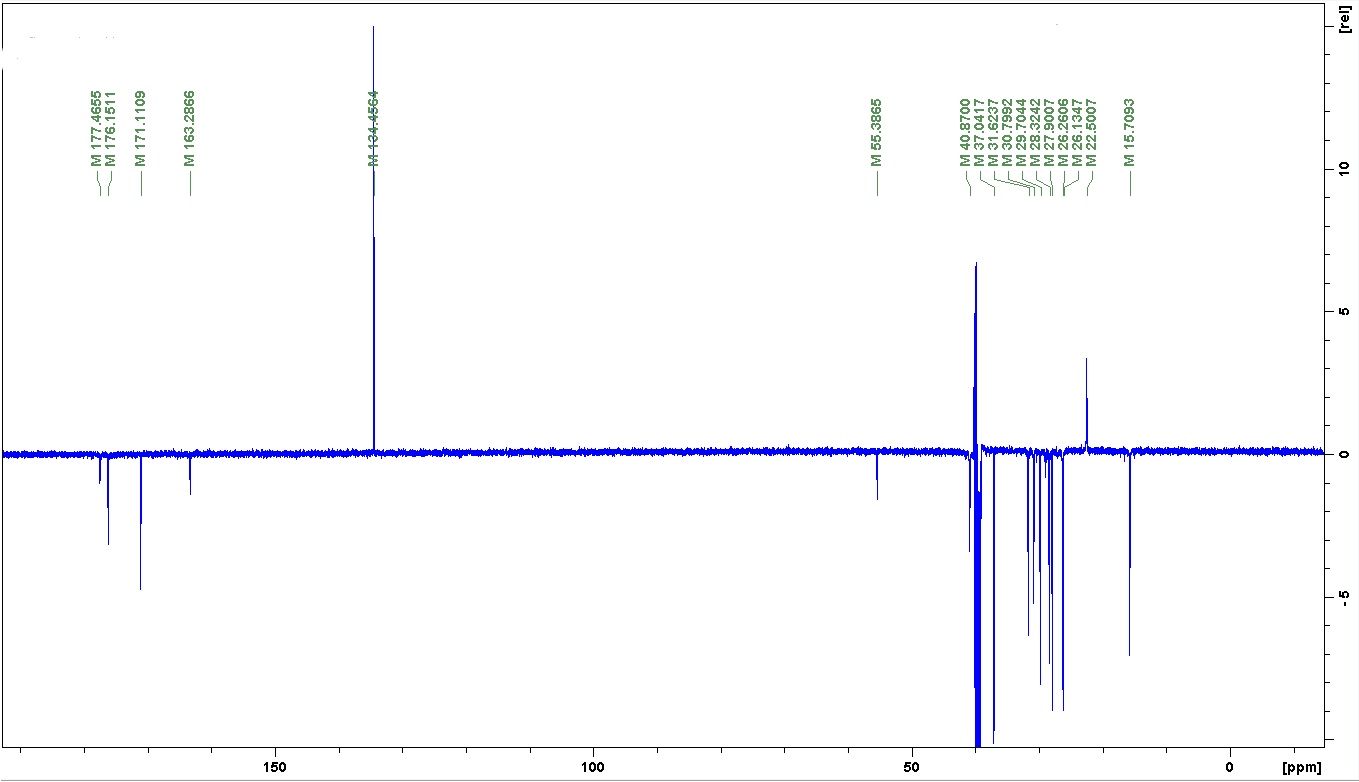

**Suppl. Figure S13.** ^1^H and ^13^C-NMR spectra of **Carbo-OAc-C_7_-Mal** measured in DMSO-d6.

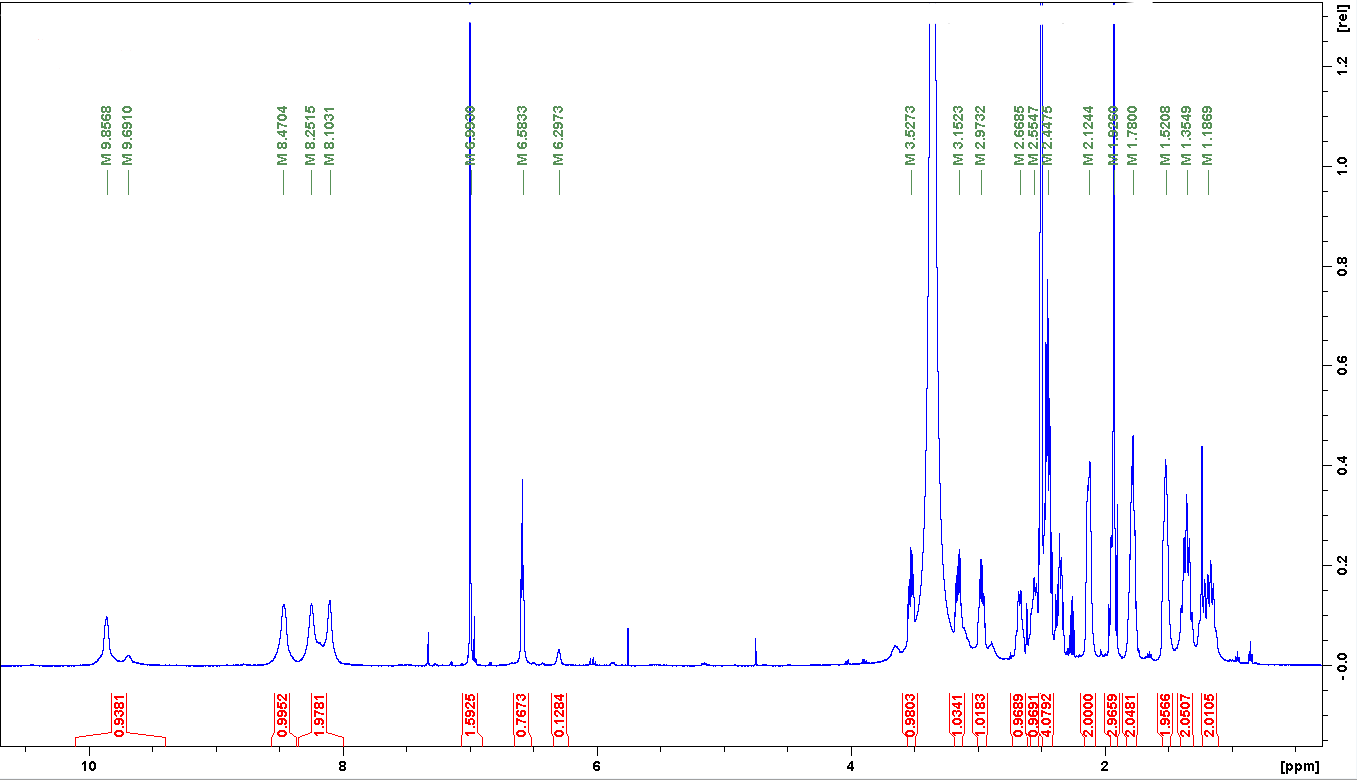

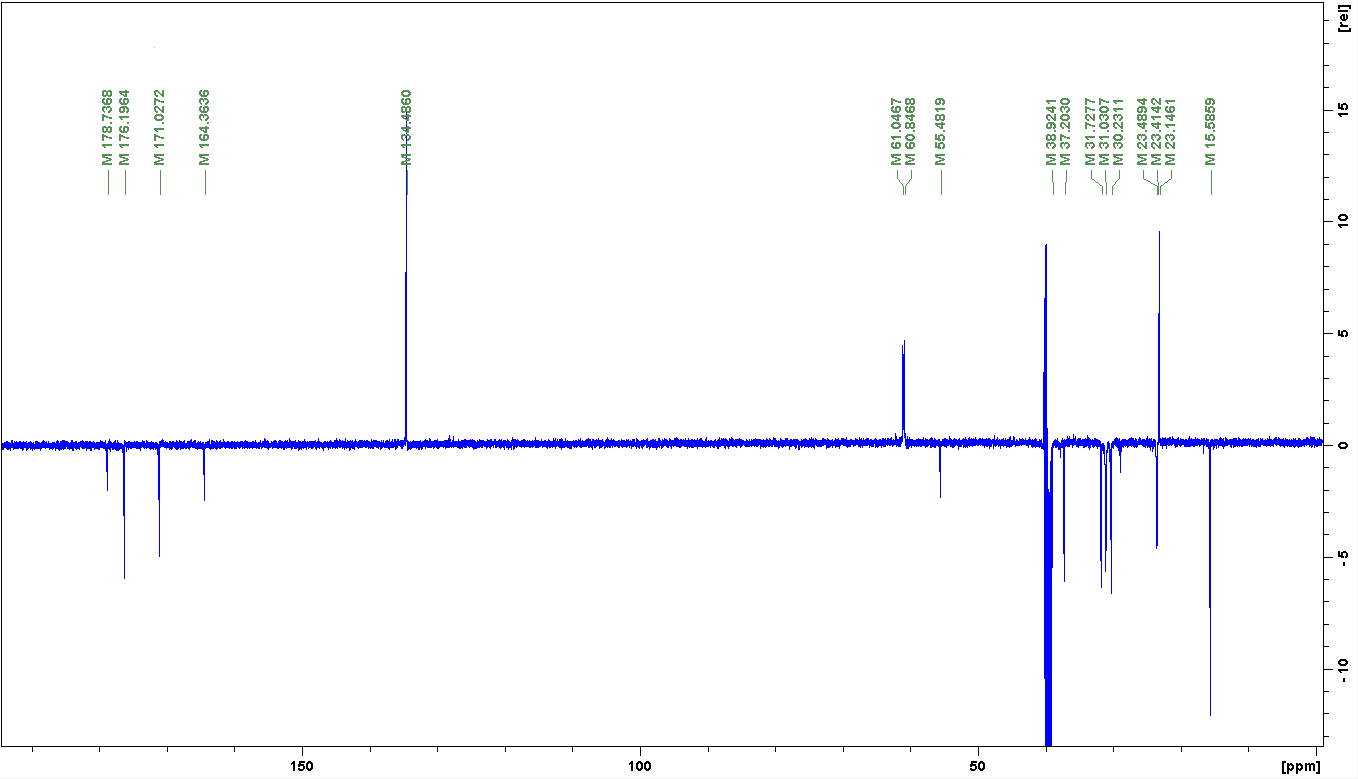

**Suppl. Figure S14.** ^1^H and ^13^C-NMR spectra of **COx-OAc-C_2_-Mal** measured in DMSO-d6.

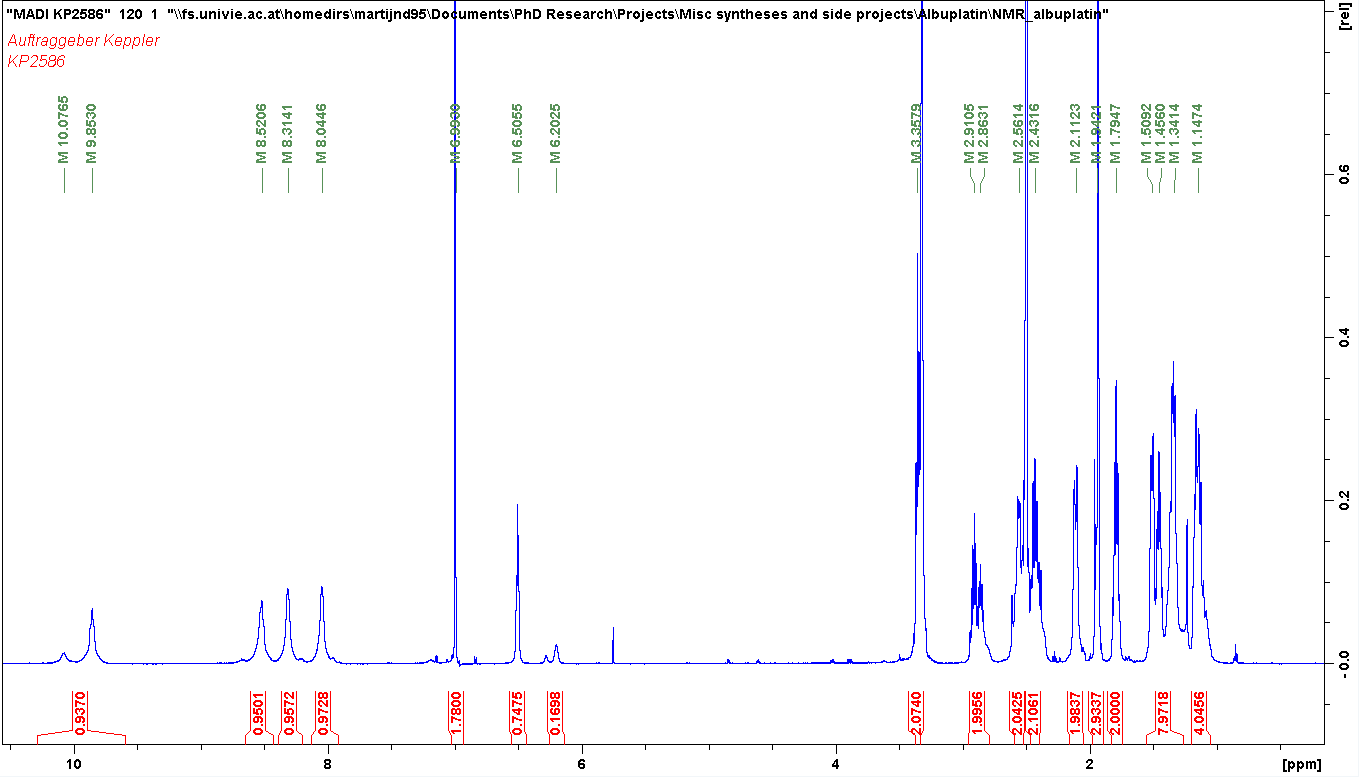

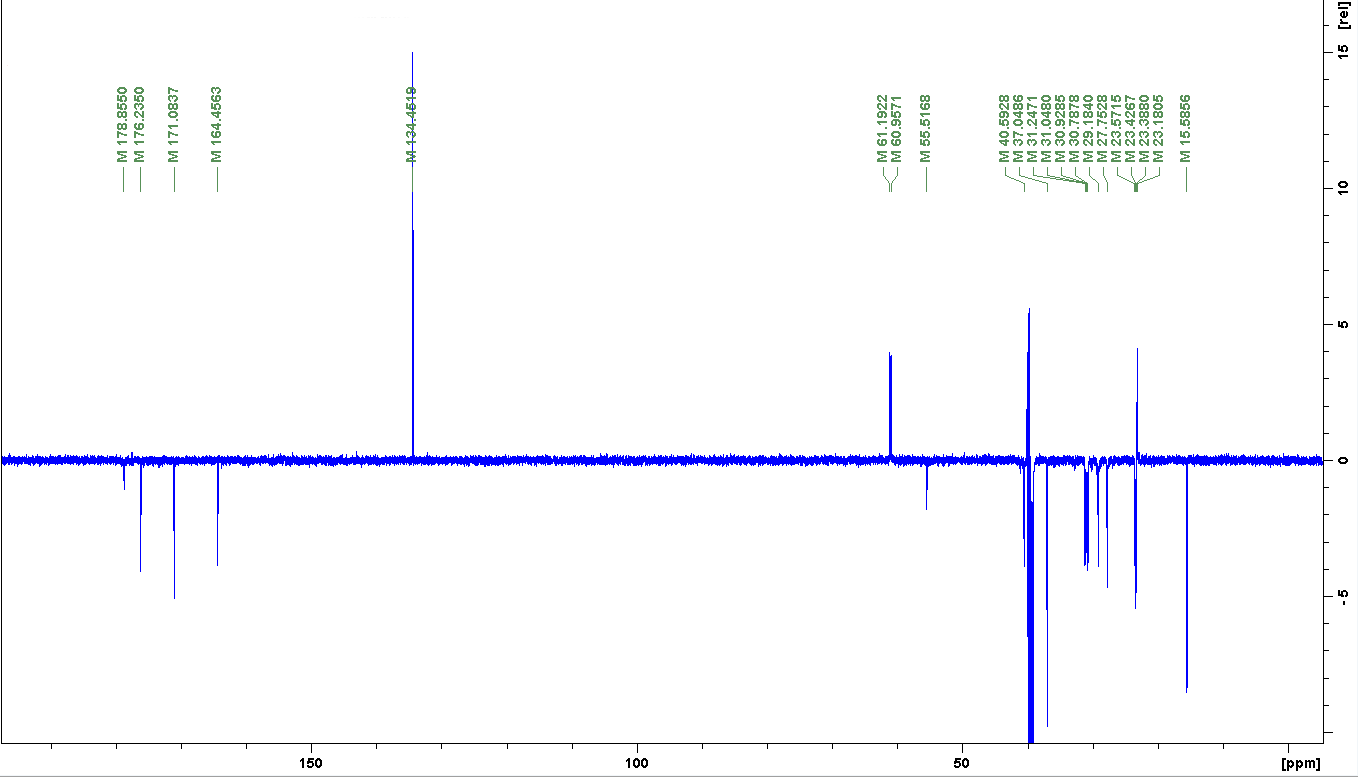

**Suppl. Figure S15.** ^1^H and ^13^C-NMR spectra of **COx-OAc-C_5_-Mal** measured in DMSO-d6.

**Suppl. Table S3.** Cell models and corresponding details of the cell panel used in this study.

| **Cell line** | **Tissue Type** | **Medium** | **Source** |
| --- | --- | --- | --- |
| CT26 | Murine colorectal carcinoma | DMEM:F12 (1:1) | CRL-2638, ATCC |
| HCT116 | Human colorectal carcinoma | McCoys | ATCC |
| A549 | Human NSCLC | RPMI | ATCC |
| H441 | Human NSCLC | DMEM:F12 (1:1) | ATCC |
| HEp-2/7T | Human cervix carcinoma (HeLa subclone), carboplatin-resistant | RPMI 1640 | Anamaria Brozovic, Ruđer Bošković Institute, Croatia |
| A2780/cis | Human ovarian carcinoma; cisplatin-resistant | RPMI 1640 | Sigma-Aldrich, MO, USA |

ATCC, American tissue culture collection;

**Suppl. Table S4.** ICP-MS operation parameters for the analysis of the platinum levels in plasma collected from nude mice

| ICP-MS operation parameters | | |
| --- | --- | --- |
| Nebulizer | | Quartz |
| Spray chamber | | Scott type |
| Nebulizer gas flow |  | 1.08 L/min |
| Aux. gas |  | 0.90 L/min |
| Plasma gas | | 15 L/min |
| Reaction gas | | No gas |
| RF power | | 1550 W |
| m/z measured | | 185, 195, 196 |
| Integration time | | 1 s |
| Number of sweeps | | 100 |
| Number of replicates | | 10 |
